# Lewontin’s Plateau

**DOI:** 10.64898/2026.12.16.774427

**Authors:** Erik Garrison, Shuo Cao, Farnaz Salehi

## Abstract

Neutral theory predicts that genetic diversity increases with effective population size. Yet species differ far more in abundance than in diversity. This is Lewontin’s paradox. In paired genome assemblies from 275 vertebrate taxa, most species with small census populations have low heterozygosity, but a few are as diverse as the most abundant species. High heterozygosity becomes more common as census size increases, while the highest values change little. We call the apparent upper limit on heterozygosity at large effective population sizes Lewontin’s Plateau. Its recurrence suggests a shared cause. We investigate GC-biased gene conversion, which can explain why diversity levels off where G or C competes with A or T. Yet the same flattening appears where neither allele changes GC content. Gene conversion copies tracts, so a bias favouring GC-rich sequence can also carry neighbouring alleles that contribute nothing to it. Genome-wide, such events could produce linked selection favouring GC-rich haplotypes. In simulations, this linkage reduces GC-conserving diversity without setting a low ceiling independent of population size. Direct bias and linkage can therefore reduce diversity at both GC-changing and GC-conserving sites. Whether they limit total heterozygosity, and whether the plateau is flat or has a shallow gradient, remain open.

## 1. Introduction

At any one position in the genome, the two copies an individual inherits trace back to a common ancestor. The longer the two lineages have been separate, the more time mutations have had to accumulate along each. At neutral sites in a diploid population at equilibrium, expected pairwise diversity *π*, the fraction of differences between two genome copies, is 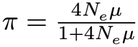 where *N*_*e*_ is the effective population size and *μ* is the mutation rate per site per generation. At the low diversity typical of most species, this is approximately *π* ≈ 4*N*_*e*_*μ*. Using census size *N*_*c*_ in place of *N*_*e*_ gives the neutral expectation *π* ≈ 4*N*_*c*_*μ*: at a fixed mutation rate, diversity would then rise in direct proportion to abundance.

Under this neutral expectation, species with very large populations should have proportionally higher genetic diversity. Our survey of 275 vertebrate taxa shows otherwise: heterozygosity tends to rise with census size, but varies far less than abundance does. That mismatch is Lewontin’s paradox (Lewontin 1974). For instance, an estimated 8 trillion Antarctic lanternfish (*Electrona antarctica*) outnumber roughly half a million plains spadefoot toads (*Spea bombifrons*) by a factor of sixteen million, yet both species have pairwise diversity around 1.5%. Most vertebrates with small census populations have low heterozygosity, though some are highly diverse. However, the five most abundant species in the survey, all fishes, fall within a narrow band of high heterozygosity—the same upper range reached across the census range (Figure 1).

**Figure 1:**
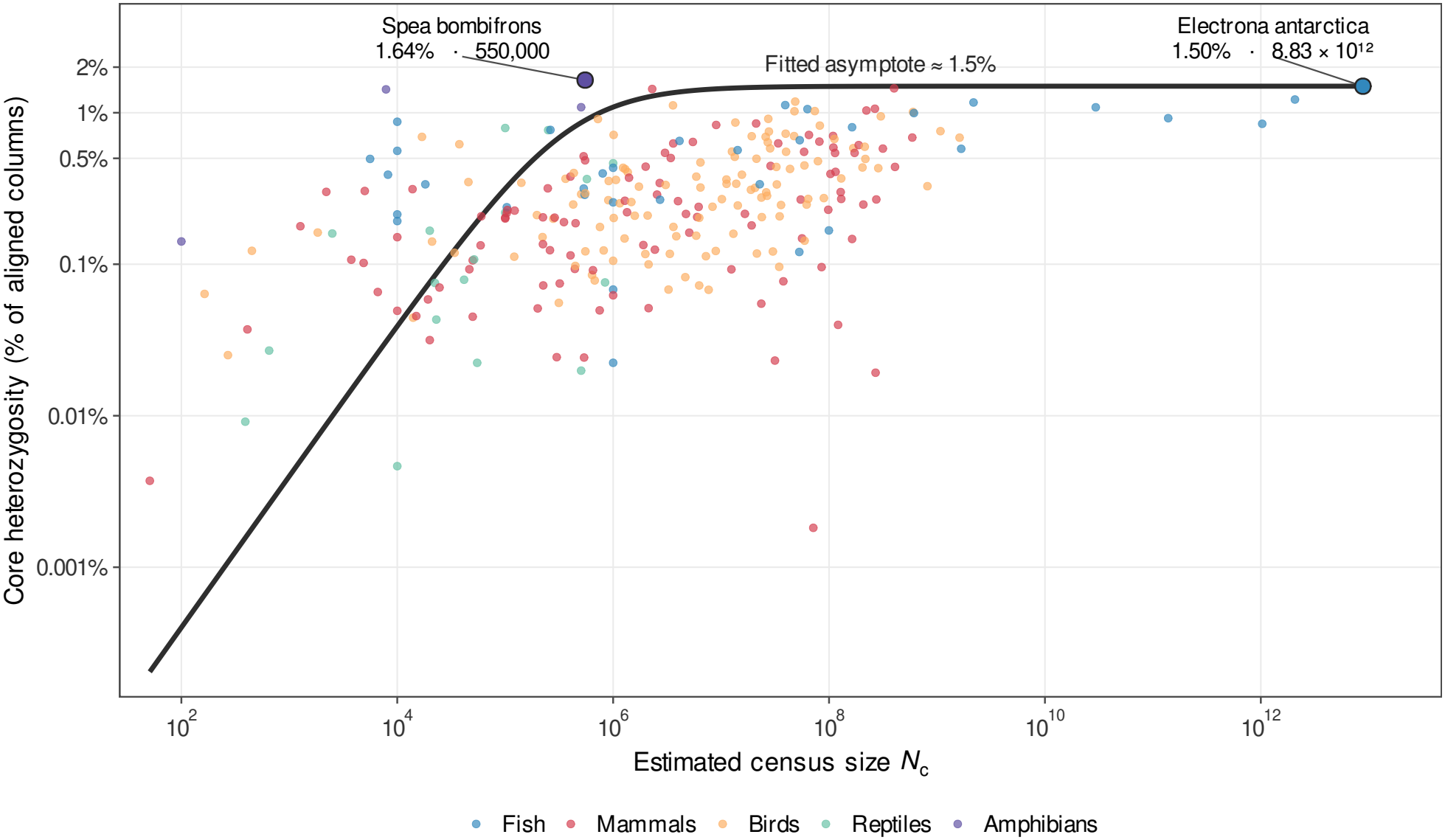
Heterozygosity and abundance in 275 vertebrate taxa. Each point represents a taxon. The toad and the lanternfish have similar heterozygosity despite a roughly sixteen-millionfold difference in estimated census size. The black curve levels off by construction. We fitted its asymptote (1.497%) using weighted 99th-percentile loss. The percentile slopes reported in the text come from separate fits that allow heterozygosity to keep rising.

How much diversity should a species of a given abundance have? Inferring long-term effective population size from heterozygosity would assume a mutation rate and the neutral relationship above, and would reuse the diversity we are trying to explain. We therefore compare heterozygosity with independently estimated census sizes, as Buffalo (2021) did across metazoans. Census size is a proxy for effective size, not a direct estimate: a census counts individuals alive today, whereas the time their genome copies have spent evolving apart depends on how many individuals reproduced and how population size changed over generations.

After a population expands, diversity can take a long time to reach the level expected for its new size (Charlesworth and Jensen 2022). Selection can also remove diversity: when an advantageous allele spreads, it can carry nearby variants with it. Corbett-Detig and colleagues estimated a larger reduction in diversity from linked selection in species thought to be more abundant (Corbett-Detig R et al. 2015). Buffalo (2021) found that standard models of selective sweeps and background selection fell short of explaining the size of the discrepancy.

Another possibility is GC-biased gene conversion. At a site where G or C competes with A or T, the balance between mutation and biased conversion can impose a ceiling on expected heterozygosity that does not depend on population size. We call differences that change GC content GC-changing. At A/T or C/G sites, a bias for G or C cannot distinguish either allele, because both contribute equally to GC content; we call these differences GC-conserving. Charlesworth and Jensen (2022) pointed out that even if A and T become rare, C and G can still vary.

Conversion copies stretches of DNA, however, so bias at one site can carry a GC-conserving neighbour with it. Paired genome assemblies from long reads let us see which neighbouring alleles occur together on each chromosome. We use them to ask how often a tract reaches a GC-conserving site, whether transmission then favours one allele, and whether such linkage can flatten diversity where direct bias cannot act. We also ask whether the observed plateau is truly flat, and whether variation in mutation supply could move the single-site ceiling itself.

## 2. How does heterozygosity vary with abundance?

For 275 vertebrate taxa with census estimates, we compared the two genome assemblies of one individual per taxon, measuring heterozygosity as single-base differences per aligned core site in that individual. Heterozygosity generally rises with census size (Figure 1). Among the 192 screened taxa, a phylogenetically adjusted log–log fit gives a slope of +0.130 (*p* = 2.5 × 10^−5^, Table S20).

Two taxa illustrate the upper edge. *Spea* and *Electrona* have high heterozygosity (1.643% and 1.497%) despite estimated census sizes that differ roughly sixteen-millionfold. They serve as case studies in the component and tract analyses below. Their census estimates come from different sources. For *Spea* we use 550,000 individuals, the midpoint of NatureServe’s 100,000–1,000,000 category, although the population may exceed one million. For *Electrona*, a Southern Ocean model estimates 8.83 × 10^12^ lanternfish (95% CI 6.46–12.32 trillion) (Yang ZJ et al. 2026).

The pattern is not confined to the typical value: high heterozygosity becomes more common as census size increases (Figure 1). A ceiling would constrain this upper edge first. To compare a typical species with an unusually diverse one at the same census size, we fitted separate log–log regressions for the median, 90th and 99th percentiles of heterozygosity across the 256 taxa with at least 10,000 individuals. For each tenfold increase in census size, fitted median heterozygosity rises by 31% and the fitted 99th percentile by less than 1%; the log–log slope falls from 0.117 at the median to 0.054 at the 90th percentile and 0.003 at the 99th.

### 2.1. A proposed upper limit on within-species heterozygosity

Similar heterozygosity at very different census sizes could mean that effective population sizes are also similar, or that heterozygosity initially rises with *N*_*e*_ as neutral theory predicts and then levels off even as *N*_*e*_ continues to grow. We call this proposed upper limit on within-species heterozygosity **Lewontin’s Plateau**. The black curve in Figure 1 illustrates this second possibility.

To describe that possibility, we use

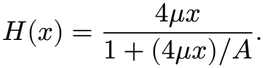

Here *x* is population size, *μ* is the mutation rate per site per generation and *A* is the upper asymptote. When 4*μx* is small compared with *A*, the denominator is close to one and *H*(*x*) ≈ 4*μx*; at large *x* the numerator and denominator grow in proportion, so *H*(*x*) approaches *A*. Because census sizes can be estimated across species, we use *N*_*c*_ for *x*. The position of the bend therefore depends on how *N*_*c*_ relates to *N*_*e*_.

With *μ* = 10^−8^ fixed, a weighted 99th-percentile fit to all 275 taxa gives *A* = 1.497%. The curve reaches half this value at *N*_*c*_ ≈ 374, 000. For example, at the toad’s census size, the curve predicts 0.89% heterozygosity, well below the observed 1.64%.

In all, 39 taxa lie above the curve, including all 19 below *N*_*c*_ = 10^4^ and none at *N*_*c*_ ≥ 10^7^. Two species without census estimates, and therefore outside the fit, also exceed the asymptote: *Coilia mystus* (1.954%) and *Nannobrachium achirus* (1.757%). We imposed the flattening and estimated its height, so the resulting curve gives neither a strict bound nor a calibrated prediction interval.

### 2.2. Is the plateau truly flat?

The curve imposes a horizontal asymptote, so it cannot test whether the upper edge is itself flat. The separate percentile fits, by contrast, have free intercepts and slopes. The 99th-percentile slope is sensitive to single taxa: omitting either *Spea bombifrons* or *Tachyglossus aculeatus* raises that slope from 0.003 to 0.043. Among the 109 taxa with at least ten million individuals, however, the median and 99th-percentile slopes are similar (0.104 and 0.095). With only 109 taxa, about one observation falls in the top 1%.

We had predicted that heterozygosity would level off among the most abundant species, but these checks leave that prediction unresolved. In a separate analysis across the whole survey, the binned 90th percentile increases with abundance (slope +0.0655 per decade, *p* = 0.006). These percentile fits are exploratory, as is the analysis of maximum core diversity. The data therefore cannot distinguish a flat plateau from one with a shallow gradient over the sampled census range.

## 3. What can a single-site bias explain?

During recombination, GC-biased gene conversion (gBGC) can favour G or C over A or T. Write W for A or T and S for G or C; W/S differences are GC-changing and A/T or C/G differences are GC-conserving. Suppose conversion covers a W/S heterozygote with probability *u* per generation and transmits S with probability 1/2 + *δ* when it does. As conversion removes W, mutation restores it at rate *μ*_*S*→*W*_ . At equilibrium the loss cannot exceed the supply. With fixed rates and *uδ* > 0 this gives an upper bound on expected heterozygosity at a W/S site.

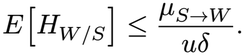

Both the supply of W by mutation and its loss through conversion are rates per generation. Balancing them bounds the expected heterozygosity at equilibrium without specifying *N*_*e*_. The time to reach equilibrium can still depend on *N*_*e*_.

That bound concerns W/S differences. As Charlesworth and Jensen (2022) point out, even if A and T become rare, C and G can still vary. A bias for G or C cannot distinguish C from G, or A from T, because both alleles in each pair contribute equally to GC content. The single-site bound therefore places no limit on GC-conserving differences.

To ask whether the survey pattern extends to variation that this bias cannot affect, we measure **GC-conserving diversity** as A/T and C/G differences divided by all aligned core sites, including matches. The same two case-study taxa also have the highest GC-conserving diversity among the 275 taxa (0.377% and 0.379%, respectively).

Across the 256 taxa, fitted median GC-conserving diversity rises by 41% per tenfold increase in census size and the fitted 99th percentile by 4% (slopes 0.150 and 0.018, Table S21). The corresponding slopes for GC-changing (W/S) diversity are 0.114 and 0.003. Both components come from the same genomes and together make up total heterozygosity. Thus the contrast between a rising median and a nearly flat 99th percentile is not confined to differences that change GC content.

### 3.1. Could mutation supply shift the ceiling?

The single-site bound assumes a fixed mutation supply. If mutation spectra vary with abundance, life history or sequence context, the ceiling itself can move. Genome-wide GC content offers one check: across 89 species spanning eleven orders of magnitude in census size, it ranges from 0.386 to 0.457, with a weak pooled phylogenetic slope (+0.0008, *p* = 0.075), a slight rise in mammals (+0.0009, *p* = 0.033) and no association in birds. These estimates offer little evidence that shifts in overall GC content account for the differences among groups.

The ratio of GC-changing to GC-conserving differences gives a more direct comparison. It rises with census size in mammals (+0.014 per decade, *p* = 0.035), falls in fishes (−0.007, *p* = 0.039) and shows no clear trend in birds (*p* = 0.31), whereas a direct GC preference predicts a decrease. Changes in the spectrum of new mutations as repair evolves could contribute to the mammalian pattern. These exploratory patterns do not establish such a change.

## 4. How can a preference for G or C affect the transmission of A or T?

The single-site bound leaves open whether a conversion tract can carry a GC-conserving allele along with a favoured GC-changing neighbour. Gene conversion copies stretches of DNA, called tracts. In the first example in Figure 2, panel C, one chromosome carries ATT and the other GAC. If repair favours G at the first site and copies the middle site with it, A gains an advantage. In the second example, AAT and GTC, the same preference for G carries T instead. The genotypes and spacing are identical. Only the arrangement of alleles on the chromosomes, or **phase**, has changed.

**Figure 2:**
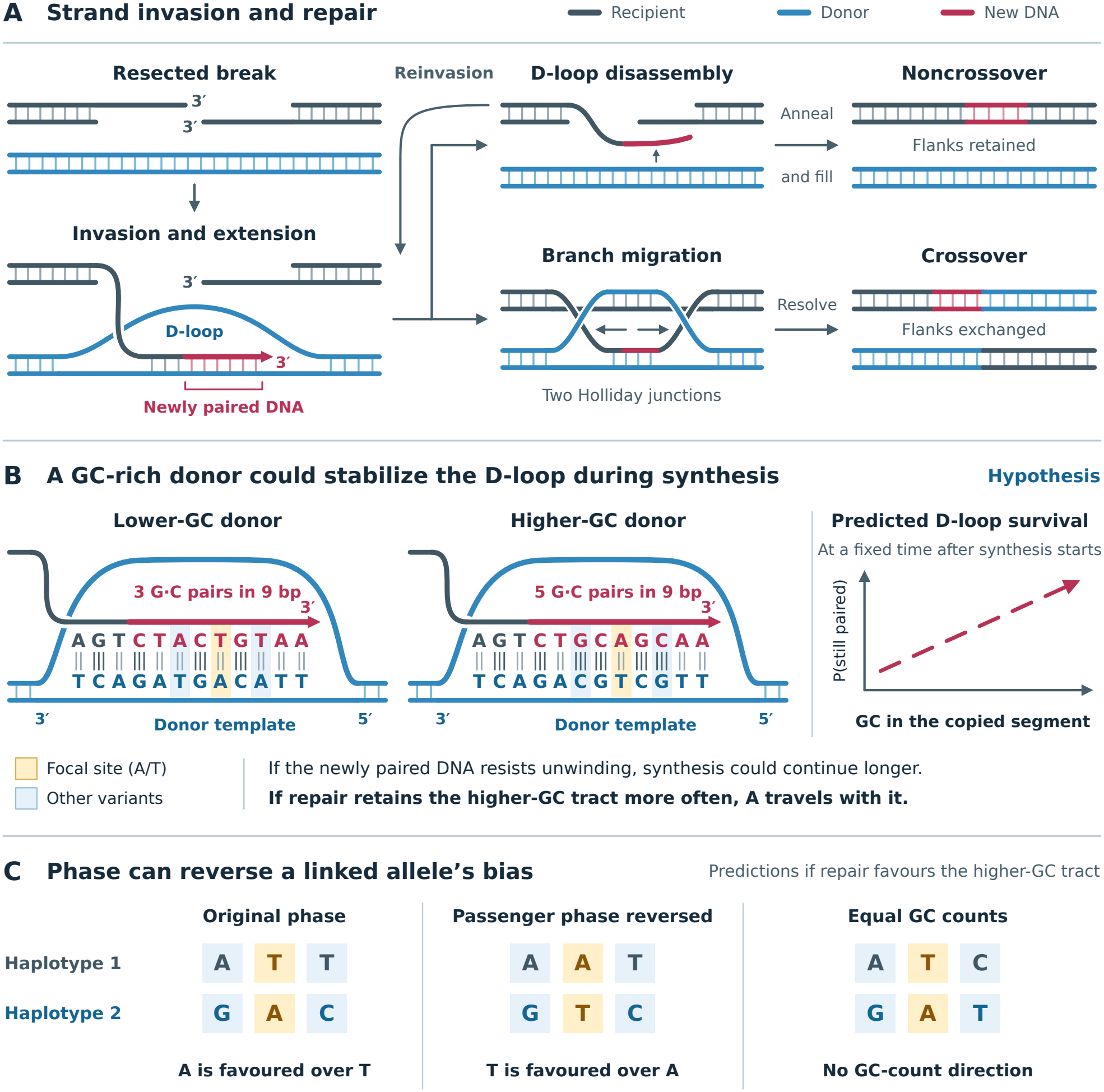
How could tract composition influence transmission? *A:* The invading strand can extend, disengage and invade again. The upper route ends in a noncrossover. The lower route shows branch migration and resolution in a crossover. Pathways after Ahuja JS et al. (2021). *B:* The two nine-base segments contain three and five G·C pairs. Gold marks the A/T difference. The dashed line depicts the hypothesis that, at a fixed time after synthesis begins, more of the GC-richer intermediates remain paired, other conditions being equal. *C:* Under preferential copying of the GC-richer tract, the middle A is favoured in ATT/GAC and the middle T in AAT/GTC. In ATC/GAT the two sequences have equal GC counts. The rule then gives no preference, although the sequences differ in base order, mismatch structure and stacking.

In both cases, a bias at one site suffices. Could the composition of the whole stretch also influence which sequence is transmitted?

During meiosis, resection of a broken chromosome exposes a single-stranded tail. It invades a homologous duplex, forming a displacement loop (D-loop), and primes DNA synthesis. The extended strand can disengage and invade again, even on a different template. Noncrossovers retain the original flanks. In crossovers, branch migration and junction resolution can lead to exchange of the flanks. Yeast tetrads support repeated invasion in both outcomes (Ahuja JS et al. 2021). A single inherited tract can therefore reflect several rounds of invasion and synthesis.

### 4.1. The persistence hypothesis

A GC-rich duplex may resist opening during invasion. Once synthesis begins, however, the newly synthesised strand may stay paired longer with a GC-richer template. Longer pairing could allow the copying of more neighbouring bases. For this to favour transmission, the extra sequence must survive the remaining steps of repair. We call an allele carried along with the copied sequence a passenger.

In Figure 2, ATC and GAT each contain one G or C base, so a rule based only on the GC count of the tract cannot distinguish them. A bias confined to the first site could carry the middle A with G, whereas a bias confined to the last site could carry T with C. The same rule could favour T over G at the last site of GCT versus ATG. With a fixed resolution probability at each mismatch, reversing orientation leaves that probability unchanged (`PhaseReversal.lean`).

Several biochemical observations suggest that sequence composition could affect pairing and strand exchange. Short Rad51 recognition intermediates last longer as the melting temperature of the paired microhomology rises (Qi Z et al. 2015). Homology recognition and strand exchange stabilise successive base triplets (Lee JY et al. 2015; Lee JY et al. 2017). Bacterial RecQ unwinds less stable DNA more readily and pauses at stable regions. Its HRDC domain prolongs these pauses (Seol et al. 2019). GC pairs can also prolong Holliday junction residence during migration (Karymov et al. 2008). RAD51 and DMC1 differ in their tolerance of mismatches according to mismatch identity, position and distribution (Borgogno MV et al. 2016; Luo S-C et al. 2021; Xu J et al. 2021).

Longer pairing after synthesis could have little effect on transmission if the GC-richer duplex is invaded less often. In human DMC1 and RAD51 studies, substrate GC affects pairing and productive strand exchange differently (Gupta RC et al. 1998; Gupta et al. 1999; Gupta et al. 2001). Equal-length, gap-free sequences differing only at A/T or C/G sites necessarily have equal GC counts. Any bias between them would require some other asymmetry, such as a difference in base order.

A comparison of persistence must start at the onset of synthesis. Let *T*_*D*_ be the time from that point until D-loop disruption. For given parental sequences, phase and event conditions *C* (including focal-site coverage), the probability of remaining paired at time *t* is

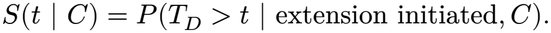

The comparison requires matched initial extension lengths and donor intervals specified in advance. Otherwise, longer pairing might itself determine how much sequence enters the GC count.

### 4.2. How does the model reduce to one mismatch?

Different sequences of invasion, extension and repair can yield the same inherited DNA. A longer-lived D-loop could change the relative frequencies of these histories. We leave that dependence unspecified. If *w*(*H* | *C*) is the sum of the weights of all histories that yield sequence *H* under conditions *C*, then

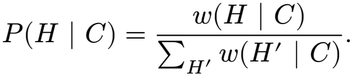

To find the transmission probability of S at a covered W/S heterozygote *i*, sum over all inherited sequences with G or C at that position.

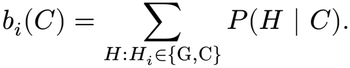

Averaging over the sampled contexts gives *b* and the conditional excess *δ* = *b* − 1/2. If the tract contains just one informative difference, every outcome at that site is either W or S. We can then describe transmission with one probability, whatever the underlying repair pathway. Unbiased conversion can change associations among sites while leaving expected allele frequencies unchanged (Appendix B, Theory).

If noncrossover conversion covers a W/S heterozygote with probability *u* per generation, the excess transmission per generation is *d* = *uδ* and the genic coefficient is *s* = 2*d*. Coverage and conditional bias must refer to the same events. A meiosis can yield several converted markers (Methods).

At fixed rates the mean change in W frequency *f* is

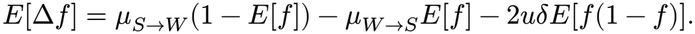

At stationarity of the mean, with *uδ* > 0 and zero-mean sampling noise conditional on *f*,

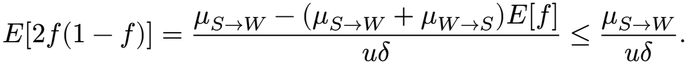

Lean verifies this implication on a finite state space. The bound applies to the expected W/S heterozygosity at these rates. It leaves the contribution of A/T and C/G differences undetermined. At the other extreme, with symmetric mutation, weak bias and low diversity, heterozygosity approaches 4*N*_*e*_*μ*. The effect of bias relative to drift grows with *N*_*e*_, and the neutral expectation reaches the bound near 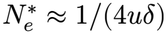. With weak drift and W rare, *f*^∗^ ≈ *μ* _*S*→*W*_ /(2*uδ*) and *E*[2*f*(1 − *f*)] ≈ *μ*_*S*→*W*_ /(*uδ*). To join these regimes smoothly we use *H*(*N*_*e*_) = 4*μN*_*e*_/(1 + 4*μN*_*e*_/*B*), with *B* = *μ*/(*uδ*). The bound alone does not specify the curve between these limits. In Figure 1 we use the same shape for total heterozygosity and estimate its asymptote separately.

### 4.3. What do human conversion rates predict for a GC-changing site?

At the midpoints of the human estimates of conversion coverage and bias, *u* = 7.875 × 10^−6^ and *δ* = 0.178. Taking *μ*_*S*→*W*_ = 10^−8^ gives a bound of 0.71% for expected W/S heterozygosity and places the crossover between these regimes near *N*_*e*_ = 178, 000 (Figure 3).

**Figure 3:**
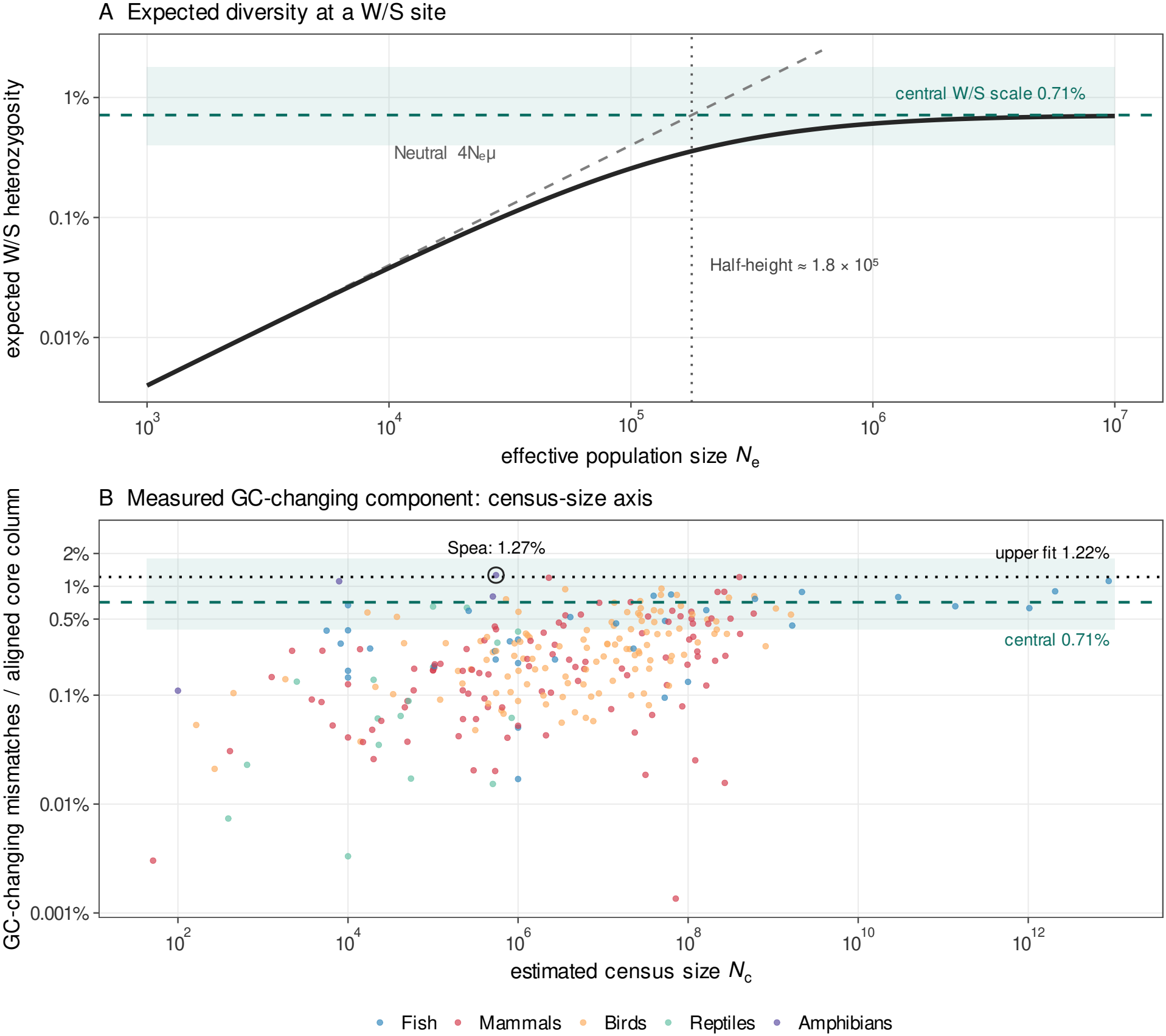
How much GC-changing variation do human rates predict? *A:* The grey dashed line shows the neutral approximation as effective population size increases. The black curve approaches the W/S bound calculated from central human estimates. Teal shading shows the wider sensitivity range. *B:* Each point shows GC-changing differences per aligned core site against estimated census size. The dashed line marks the human calculation (0.71%) and the dotted line the fitted asymptote (1.22%). *Spea* has the largest value. With rates per aligned base, averaging 2*f*(1 − *f*) across columns gives the expected density of differences. The share of differences that change GC content uses all differences as its denominator.

In 23 of 275 taxa, GC-changing differences alone exceed 0.71% of aligned core sites. The largest value is 1.27% in *Spea*. Fitting the curve to GC-changing diversity gives an asymptote of 1.22%, about 1.7 times the central human estimate. That fitted asymptote lies above the range from the individual point estimates (0.635–0.812%) but within the wider range that allows for uncertainty in transmission bias (0.4–1.8%).

## 5. Can biased transmission affect neighbouring variants?

### 5.1. The two components of diversity rise together

Among the 192 taxa that pass the alignment screen, the phylogenetically adjusted log–log slopes of both components against census size are similar: +0.131 for GC-changing and +0.125 for GC-conserving diversity. Biased transmission, shared demography and background selection could each shorten genealogies for both components.

Do these species span the predicted transition near 178,000? In fishes, mammals and birds, GC-changing diversity rises almost in proportion to the effective size inferred from GC-conserving diversity, *N*_*e,co*_ = *π*_*co*_/(4*μ*_*co*_). With *μ*_*co*_ = 10^−8^ the largest estimate is 94,692. Lowering the assumed rate to 2 × 10^−9^ puts 30 estimates above 178,000 and nine above the transition inferred from the fitted W/S curve.

### 5.2. How often do neighbouring variants share a tract?

If a tract covers an A/T or C/G difference, how often would it also reach a GC-changing neighbour? This question depends on distances along the chromosome, so we can include assemblies from species without census estimates.

We located the nearest GC-changing difference on each side. Applying a human tract-length distribution to the binned distances gives a median probability of reaching at least one neighbour of 49.0% across 514 entries (Figure 4). Random spacing at the same W/S density gives 24.0%. In 191 screened entries with census data, the corresponding medians are 47.1% and 24.2%.

**Figure 4:**
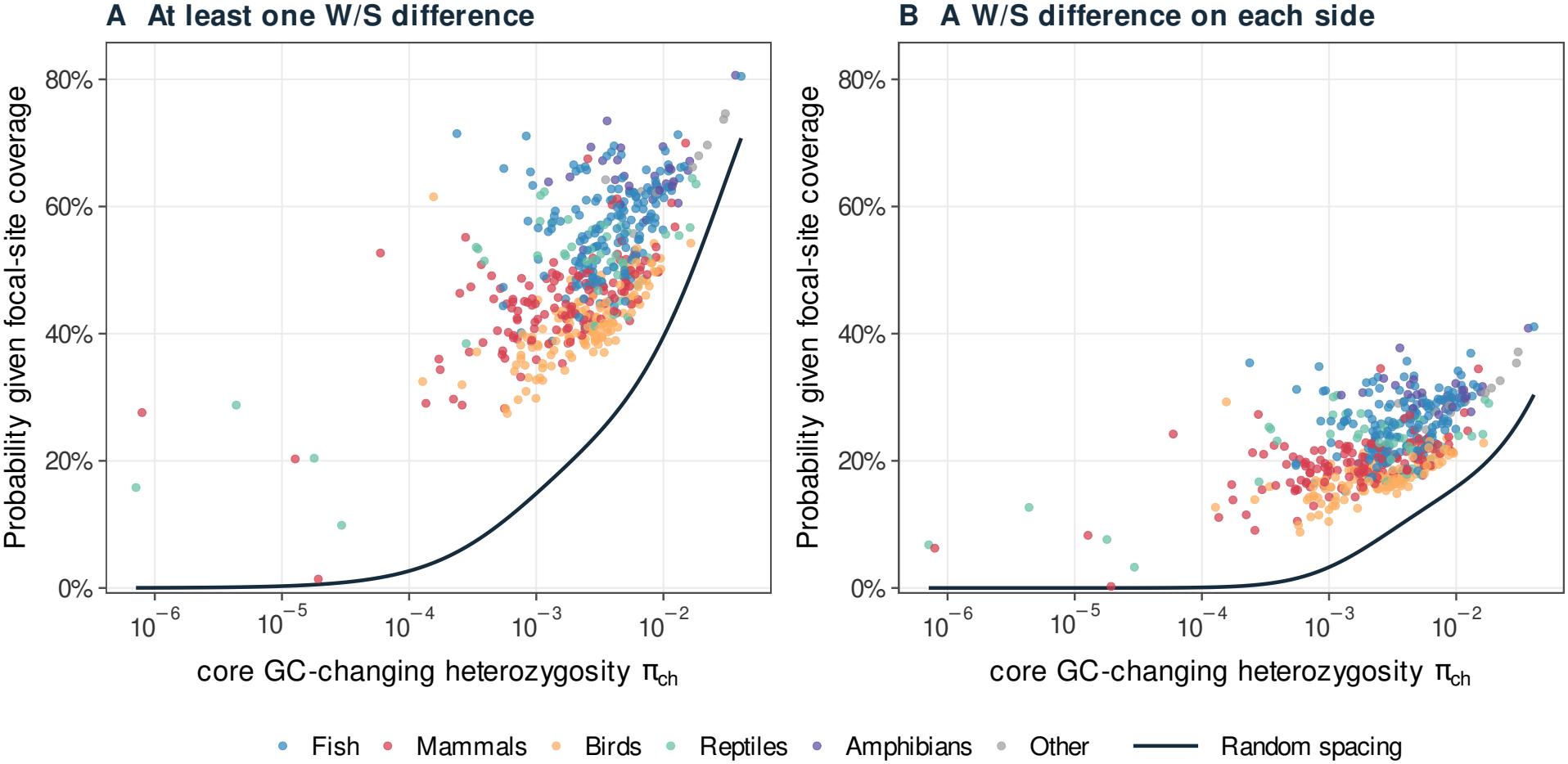
Which variants can one tract cover? Given a tract covering an A/T or C/G difference, we estimate the probability of reaching a W/S difference on at least one side (*A*) or on both sides (*B*). Points use observed distances for 514 survey entries. “Other” includes 11 non-vertebrate entries. The dark curves use random spacing at the same W/S density. Both use the same human tract lengths. Median probabilities for observed and random spacing are 0.490 and 0.240 in A, and 0.213 and 0.088 in B. These probabilities describe which sites a tract spans. They leave open which alleles are transmitted.

Long tracts are more likely to cover a given site. For tract length *L*, the probability of also reaching a site at distance *d* is *K*(*d*) = *E*[(*L* − *d*)_+_]/*E*[*L*]. With neighbours at distances *a* and *b* on opposite sides, adding *K*(*a*) and *K*(*b*) counts tracts reaching both neighbours twice. Subtracting *q*_both_ = *K*(*a* + *b*) gives *q*_any_ = *K*(*a*) + *K*(*b*) − *K*(*a* + *b*).

Two S alleles on the same chromosome each add to its GC count; on opposite chromosomes their contributions cancel. Because a tract can also reach multiple W/S sites on one side, *q*_both_ gives a lower bound on the probability of reaching multiple W/S sites.

All 514 entries have a higher probability of reaching both neighbours than random spacing predicts. The median is 0.213 (quartiles 0.179 and 0.262), compared with 0.088 under random spacing. The median within-entry ratio *q*_both_/*q*_any_ is 0.434. In the screened subset the medians for *q*_both_ are 0.202 and 0.089. For *Spea* the estimate is 0.277 against 0.176 under random spacing, and for *Electrona* it is 0.335 against 0.164.

With short tracts alone, the median probability of reaching both neighbours is 0.110. Allowing just 2% of events to have long tracts raises it to 0.375. Under the primary tract model, using the upper integer ends of the distance bins gives a lower bound of 0.190, and using the lower ends gives an upper bound of 0.241 (Appendix C, Additional results).

### 5.3. Which allele shares the GC-richer tract?

Spacing tells us which sites could be copied together. Phase tells us which alleles would travel together.

We compared 125 pairs with haplotype labels (15 maternal/paternal and 110 haplotype 1/2) with phase-shuffled copies. Local shuffling preserves the positions of variants, regional GC counts and the genotype at the focal site (Figure 5).

**Figure 5:**
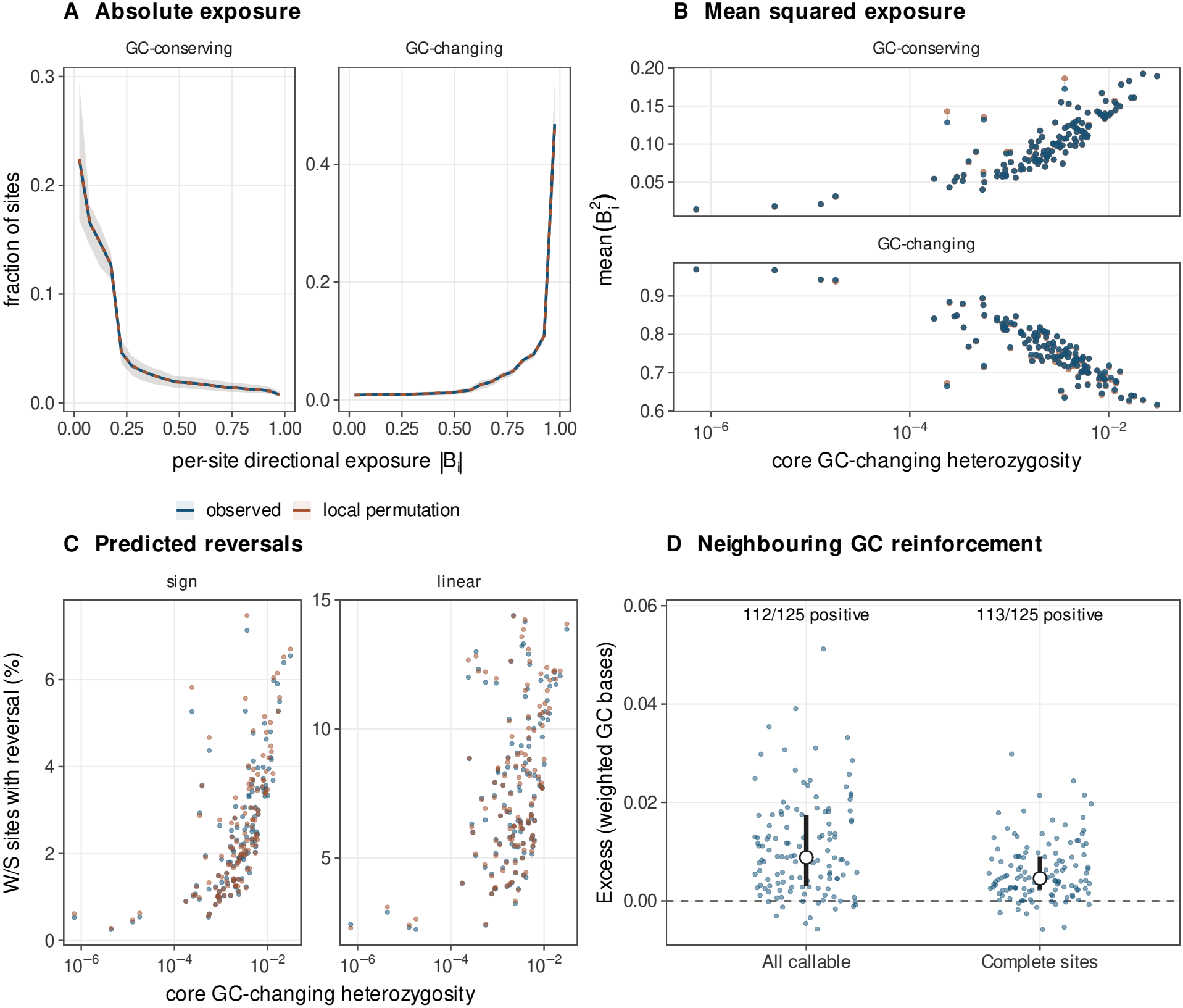
What changes when we shuffle phase? We compare 125 haplotype-labelled pairs using human tract lengths. Blue marks observed phase and rust the local permutation in A–C. *A:* median fraction of eligible sites per |*B*_*i*_| bin and interquartile range. *B:* mean squared sign response by entry. *C:* fraction predicted to favour W. Vertical scales differ. *D:* points above zero indicate excess GC around S compared with shuffled phase. Open circles and bars give medians and interquartile ranges of entry means. We use the linear measure for all callable sites (left) and for sites eligible for the sign calculation (right).

For tract *T* covering site *i*, let *D*_*i*_ be the GC count on the chromosome carrying the focal allele minus that on the other chromosome. Positive values favour the focal chromosome under the tract rule. The sign response *B*_*i*_ = *P* (*D*_*i*_ > 0 | *i* ∈ *T* ) − *P* (*D*_*i*_ < 0 | *i* ∈ *T* ) measures the balance of the two directions. The linear response 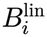 retains the magnitude of the GC-count difference rather than only its sign.

At A/T and C/G sites, both alleles contribute the same number of G or C bases, so either focal allele gives the same |*B*_*i*_|. Within entries we averaged |*B*_*i*_| over sites; the median across entries is 0.222. We also calculated the mean of 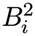 in each entry. Its median is 0.1004 under observed phase and 0.0999 after shuffling, and its correlation with local W/S density barely changes (Spearman ρ = 0.870 versus 0.859).

**Can W lie on the GC-richer stretch?** When W is the focal allele, a positive *B*_*i*_ predicts a reversal of the single-site preference. We estimated *B*_*i*_ at sites with enough complete tracts (median 53% of W/S sites retained). Predicted reversals occur at a median 2.30% of W/S sites versus 2.27% after shuffling.

For the sign response, 51 of 125 entries exceed their shuffled values. For 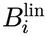 across all callable W/S sites, the fraction with a positive W-oriented response has observed and shuffled medians of 7.41% and 7.34%, respectively; 44 entries exceed their shuffled values.

**Does S tend to lie beside other G or C alleles?** Removing the focal W contribution (−1) and reversing the sign to view the neighbours from S gives 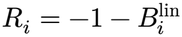. We averaged observed minus shuffled *R*_*i*_ over W/S sites within entries. The S-bearing chromosome has an excess of neighbouring G or C alleles in 112 of 125 entries (median 0.00884 weighted GC bases per site, interquartile range 0.00305–0.01739). The excess is positive in 107 entries under all four tract models. For 101 pairs the 95% genomic block bootstrap intervals lie above zero in every available alignment direction. Five lie below zero and 19 are unresolved.

The excess is greater where fewer sites have enough complete tracts (ρ = −0.560). Restricting the observed and shuffled estimates to those sites nearly halves the median to 0.00459, with 113 of 125 entries still positive. Shared ancestry, clustered mutation, regional GC structure or assembly error could also produce this pattern.

The excess is positive in 279 of 301 pseudohaplotype entries and 82 of 91 other entries. Both the toad and the lanternfish are represented by pseudohaplotype assemblies. Predicted reversals are slightly less frequent than after shuffling in *Spea* (4.05% versus 4.23%, 19.8% of sites retained) and *Electrona* (3.17% versus 3.27%, 11.9% retained).

### 5.4. What human pedigrees show

In Icelandic pedigrees (Pálsson G et al. 2025) we identified 459 noncrossovers in which a W/S marker and a GC-conserving marker were copied together. Because joint copying was required, the 286 offspring inheriting the GC-conserving allele linked to S are simply the events that transmitted S.

We then used a different selection rule. In 33 events with three informative markers, both outer W/S markers were copied together. Both S alleles lay on one chromosome. The middle marker could come from either chromosome. Offspring inherited the middle allele on the GC-richer background in 20 events. Randomly pairing the observed sources of the outer markers with copying outcomes at the centre gives an expectation of 21.3 (Appendix B, Conditional co-transmission in human noncrossovers).

### 5.5. Can linked transmission limit diversity?

In a three-site simulation with observed spacings and synthetic rates, we kept bias at both outer markers fixed. Heterozygosity at the GC-conserving centre is 1.10% lower under joint copying than under equal transmission of either allele. With markers 20 bases apart and rates scaled to *N*_*e*_ = 10^6^, we cannot resolve the effect.

In a two-locus model with strong bias, mean time to common ancestry is 0.798 of the neutral expectation at 256 gene copies and 0.794 at 512. The reduction stays near 20% even as the time available for mutation nearly doubles (Appendix B, Linked pseudoselection at a GC-conserving passenger). Let *M* be the number of gene copies, *b* the strength of marker drive transmitted to a GC-conserving passenger, and *ε* = min(*α, β*, 1 − *α*, 1 − *β*) the mutation margin for marker mutation rates *α* (*S* →*W* ) and *β* (*W* →*S*). Provided each pair state’s one-step coalescence probability lies between *ε*^2^/*M* and (1 + *b*)/(*εM*), which follows from the pair-block inequalities proved symbolically in Appendix B, Theory, expected coalescence time is bounded between *εM*/(1 + *b*) and *M*/*ε*^2^ (Appendix B, Two-locus coalescence-time bound). For fixed rates with *ε* > 0, linked transmission in this model can therefore shorten genealogies but cannot cap genealogical time as copy number grows. The same bound holds for symmetric four-nucleotide mutation under a GC-only tract rule.

## 6. Discussion

The survey changes the question from whether abundance matters to what more abundance can buy. In the broad sample, median heterozygosity rises while the 99th percentile barely moves: abundance can make a species diverse, but more abundance adds little to the most diverse. The same flattening appears in GC-changing and GC-conserving differences; it is not known to be flat. Its 99th-percentile slope is sensitive to a few species, taxa above ten million have similar median and upper slopes, and demographic history or background selection could move both components together. The survey therefore gives us a flattening to explain, not a proven asymptote; a plateau can have a shallow gradient.

Single-site bias gives the clean positive result. If conversion removes W and mutation restores it, expected W/S heterozygosity is bounded by the ratio of mutation supply to conversion loss, and that bound does not depend on effective population size. This is a true ceiling for GC-changing diversity. It cannot act on GC-conserving sites: there a preference for G or C cannot distinguish the two alleles, and yet the same flattening appears there. Even for GC-changing diversity, the fitted upper scale lies above the central human-rate prediction, leaving its height not fully accounted for. Single-site bias is therefore a genuine ceiling for one component, not a solution to total diversity.

This ceiling need not be fixed across species. If mutation spectra vary with abundance, life history or GC context, the mutation supply—and therefore the ceiling—can shift. The survey gives mixed hints: in mammals the ratio of GC-changing to GC-conserving differences rises with census size, in fishes it falls, and birds show no clear trend, while overall GC content varies only slightly. These exploratory patterns do not establish a changing mutation spectrum, but they identify a simple way for the upper edge to slope rather than remain flat.

Linkage is the natural way to bring the unexplained component within reach. Conversion copies tracts rather than single bases, so a tract covering a GC-conserving site has roughly twice the chance of reaching a GC-changing neighbour as random spacing predicts. Where phase is resolved, we can see which alleles lie together: an offspring can inherit A together with G even when only G has a direct advantage. But opportunity is not transmission, and the Icelandic pedigrees show the difficulty directly. In the two-marker events, both markers were identified because they copied together, so the count of GC-linked passengers is simply the transmission of S. That cannot distinguish bias at one mismatch from a preference for a GC-richer tract. The three-marker events let the middle site choose; offspring inherited the GC-richer allele at about the random expectation. Those data leave a preference for GC-richer tracts possible, not demonstrated.

The wider literature sharpens the same distinction between what happens at a marker and what happens to a tract. One mouse study found no aggregate GC bias in noncrossovers involving several SNPs (Li R et al. 2019). By contrast, Gergelits et al. (2021) found substantial bias in both single- and multi-SNP noncrossovers and noted that historical GC bias in the surrounding sequence and hotspot ascertainment complicate the comparison. Long-read primate and human sperm data also show bias in multi-variant events (Porsborg PS et al. 2025). Schweiger R et al. (2026) report 60.7% GC bias among 1,815 converted SNPs in 1,692 human sperm noncrossovers; the corresponding estimate is 65.7% for converted SNPs in noncrossover reads overlapping a DSB–PRDM9 motif (*n* = 841) and 62.3% in multi-SNP tracts (*n* = 218 converted SNPs, 95% CI 55.7–68.6%). These data show that multi-variant events carry GC bias, but both whole-tract preference and mismatch processing could produce it. The same study identifies an apparently pre-meiotic component with little evidence of GC bias, so the choice of events also changes the bias estimate used in the population model.

Even a genuine tract-level bias would have to clear a second barrier: it must change the genealogy, not merely tilt a single transmission. Gene conversion can carry an allele with a favoured neighbour, but recombination can separate them again, so the effect over many generations depends on how long the association lasts. At a given mutation rate and low diversity, doubling the time since two copies shared a common ancestor roughly doubles the expected number of differences. Shortening that time by a fixed fraction still allows diversity to rise. The two-locus coalescence-time bound makes the requirement explicit: at fixed rates, even strong bias shortens genealogies without capping genealogical time as copy number grows (Appendix B, Two-locus coalescence-time bound). In this model, linked transmission can lower and flatten the diversity curve, but does not by itself set a fixed upper limit. The two mechanisms therefore differ in their population-size dependence: the single-site ceiling is independent of *M*, whereas the linked additional rate of diversity loss, *C*_*M*_, is *O*(1/*M*). Ordinary drift also scales as 1/*M*, so the linked effect can remain substantial relative to drift even as both rates vanish. In the strong-bias example above, genealogical time is still about 20% shorter than neutral. To cap total heterozygosity, biased transmission would need to offset the extra time for mutation as populations grow, even as recombination changes which alleles travel together.

The decisive test is to change phase rather than read it backwards from the passenger. With the focal mismatch and marker spacing held fixed, changing which chromosome carries the surrounding G and C alleles could alter transmission beyond what mismatch-specific bias and joint copying predict (Figure 2). Tests of this prediction would require events identified independently of the passenger outcome, accounting for break initiation, donor orientation, mismatch context and event detection. In yeast crossovers the terminal mismatches were more informative than total GC content (Lesecque et al. 2013). To attribute an effect to D-loop persistence we would also need to measure how long the intermediate remains paired after synthesis begins. Linked GC-biased transmission is a plausible bridge between the two components and a candidate contributor to Lewontin’s Plateau. In the two-locus model at fixed rates, it can shorten genealogies without stopping their growth as copy number increases. Whether linked transmission measurably contributes to the observed flattening, and what sets its height, remain open.

## 7. Methods

### 7.1. Measuring diversity

We count single-base differences between homologues. Both components use all aligned core sites, including matches, as their denominator.

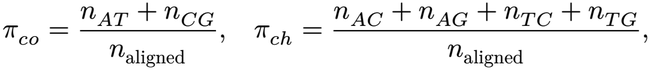

and *π* = *π*_*co*_ + *π*_*ch*_. Here *π*_*co*_ is GC-conserving diversity and *π*_*ch*_ is GC-changing diversity. The share of differences that conserve GC is *π*_*co*_/*π*. In the toad, for example, GC-conserving differences account for 0.377% of aligned sites and about 23% of all single-base differences. The model quantity *π*_*W*/*S*_ = *E*[2*f*(1 − *f*)], with *f* the W frequency, is expected heterozygosity at a W/S site (Figure 3).

We approximate effective size by *π*/(4*μ*) or, for the core, by *N*_*e,co*_ = *π*_*co*_/(4*μ*_*co*_), denoted *N*_*e,core*_. Both estimates reuse heterozygosity and could themselves reflect linked transmission. We estimate census size independently from abundance records. Unless stated otherwise, *μ* = *μ*_*co*_ = 10^−8^.

### 7.2. Paired assemblies and the aligned core

We paired assemblies using project, species and haplotype records. Of 528 candidate pairs, 493 have matching specimen identifiers (ToLIDs) in both names. The other 35 lack a comparable identifier in at least one name. We did not compare BioSample identifiers. FastGA aligned the assemblies in each direction at default settings with `-pafx`. For census analyses we filtered the pairwise mapping format (PAF) files with SweepGA `--num-mappings 1:1`. For tract analyses we considered records in descending score order, keeping each only if it overlapped no retained record on either assembly (Appendix D, Extended methods).

CIGAR counts and denominators omit runs of at least 20 consecutive mismatches. SNV estimates average available directions (`analysis/vgp500_pi.py`); tract statistics weight directions, then pairs, by eligible focal sites. Median relative SNV discrepancy across reciprocal pairs was 2.92% (Figure S7). Primary and alternate assembly paths give local phase, but collapse, polishing and misassembly can distort differences (Rhie A et al. 2021).

We classify 1 Mb windows separately in each direction. Core windows have at most twice the species’ median mismatch density. Among denser windows, we assign those whose transition fraction falls no more than 0.05 below the low-density baseline (the median transition fraction of the core windows) to the fast fringe. We group the remainder as transversion-rich windows (`junk` in the code). For each group we report aligned fractions, *π*, transition fractions and class ratios of GC-changing to GC-conserving differences (amendment A4, `analysis/two_compartment.R`).

### 7.3. Census sizes and survey fits

We used global abundance estimates for birds and land mammals (Callaghan et al. 2021; Greenspoon L, Krieger E, Sender R et al. 2023), RAM Legacy v4.63 stock biomass (Ricard et al. 2023) divided by adult mass to give numbers of individuals, and totals from IUCN assessments. Body masses came from Myhrvold et al. (2015), FishBase, GBIF and the primary literature. We recorded conversions and excluded estimates covering only part of a species’ range (`results/vgp500/v1`).

For the 256 taxa with *N*_*c*_ ≥ 10^4^, we fitted a separate log–log regression of heterozygosity on census size at each percentile, giving each taxon equal weight. These exploratory fits have free intercepts and slopes and omit phylogenetic covariance. A slope *b* gives a relative change of 100(10^*b*^ − 1) per cent per tenfold difference in census size. Within a genome the two components of heterozygosity add. Their separately fitted percentile slopes need not sum to the slope of total heterozygosity.

For the black curve in Figure 1 we used the original core alignments of all 275 taxa, weighting each by log_10_ *N*_*c*_. We minimised 99th-percentile loss for total core *π* over a grid of *uδ*. The asymptote is *A* = *μ*/(*uδ*) = 0.0149729 and the curve reaches half that value at *N*_*c*_ = *A*/(4*μ*) = 374, 322. Here *uδ* = 6.68 × 10^−7^ sets the bend in the curve. The fit cannot identify a molecular rate. Fitting *π*_*ch*_ gives *uδ* = 8.21 × 10^−7^ (Figure 3). The historical reference *L* = 0.0165 is the maximum diversity in the screened census sample plus a margin.

For the binned analysis we retained half-decade bins with at least four entries and weighted each bin by its entry count. The survey uses core estimates for flagged entries, whole-alignment values for other entries with compartments, and original SNV estimates otherwise. Analyses of screened core maxima are exploratory (“Sensitivity of the estimated slopes”).

Phylogenetic analyses use the official VGP Phase 1 tree (VGP/vgp-trees ROADIES v1.1.16b, 123,141 deep-mode gene trees reconciled by constrained ASTRAL-Pro3, 581 tips), which matches 512 of 514 named labels after synonym reconciliation (99.6%; name map with results). Independent contrasts use branch lengths in expected substitutions per site; regressions through the origin use total core diversity (Table S20) and core components (192 screened entries; 82 at *N*_*c*_ > 10^7^). Only the whole-genome sensitivity analysis uses dated class trees for mammals (Upham et al. 2019), birds (McTavish EJ et al. 2025) and ray-finned fishes (Rabosky DL et al. 2018).

### 7.4. Using census size in the conversion model

Pedigree and exome studies (Halldorsson BV et al. 2016; Narasimhan VM et al. 2017) count different events and use different denominators. We therefore vary the rates in sensitivity analyses. To calculate *d* = *uδ* per heterozygote per generation, coverage *u* and transmission probability 1/2 + *δ* must refer to the same eligible events. Rates per marker, gamete or meiosis must first be expressed on the same basis. No further diploidy factor is needed. If bias varies by sex, age, sequence or tract length, the product must be averaged over those contexts. We assume a GC-to-AT mutation rate because the exome study measures total coding mutation per base per generation.

How large could *uδ* be if we set *N*_*e*_ = *N*_*c*_ and require the W/S curve to lie at or above every observation? The largest admissible value is min_*i*_(*µ*/*π*_*ch,i*_ − 1/(4*N*_*c,i*_)) if positive. For 33 taxa (20 screened), *π*_*ch*_ > 4*N*_*c*_*µ*, so no positive value works for the full sample. Removing those taxa leaves 242. For them the largest admissible *uδ* is 3.35 × 10^−7^, giving an asymptote of 0.0298, 4.2 times the central value of 0.0071.

At *N*_*c*_ ≥ 10^7^, the 82 screened taxa and all 109 taxa give the same maximum *uδ. Peromyscus maniculatus* (*π*_*ch*_ = 0.012145 at *N*_*c*_ = 4.0 × 10^8^) sets this maximum at *uδ* = 8.23 × 10^−7^, giving *µ*/(*uδ*) = 0.01215. At high census sizes the fit primarily constrains this ratio. It provides no independent estimate of the molecular rates or of *N*_*e*_. Fitting both rates to total core *π* gives *A* = 0.01646 at roughly 387 times the reference mutation rate and 168 times the central *uδ* product. The data cannot reliably distinguish the two rates (“Census-axis substitution details”, `analysis/central_gbgc_fit.py` ).

### 7.5. Probability that a tract spans neighbouring differences

For every GC-conserving difference, `analysis/vc_count_tract.c` records the joint distances to the nearest W/S difference on each side, including sites with one or both neighbours missing. It sorts sites by query coordinate within contigs and uses 24 logarithmic bins (four per decade) plus an edge bin. Focal sites and neighbours must pass the current PAF core masks. We average each of *q*_both_ and *q*_any_ within species, weighting bins by their counts of GC-conserving sites.

For each direction, the program’s `matches`, `mismatches` and `target_cols` counts must agree with those in `.complete.json` . Its regression test uses a shuffled two-contig alignment with both strands and a full-core mask. The program rejects interleaved contigs.

The human model (Masaki and Browning 2025) mixes two geometric tract-length distributions with means of 16.9 and 724.7 bp. Long events account for a fraction 0.00525 of the total. `analysis/tract_opportunity.R` reuses the histogram across length models. Event fractions *f*_*j*_ and means *m*_*j*_ give reach *K*(*d*) = ∑_*j*_ *w*_*j*_(1 − 1/*m*_*j*_)^*d*^, which combines the component means with length-biased weights *w*_*j*_ = *f*_*j*_*m*_*j*_/ ∑_*k*_ *f*_*k*_*m*_*k*_. We compare the human mixture with the short-only, long-shift and mean-only models. For flank distances *a* and *b, q*_both_ = *K*(*a* + *b*) and *q*_any_ = *K*(*a*) + *K*(*b*) − *K*(*a* + *b*). Absent flanks contribute zero. A tract can cover two W/S sites on the same side, so *q*_both_ undercounts tracts with multiple W/S differences.

In the Poisson reference, distances on either side are independent exponential variables at the whole-genome or core W/S density *ρ*. One tract spans both sides, so they share its length component. With *z*_*j*_ = *ρ*/(*ρ* − log(1 − 1/*m*_*j*_)), the reference probabilities for at least one side and both sides are 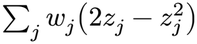 and 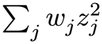. Neither calculation uses the asymptote fitted in Figure 1. For plotting only, the unclassified entry (?) uses the mammal colour.

### 7.6. Directional exposure and local phase

On the same core masks, orient *D*_*i*_(*T* ) = *a*_*i*_ ∑_*j*∈*T*_ *s*_*j*_ to W (*a*_*i*_ = −*s*_*i*_) at W/S sites and to the query (*a*_*i*_ = 1) otherwise: *s*_*j*_ = +1 for query G/C, −1 for target G/C, and zero for GC-conserving differences. The sign response and the bounded response (*D*_*i*(*T*)_/(1 + |*D*_*i*(*T*)_|)) require tracts within one unmasked, ungapped core run. Missing or ambiguous bases, indels, non-core windows and record boundaries break runs. Complete sites require at least two accepted draws per positive-weight component (16 attempts each). We estimate the sign response only from tracts we can observe in full, retaining the original weights for short and long tracts. Across classes, attempt-weighted retention is 77% for the short component, 16% for the long component and 74% for the 20.6-bp component of the mean-only model. Human-mixture median complete fractions are 46% for GC-conserving sites (entry range 7–77%) and 53% for W/S sites (9–81%).

The linear response 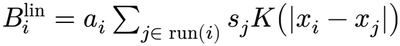 includes the focal position. We sum within the same uninterrupted alignment without redistributing weight beyond its ends. We analyse 125 maternal/paternal or haplotype 1/2 pairs separately from 302 pseudohaplotype pairs (including *Spea* and *Electrona*) and 100 other pairs.

We shuffle signs in groups of 20 consecutive W/S variants within 5-Mb blocks, preserving positions, regional GC counts and the focal genotype. We average observed minus shuffled reinforcement over W/S sites within each entry and weight entries equally. For each pair and direction we resample the same blocks for the observed and shuffled sums (“Directional exposure of individual alleles” and “Haplotypic reinforcement of the focal GC allele”, Appendix C, Additional results, `analysis/phase2/README.md`).

### 7.7. Pre-registration and amendments

The pre-registered survey plan specified a test of the slope at high census sizes. The amendment reports a separate test of the binned 90th percentile across the survey (+0.0655 per decade, *p* = 0.006). It also records the factor-of-two correction, the change to pairwise asymmetry, revised handling of flagged alignments and the GC3 and PSMC analyses. We added the local phase and reinforcement analyses after pre-registration.

### 7.8. Formalisation and reproducibility

Lean 4 verifies the W/S bound at stationarity of the mean, the algebra for partial phase randomisation, mutation and the neutral low-mutation baseline, and the two-locus passenger pair bounds. `PhaseReversal.lean` proves orientation invariance for a stipulated per-mismatch resolution probability. Sequence-dependent D-loop survival, preferential transmission of GC-richer tracts and an upper limit on within-species heterozygosity remain hypotheses (Appendix D, Formalisation).

AI agents implemented and ran code under author direction. `docs/ai-use.md` records synthetic permutation tests, boundary checks and corrected reruns.

## 8. Funding, acknowledgements, contributions

E.G. is funded by NSF PPoSS Award 2118709, NIH R01HG013618, U01HG013760, U01DA057530, U41HG010972, and R01HG013017; computational resources were supported by the UTHSC Center for Integrative and Translational Genomics. We thank the Vertebrate Genomes Project and the G10K consortium for producing the assemblies and the alignment resource surveyed here.

All authors wrote the manuscript. E.G. conceived the study, designed the theoretical model and the data analysis, developed the measurement pipeline and the Lean formalisation, and compiled the census sizes. S.C. developed the alignments used to estimate within-individual diversity from whole-genome assemblies. F.S. contributed the method for excluding segmental duplications.

## 9. AI-use declaration

E.G., S.C. and F.S. designed the study and directed the analyses. AI coding agents in pi.dev, on LunaRoute-served models (DeepSeek-V4.1-Flash including the 1214 build, GLM-5.3 and GLM-5.3-Flash, inkling-2-small, Amazon Ergo, Muse-Spark-Open), helped implement and run analyses, test code, prepare figures, and edit the manuscript in November–December 2026. We used the OpenAI web interface (GPT-6.3 Astra and GPT-6.2 Astra) for secondary review of the argument, code and results, numerical checks, proposed sensitivity analyses, and figure design. Final copy editing suggestions were aided by these models. Appendix F records all provider/model identifiers and token usage observed in the pi session traces, including exploratory and review-subagent sessions. The authors take responsibility for the manuscript and its conclusions.

## 10. Data availability

Zenodo (10.5281/zenodo.25315175) archives the analysis code, formal proofs, summary tables, alignment manifest and AI session records for release `v4.0-ptrsb`, alongside that release’s manuscript, supplement and combined PDF. The project repository holds the full commit history. The alignment manifest lists public GenomeArk URLs and SHA-256 checksums for all 1,053 raw input files. See `docs/alignment-provenance.md` for retrieval and filtering instructions, and for the availability of intermediate files.

## Appendices

Appendix A—Additional figures

Appendix B—Theory

Appendix C—Additional results

Appendix D—Extended methods

Appendix E—Regression tables

Appendix F—AI systems used

### Appendix A—Additional figures

We write W for A or T and S for G or C. At a W/S difference the two genome copies differ in GC content. At an A/T or C/G difference they contribute equally to GC content. Dividing the number of A/T and C/G differences by all aligned sites, including matches, gives GC-conserving diversity.

Dividing the same count by all single-base differences gives the GC-conserving share of variation.

Figures S1A–S6, S9 and S10 draw on 434 entries with positive single-nucleotide variant (SNV) heterozygosity and body mass (`analysis_dataset_primary_swdef.tsv` ). The survey estimate uses core SNV heterozygosity for 98 entries after screening, whole-alignment values for 332 and original SNV values for four without compartment estimates.

We substituted the secondary mass field when necessary, took range midpoints and converted three ranges from milligrams to grams. The factor of ten for *Eleutherodactylus coqui* is an inferred correction (`mass_range_corrections.tsv` ). Figures S7 and S8 use pair-level checks, S11 the original screening tables, S12–S14 the core sample with census estimates and S15 Buffalo’s compilation. `analysis/figS_survey.R` generates Figures S1–S15.

### Appendix B Theory

**Figure S1:**
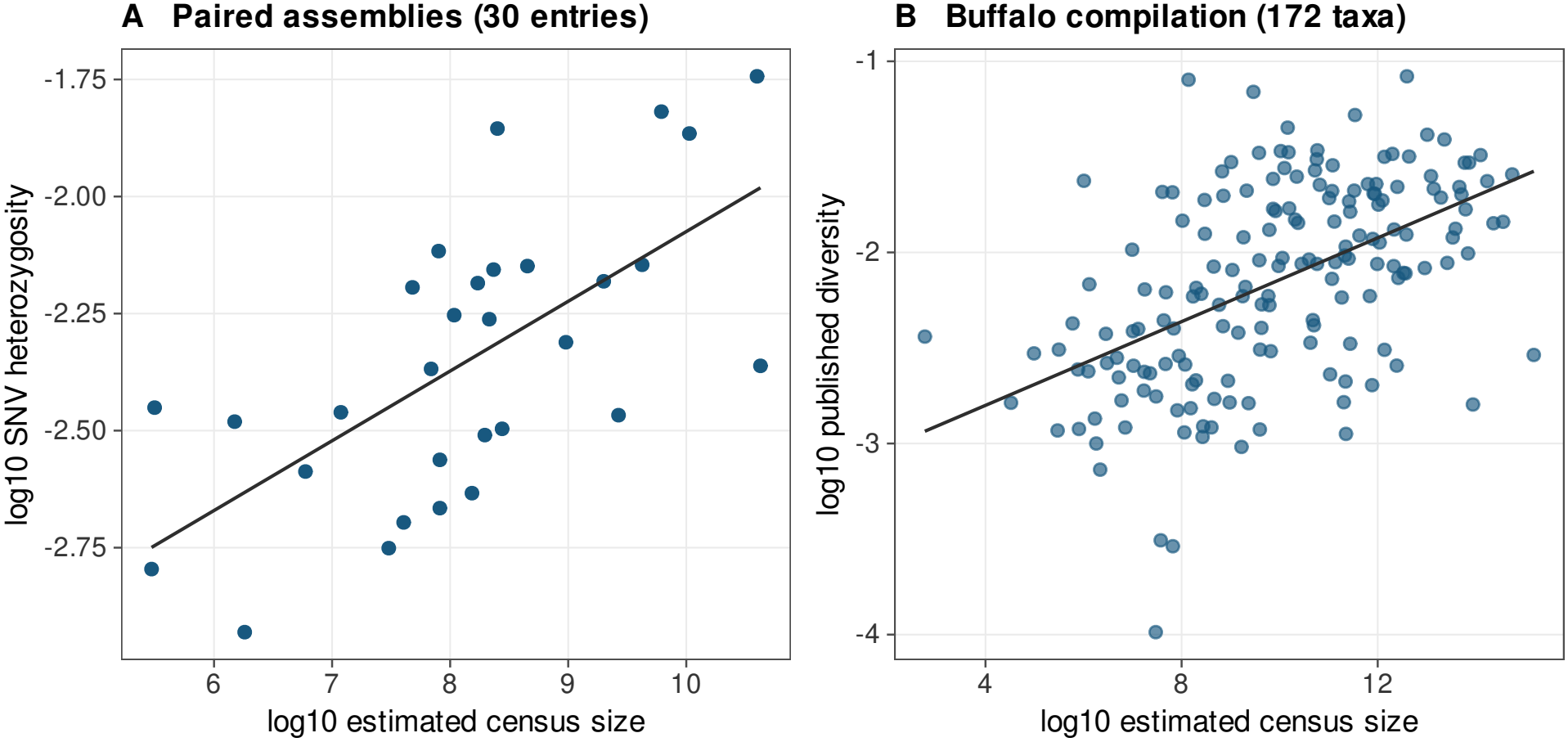
Estimated census size and diversity. *A:* the 30 mass-annotated survey entries with a Buffalo census estimate. *B:* 172 metazoan taxa in Buffalo (2021). Lines are separate least-squares fits on log scales. The survey measures within-individual SNV heterozygosity, whereas the compilation combines published population estimates.

**Figure S2:**
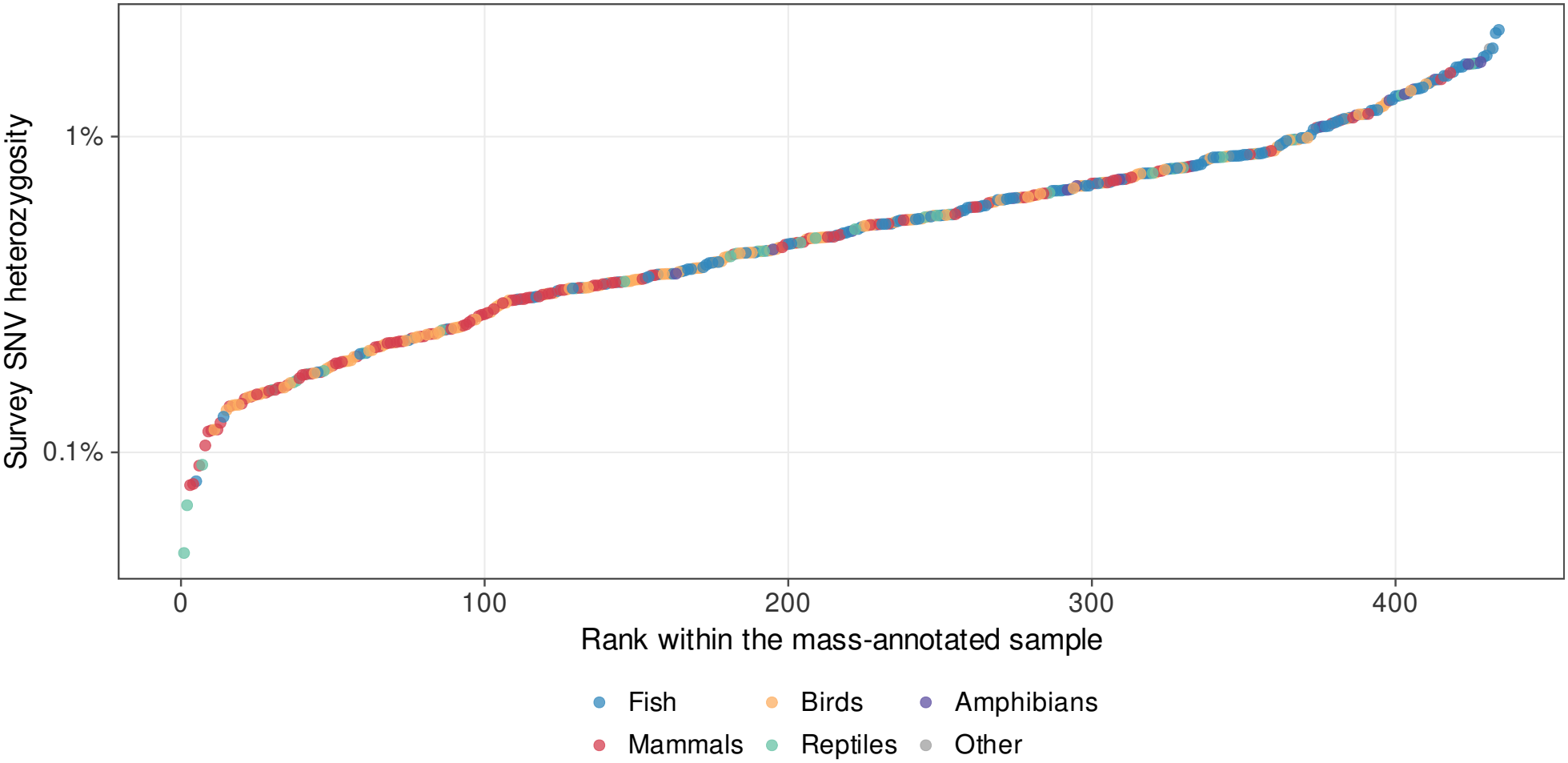
Survey SNV heterozygosity ranked across 434 primary entries with positive mass estimates. Points include non-vertebrate entries. The ranking uses the same sample as the subsequent mass plots.

**Figure S3:**
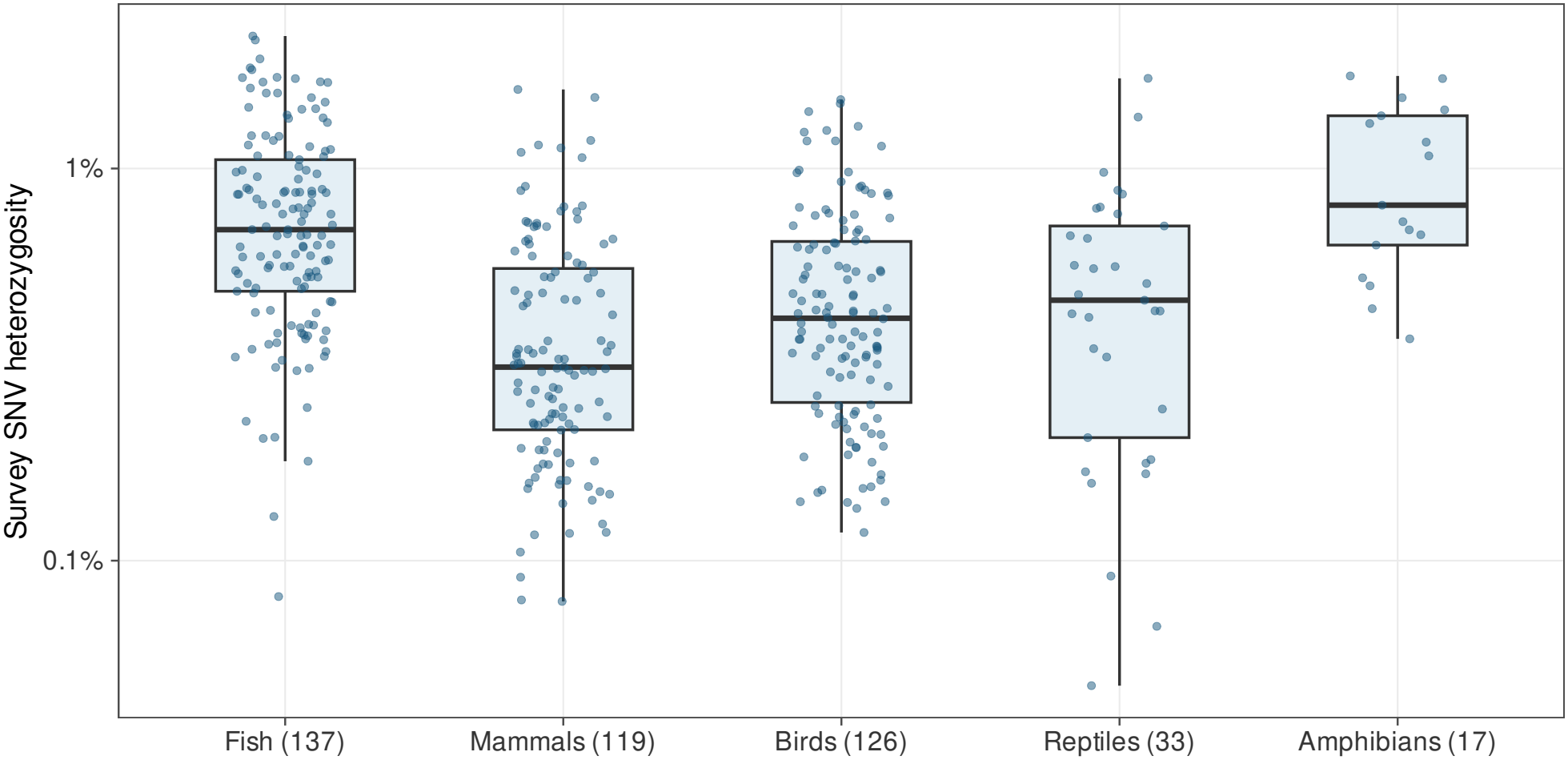
Survey SNV heterozygosity by vertebrate group. Numbers in parentheses give entry counts. Boxes span the middle half of values, lines mark medians and whiskers end at the furthest values within 1.5 interquartile ranges. Points show all observations.

**Figure S4:**
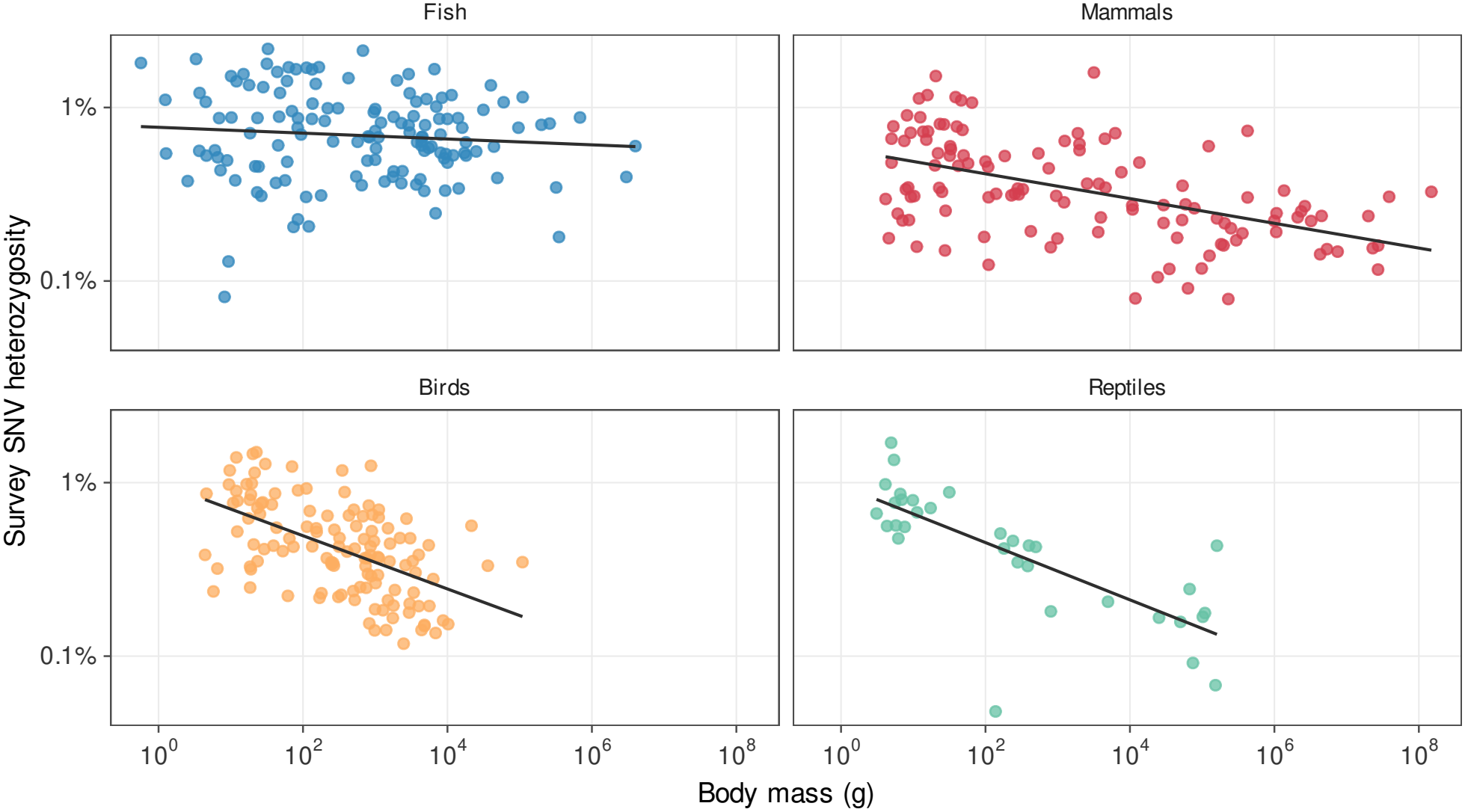
Body mass and survey SNV heterozygosity in four vertebrate groups. Lines are descriptive least-squares fits on log scales. These fits omit phylogeny. See Table S20 for phylogenetically adjusted estimates using the core compartment.

**Figure S5:**
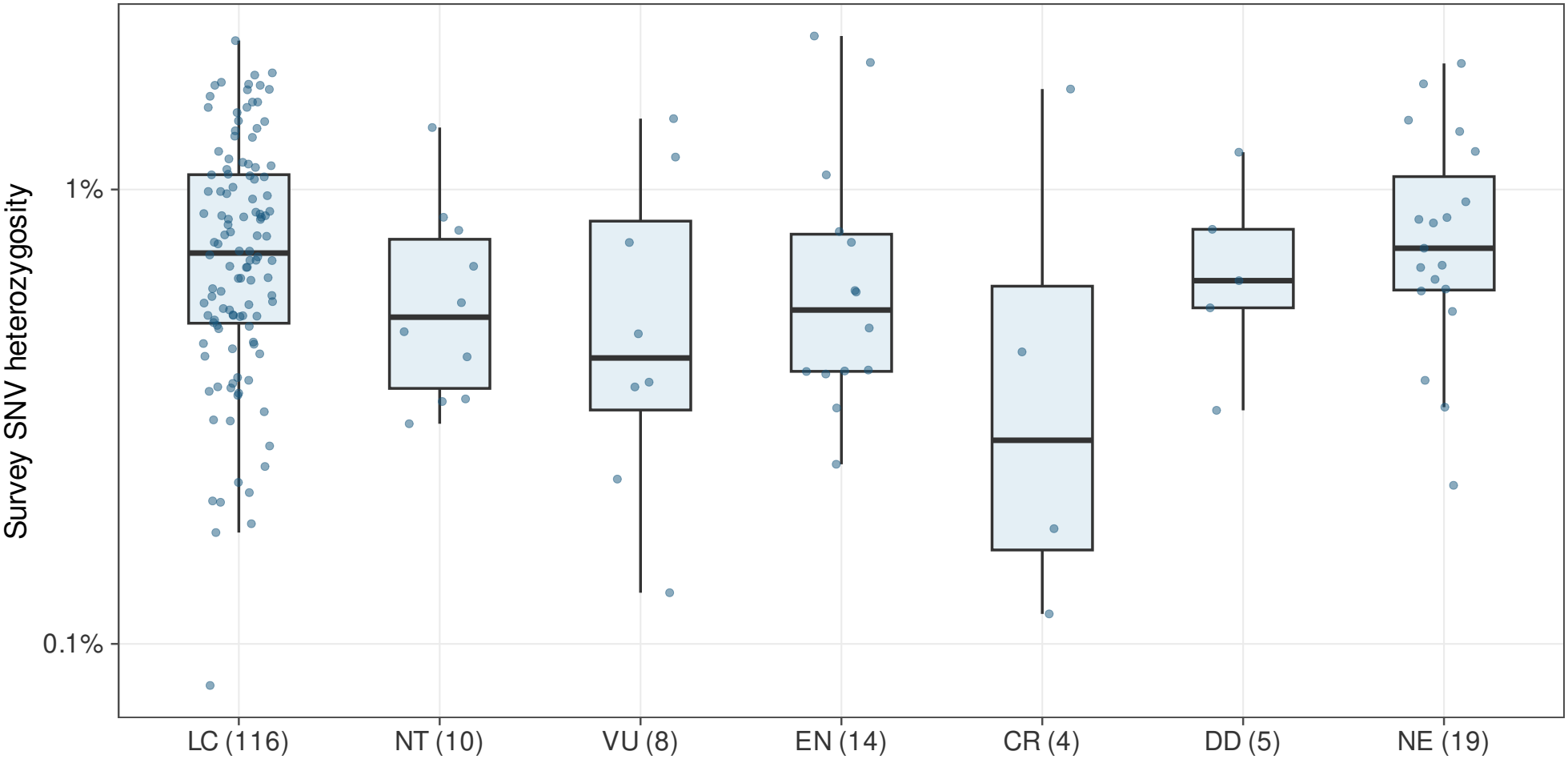
Survey SNV heterozygosity by recorded IUCN category, with entry counts. Boxes and points follow Figure S3. DD and NE denote data deficient and not evaluated. Categories do not measure census size.

**Figure S6:**
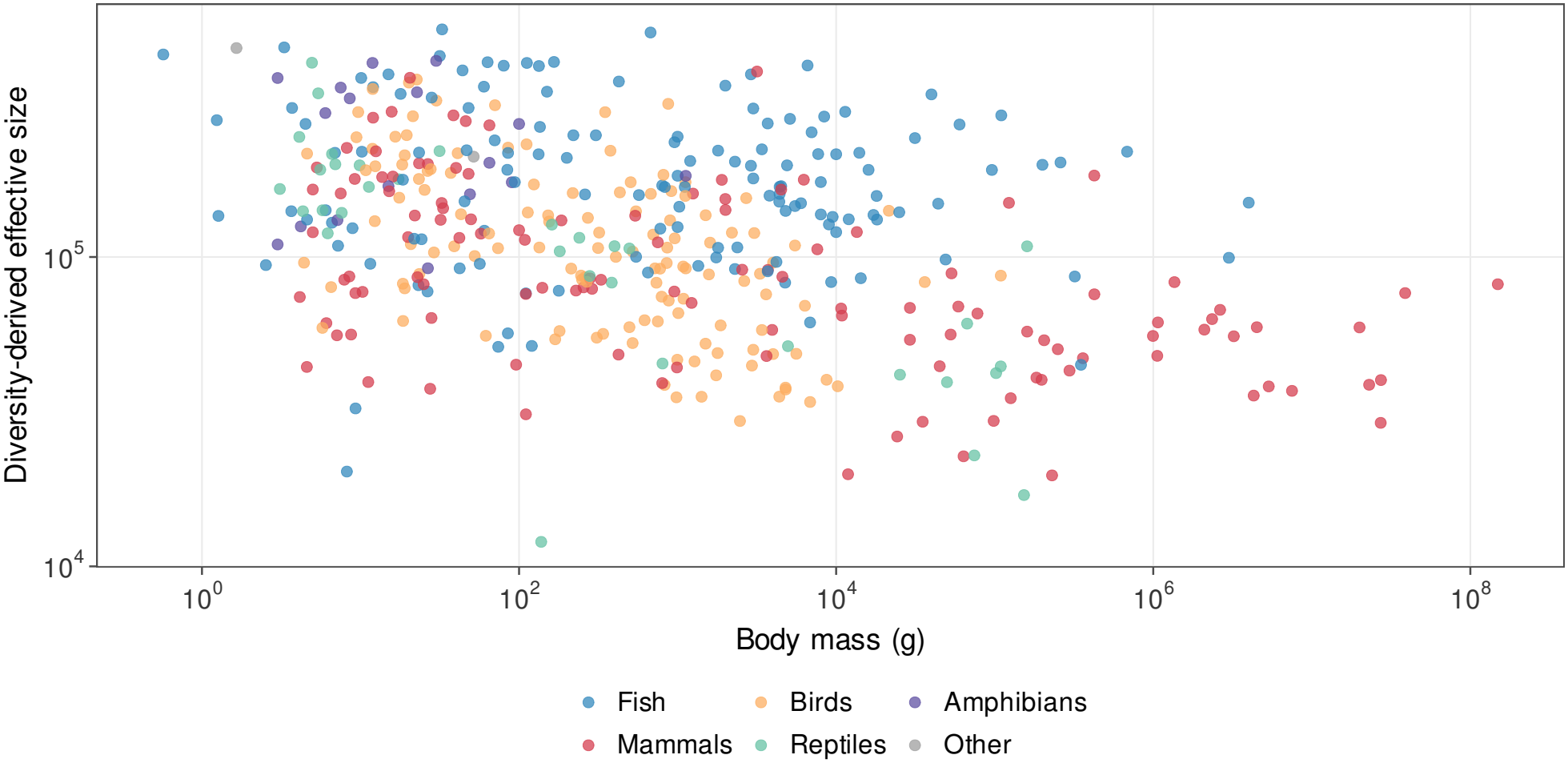
Diversity-derived effective size *π*/(4*µ*) against body mass for *µ* = 10^−8^. This is an algebraic rescaling of SNV heterozygosity, conditional on the neutral approximation.

**Figure S7:**
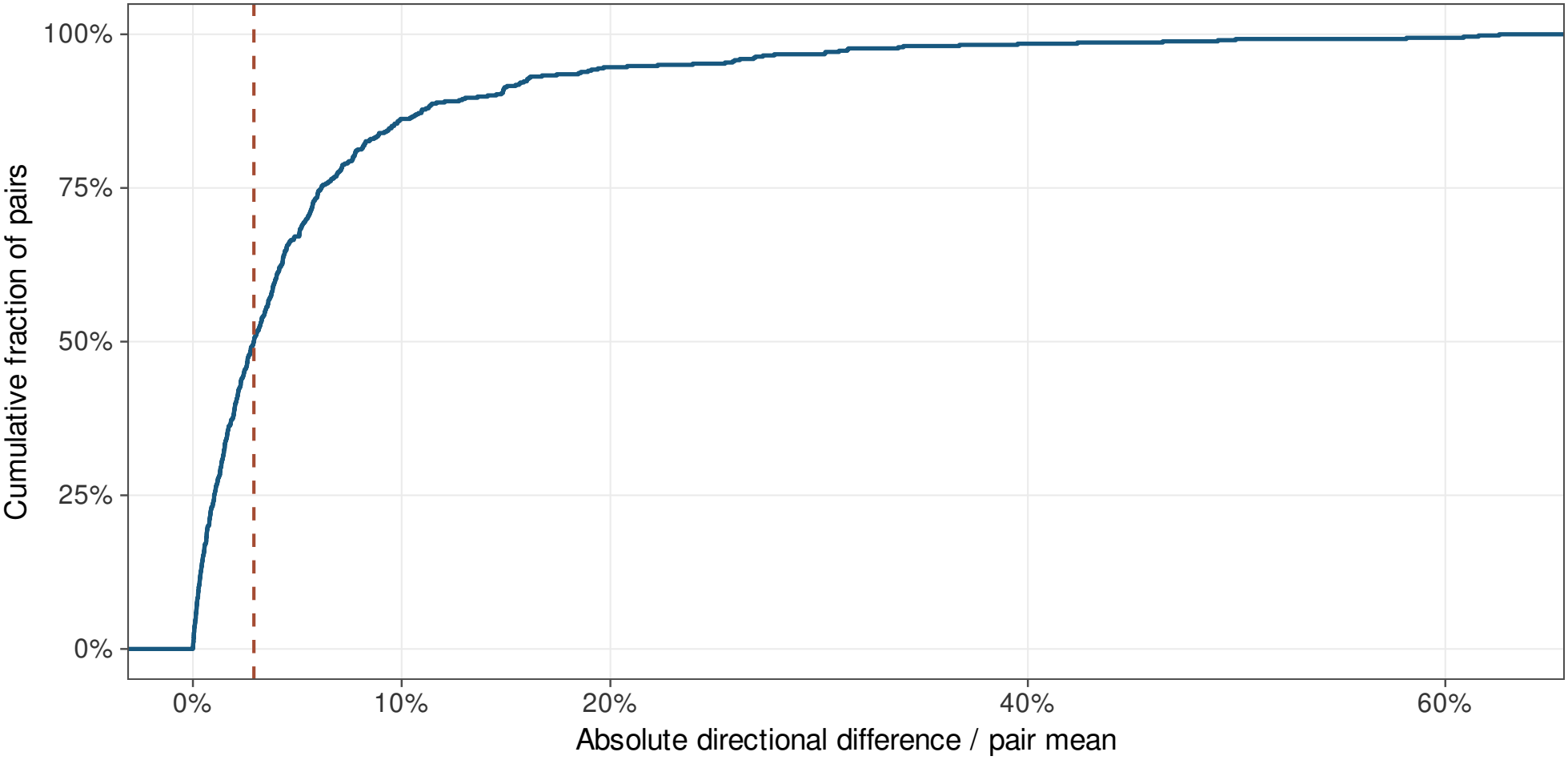
Reciprocal-alignment agreement for the 523 pairs with two directions. The dashed line marks the median absolute difference in SNV heterozygosity divided by the pair mean (2.92%). Four further single-direction pairs are excluded. Source pi_per_pair_qc.tsv.

**Figure S8:**
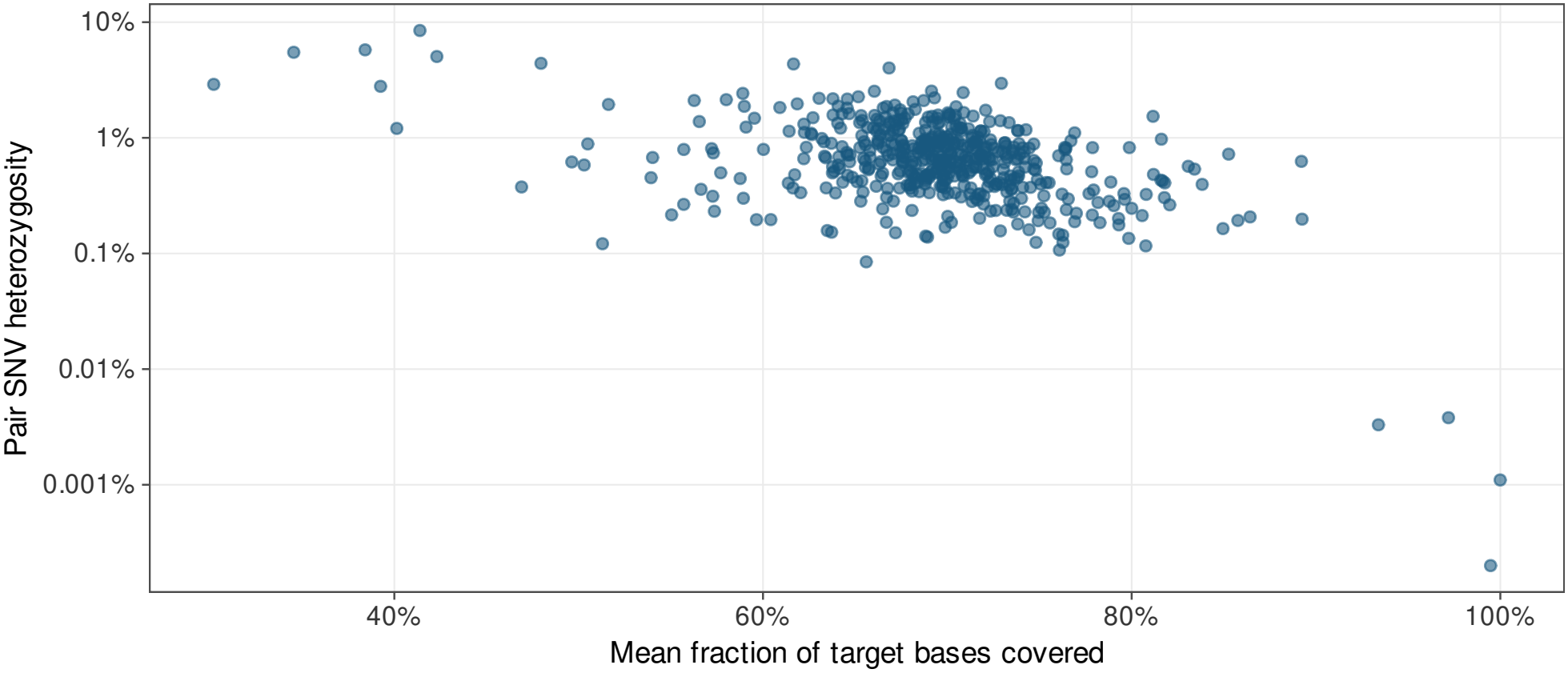
Pairs with higher SNV heterozygosity tend to have lower mean target coverage (527 pairs, Spearman *ρ* = −0.356). Divergent sequences may align less completely. Assembly and alignment errors can also affect both measurements. Source base_coverage_per_pair.tsv.

**Figure S9:**
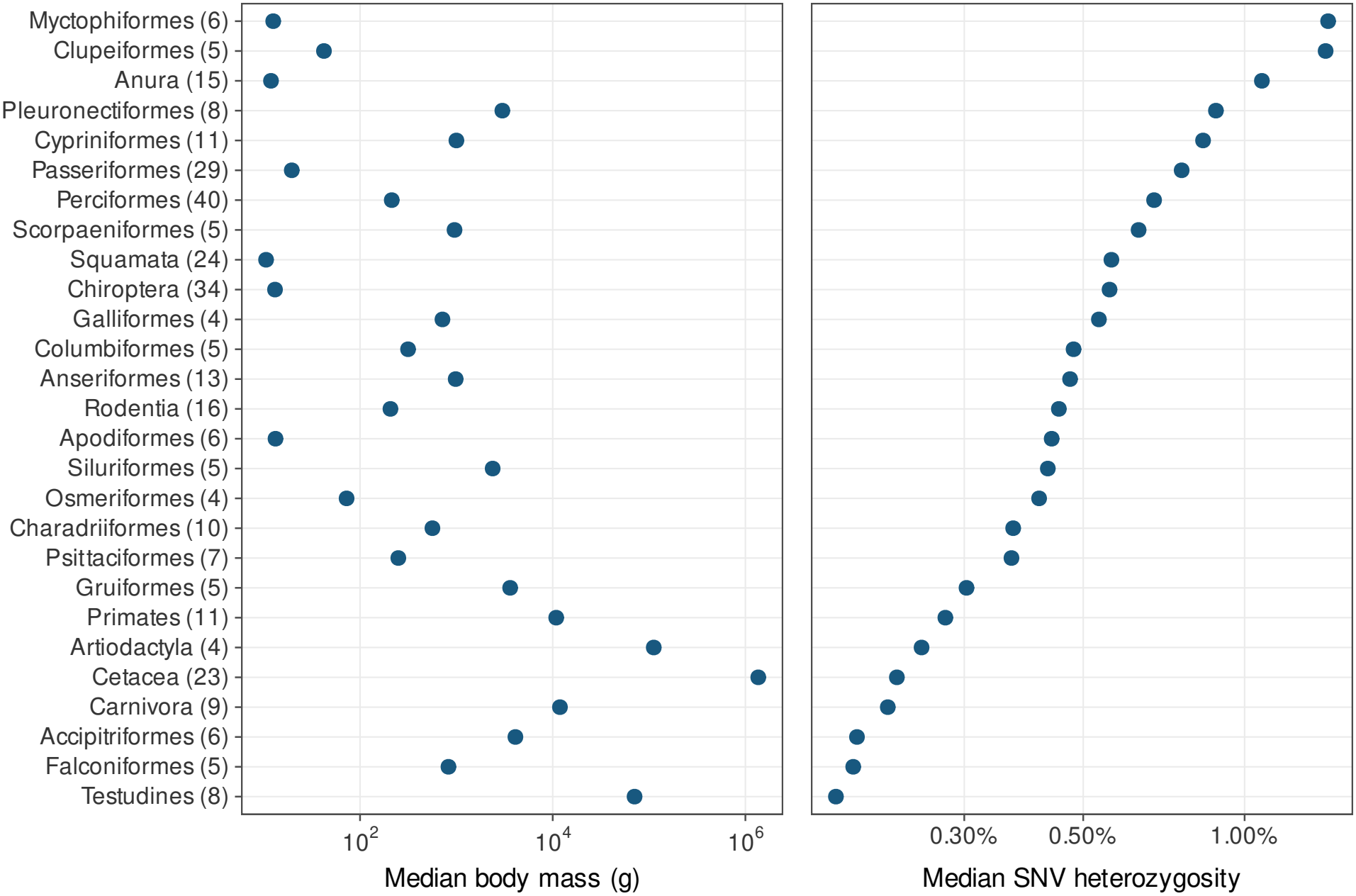
Body mass and SNV heterozygosity summarised by order for orders with at least four entries. Each row shows the two medians for the same order, sorted by heterozygosity. Parentheses give sample sizes.

**Figure S10:**
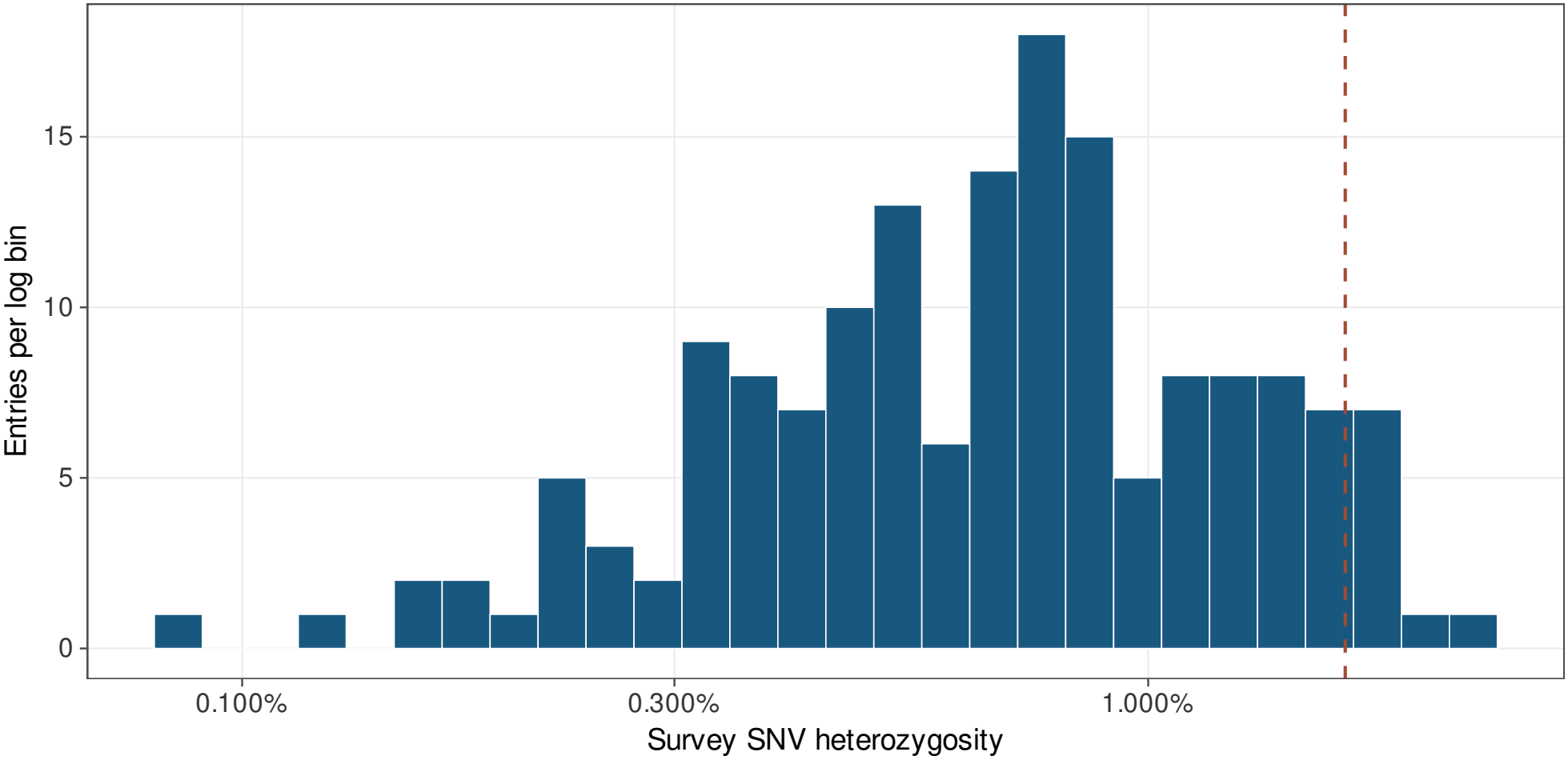
Survey SNV heterozygosity for the 162 mass-annotated primary entries below 100 g. Bins are equally spaced on the log scale. The dashed line is the historical core reference *L* = 0.0165. The survey estimates can include sequence outside that compartment.

**Figure S11:**
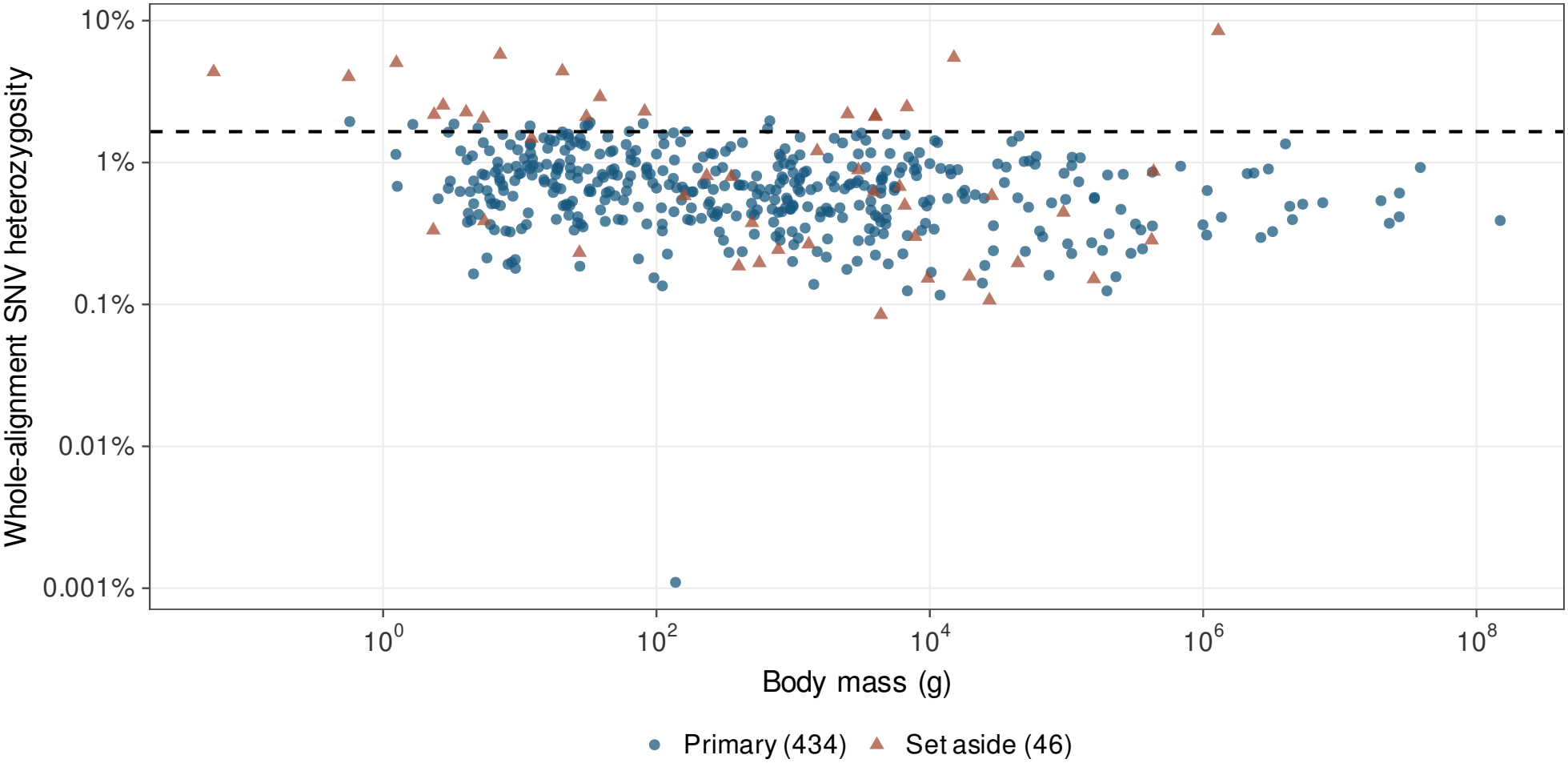
How does screening change the frequency of high values? Of 434 primary and 46 set-aside entries, 12 and 18, respectively, exceed the historical core reference *L* = 0.0165. Both sets use the same positive-mass filter and whole-alignment estimates, which include sites outside the core (`analysis_dataset_primary.tsv` and `analysis_dataset_sensitivity.tsv`).

**Figure S12:**
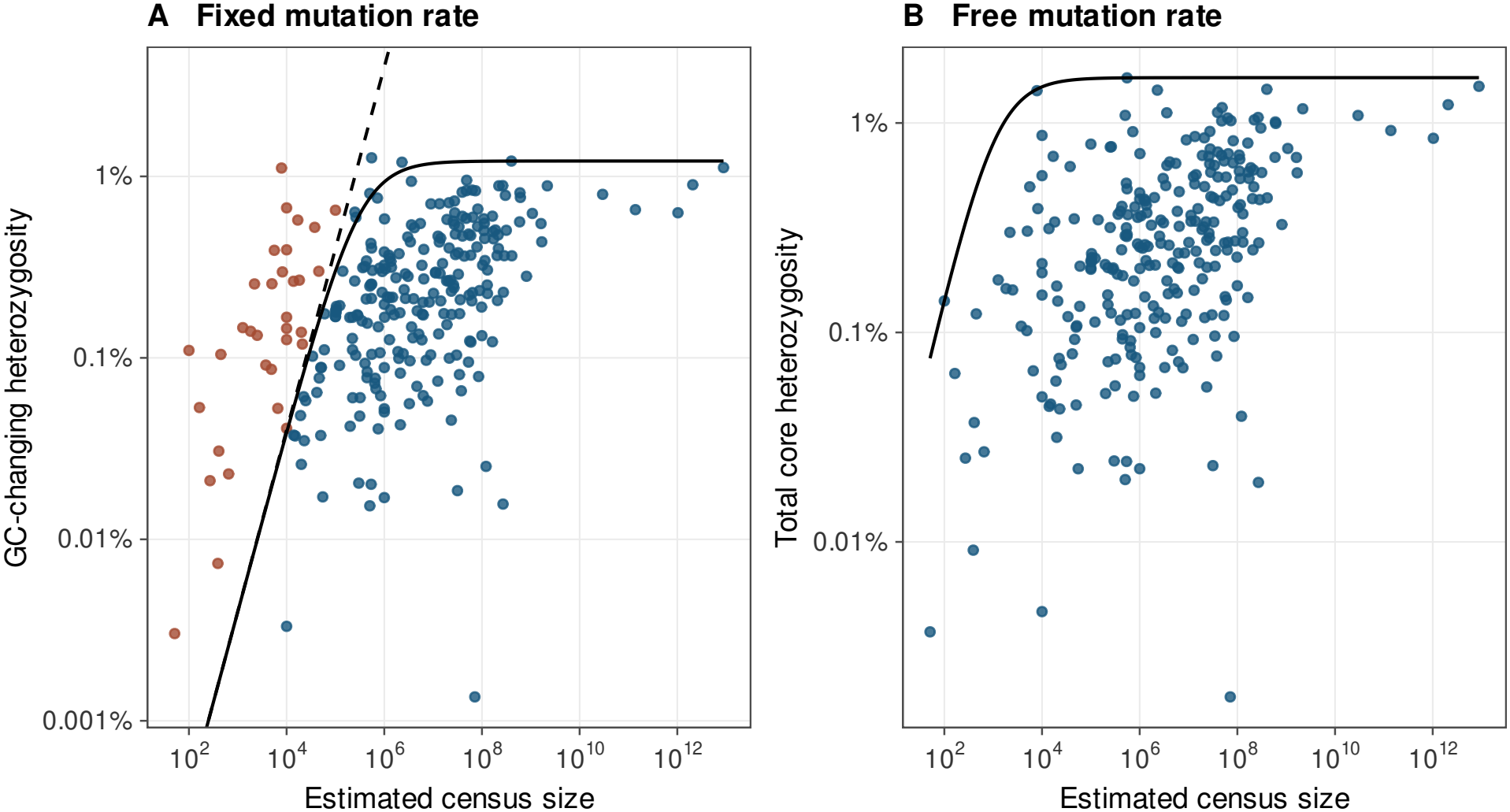
What happens if census size replaces effective size? *A:* The neutral line 4*N*_*c*_*µ* with *µ* = 10^−8^ falls below 33 of 275 observations (rust). A positive bias lowers the curve further. The solid curve bounds only the observations used for the constraint, *N*_*c*_ ≥ 10^7^ (*uδ* = 8.23 × 10^−7^). *B:* Fitting both parameters to total diversity gives *µ* = 3.87 × 10^−6^ and *uδ* = 2.35 × 10^−4^, about 387 and 168 times their respective reference values.

**Figure S13:**
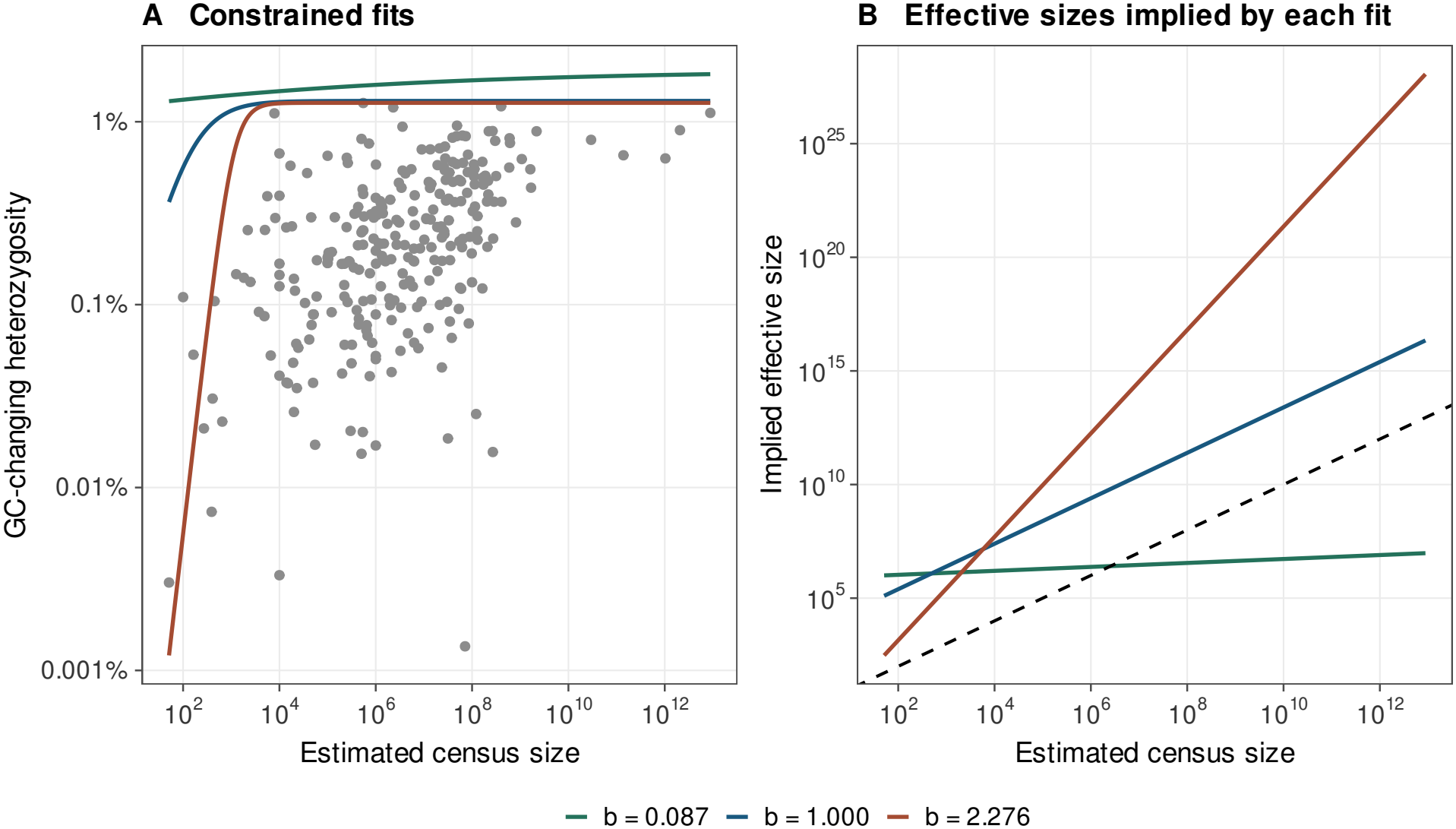
How does the assumed relationship between census size and effective size affect the fit? *A:* Fits of *A*/(1 + (*K*/*N*_*c*_)^*b*^) to GC-changing heterozygosity at three exponents. *B:* Each exponent implies a different relationship 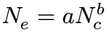 between effective size and census size. The dashed line marks equality. The unconstrained fit gives very large effective sizes (`central_gbgc_scaling_fit.tsv`).

**Figure S14:**
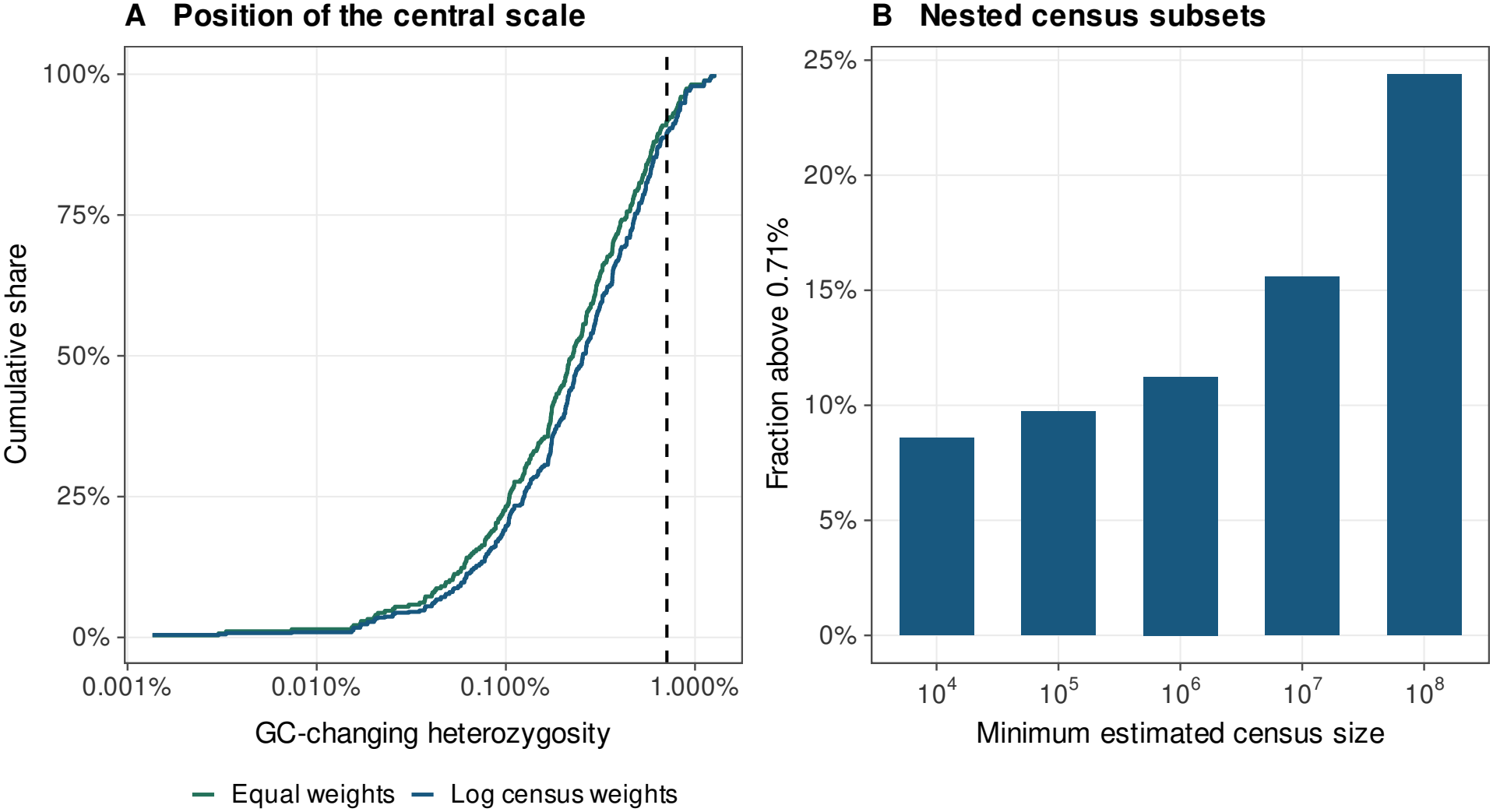
Where does the human prediction fall among vertebrates? *A:* GC-changing diversity exceeds the central estimate of 0.71% (dashed) in 23 of 275 taxa. The two distributions use equal and log-census weights. *B:* Fraction above 0.71% as the minimum census size rises. Each successive sample is a subset of the preceding one.

**Figure S15:**
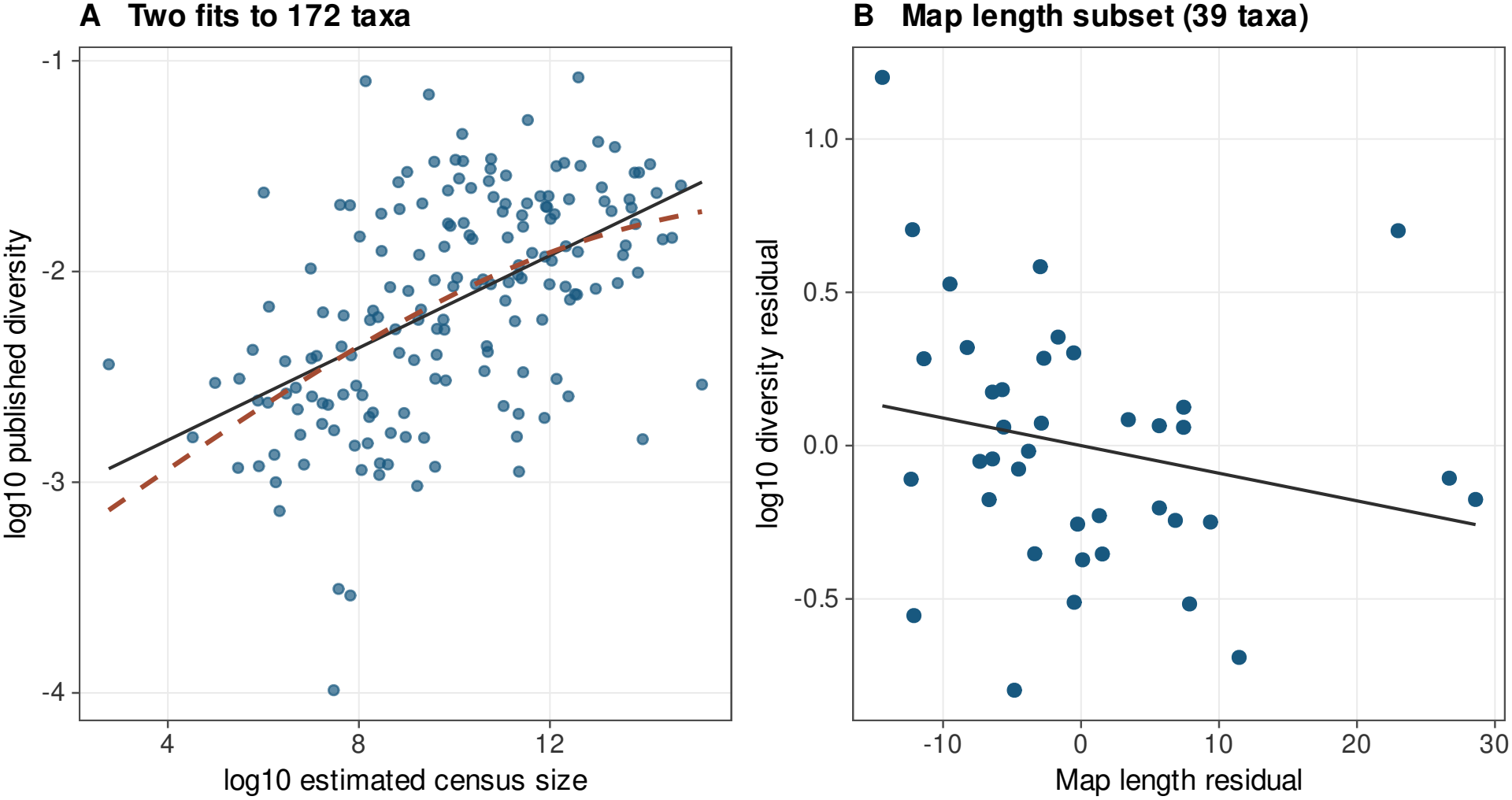
Buffalo (2021) compilation. *A:* the log–log power law (solid) and saturating power law (dashed) have similar support over 172 taxa (Δ AIC ≈ 0). *B:* residuals of log diversity and map length after separate regressions on log census size within the 39 taxa with map lengths. The partial correlation is −0.22.

**Figure S16:**
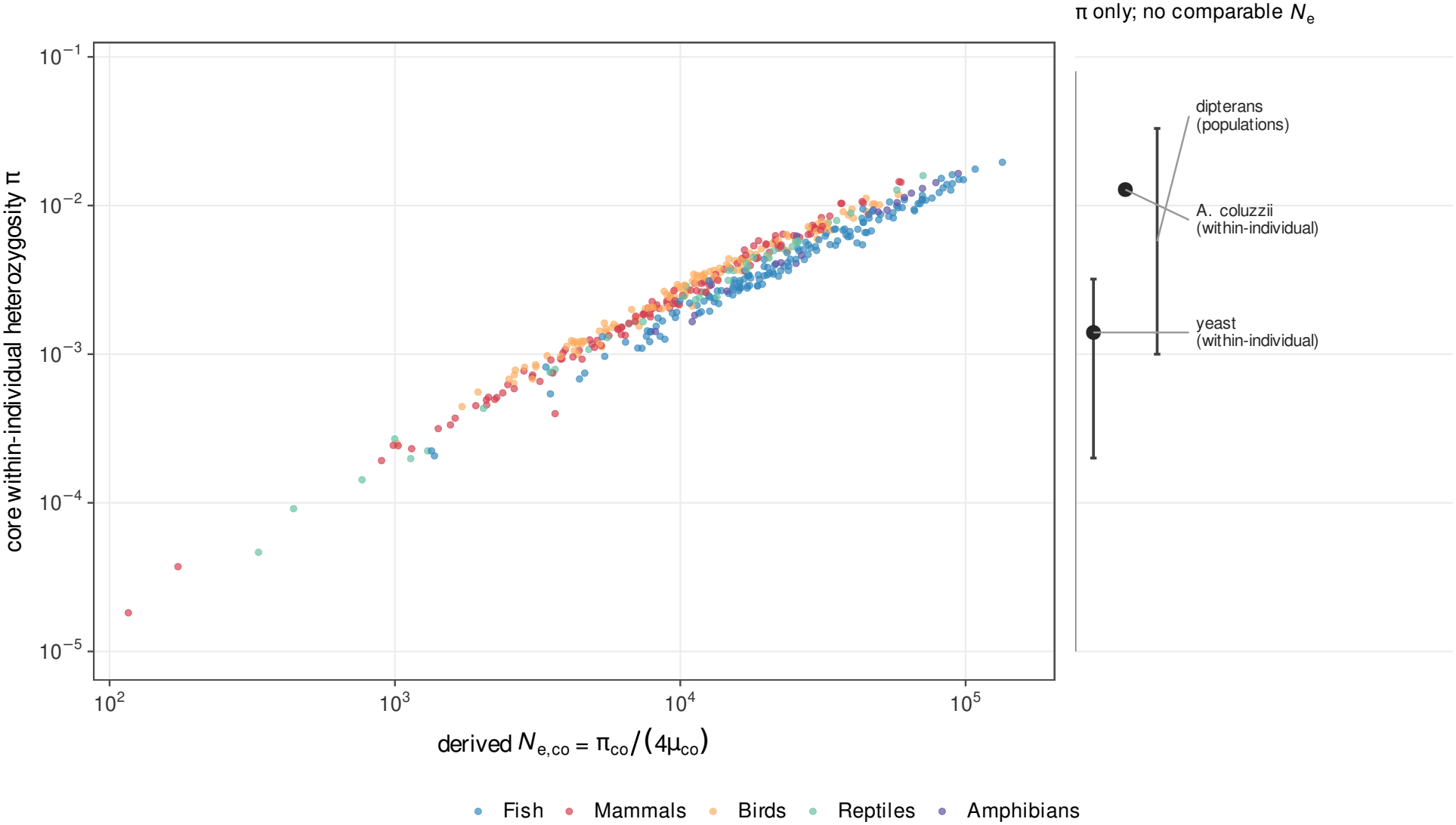
Total nucleotide diversity in vertebrates, yeast and dipterans. Each coloured point is one vertebrate species. The vertical axis shows within-individual heterozygosity in core aligned sequence; the horizontal axis shows effective size derived from its GC-conserving component, *N*_*e,co*_ = *π*_*co*_/(4*µ*_*co*_), with *µ*_*co*_ = 10^−8^. Both axes are logarithmic. The points at right use only the vertical scale because we lack comparable effective-size estimates. They show, for 21 triploid yeast isolates, the median (0.0014) and range (0.0002–0.0032), plus one primary/alternate assembly pair for *Anopheles coluzzii* (0.0128) and published dipteran population estimates (0.001–0.033). The sampling units differ, so we cannot infer a common upper bound on GC-changing heterozygosity.

**Table S1:**
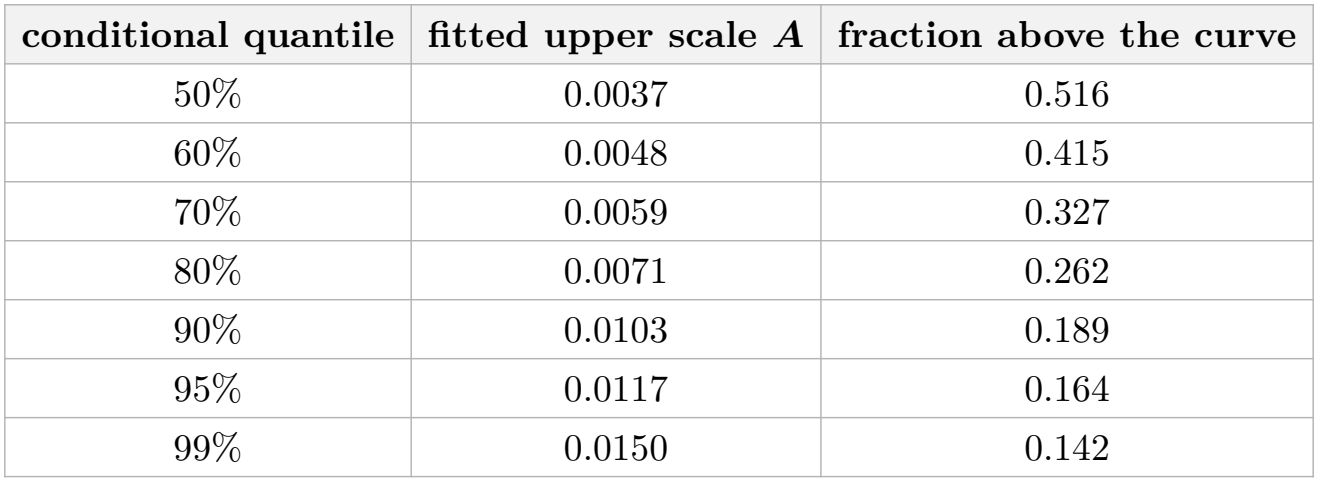
Fitted asymptote of the curve for total core heterozygosity at each percentile, weighting each taxon by log_10_ *N*_*c*_. The last row gives the fit in Figure 1. The molecular W/S calculation uses separate inputs. `analysis/fig01_plateau.R` and `results/vgp500/v1/swdef_audit/ceiling_total_quantile_fit.tsv`.

**Figure S17:**
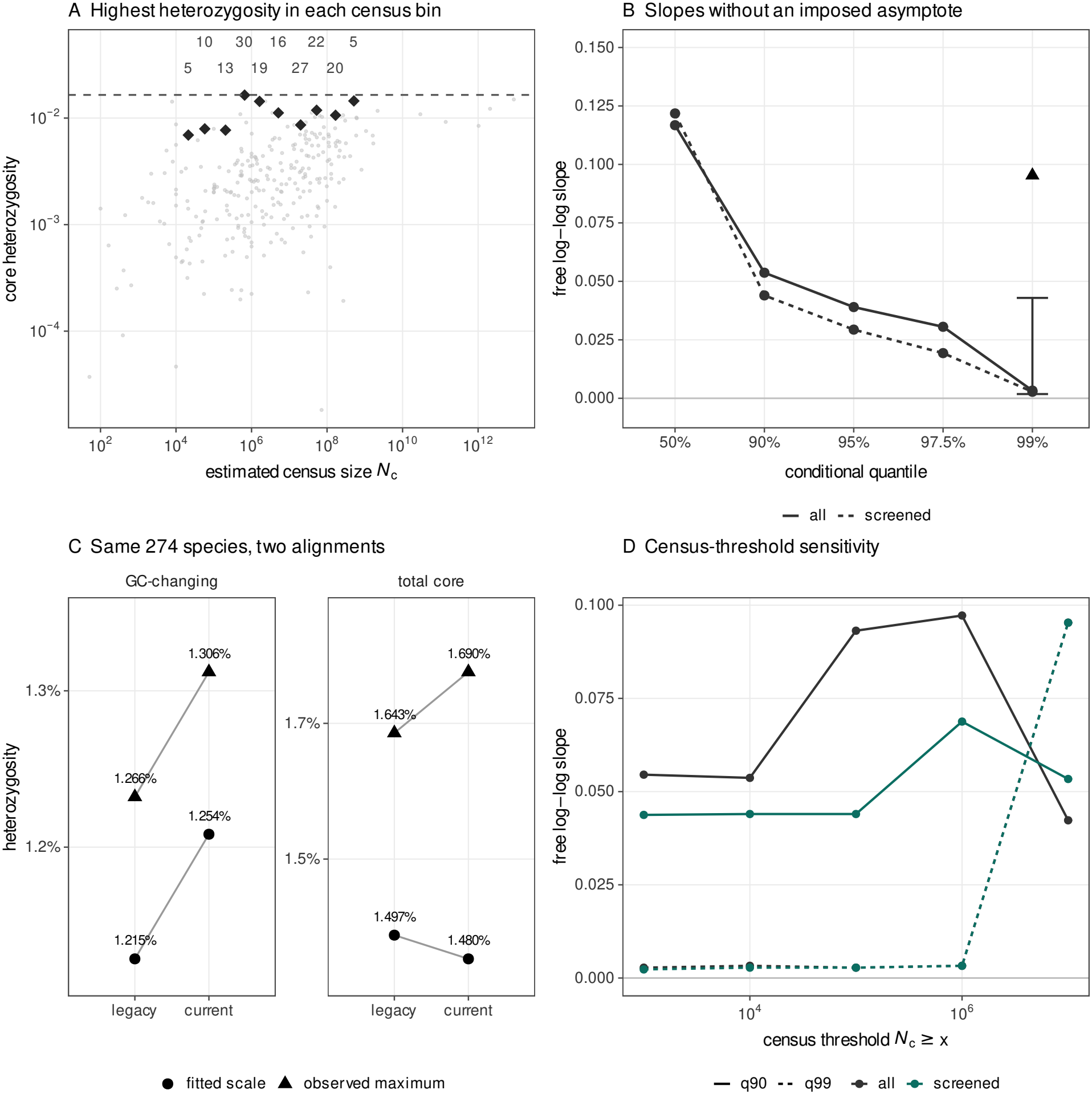
How sensitive are the fits to taxon sampling? *A:* Maximum screened heterozygosity and number of species in each eligible half-decade of census size. The dashed line marks the earlier maximum plus a margin (*L* = 0.0165). *B:* Slopes of percentiles fitted without assuming that heterozygosity levels off. The quantile labels are equally spaced. The vertical interval spans estimates obtained by omitting one taxon at a time. The triangle gives the 99th-percentile slope for the *N*_*c*_ ≥ 10^7^ subset (*n* = 109, slope 0.095). *C:* fitted scales and observed maxima on the same 274 species for both alignment sets. Total fitted scales are 1.497% and 1.480%; total observed maxima are 1.643% and 1.690%; GC-changing fitted scales are 1.215% and 1.254%; GC-changing observed maxima are 1.266% and 1.306%. *D:* slopes as the census threshold changes. `analysis/fig_s_upper_edge.R; analysis/edge_sensitivity.py`.

**Figure S18:**
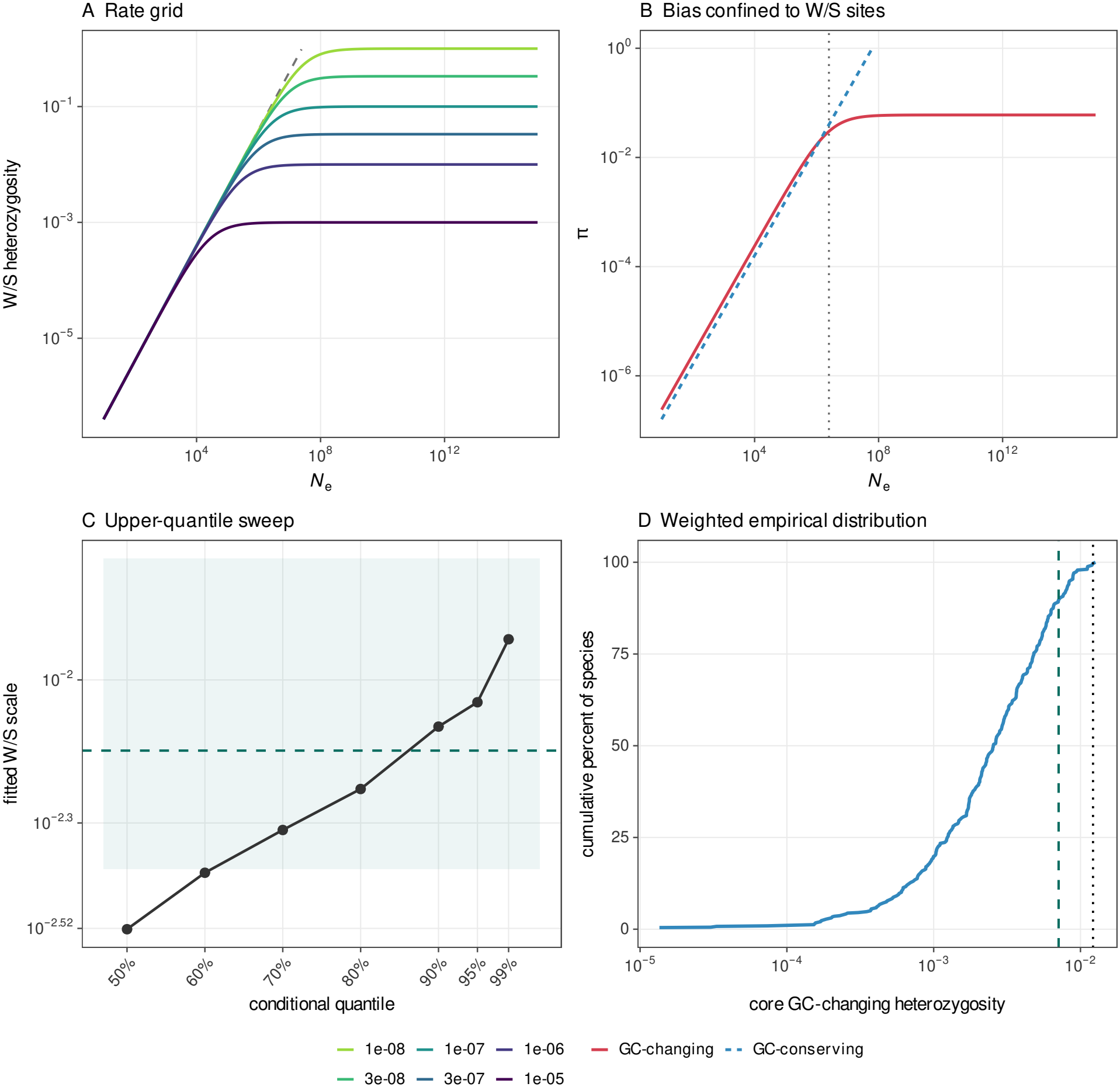
Predictions when only W/S differences experience bias. *A:* Curves for different *uδ* values. The dashed line gives the neutral expectation. *B:* In this model the GC-changing component levels off while the GC-conserving component continues to rise. *C:* Fitted W/S asymptotes by percentile with the wider sensitivity interval shaded. *D:* In the log-census-weighted distribution, the central human calculation lies near the 90th percentile and the fitted asymptote near the 99.7th. `analysis/fig_s_single_site_diagnostics.R`.

**Figure S19:**
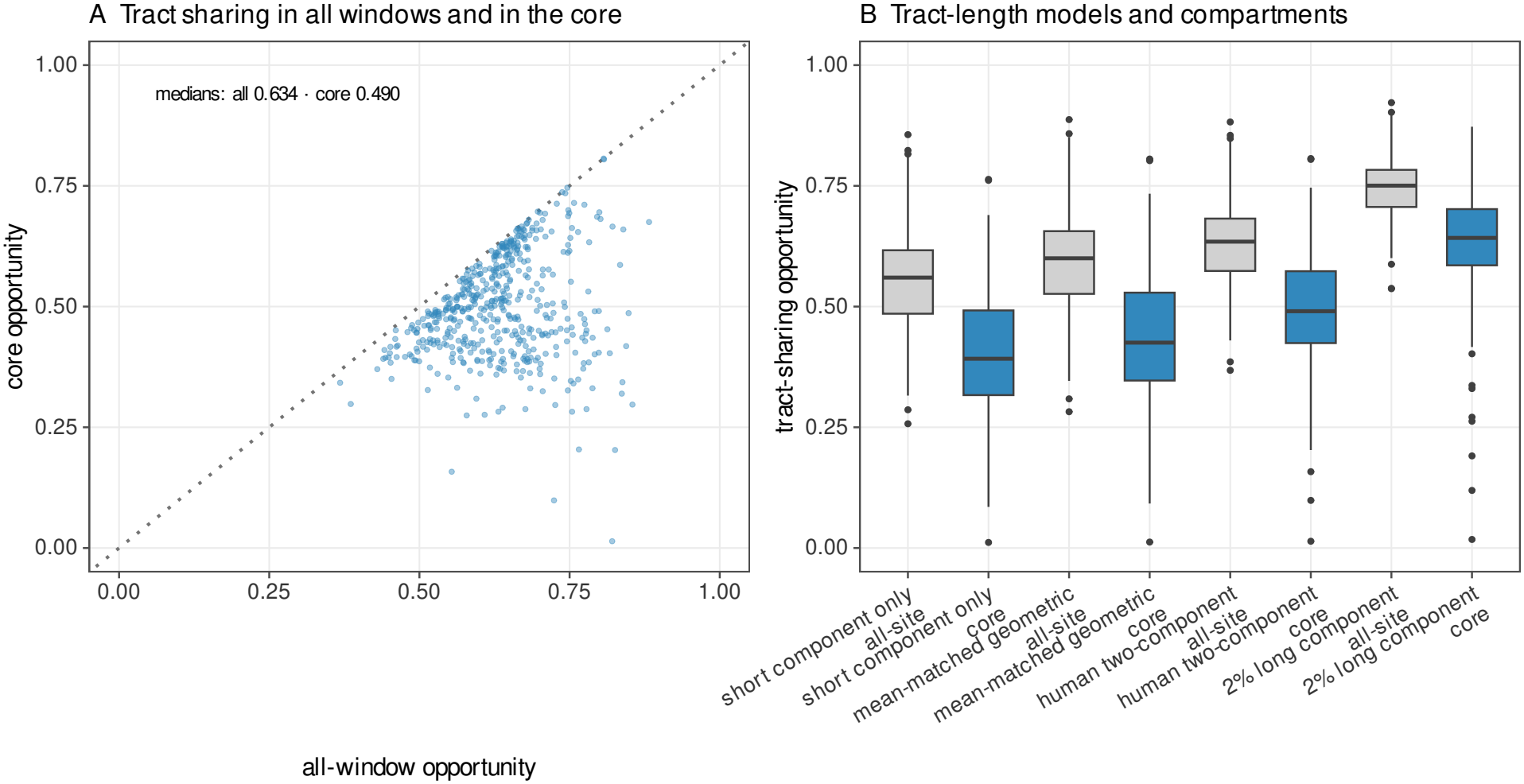
How often does a tract covering an A/T or C/G difference reach a W/S neighbour? *A:* Under the human mixture the median probability is 0.634 across all windows and 0.490 in the core. *B:* Core medians are 0.392, 0.425, 0.490 and 0.642 under the short-only, mean-matched, human two-component and 2%-long models. Each model predicts more sharing than random spacing. `analysis/fig_s_tract_sensitivity.R`.

#### Symmetric copying and the marginal coalescent

Suppose conversion covers a site in an `Aa` heterozygote. A double-strand break is equally likely on either homologue, and the unbroken copy serves as donor, so a conversion gives a 3:1 tetrad either way. With symmetric resolution, the probability that a gamete carries `A` is

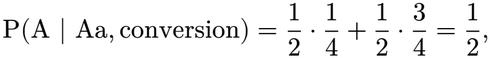

so the mean and variance for a single gamete are unchanged by conversion. With unbiased gene conversion, each site’s marginal genealogy follows the Kingman coalescent even though associations among sites can change (Wiuf & Hein 2000). In this model, heterozygosity can still rise with effective population size. `Transmission.lean` and `Coalescent.lean` check the algebra; the latter takes the Kingman mean coalescence time as an input.

#### Linked pseudoselection at a GC-conserving passenger

What happens to variation at a middle A/T site when the two flanking sites carry W/S differences? We call the middle allele a passenger when it is copied with the flanks. With synthetic rates and *M* = 2, 3, 4 gene copies, we solve the eight-haplotype chain exactly (`analysis/passenger/passenger_reference.py`). At *M* = 4, centre heterozygosity is 0.0707901 under neutrality and with bias confined to the flanks. Copying the centre with the tract gives 0.0684876, a reduction of 3.25%.

A separate two-locus model with one W/S marker and a permanently GC-conserving passenger gives 0.0696376 at the same *M*, a reduction of 1.63% from neutrality. The two models use different rules for copying.

For the passenger frequency *p* with expected pre-mutation shift *a*(*x*), symmetric centre mutation *ν* and λ = (1 − 2*ν*)^2^, stationarity plus the sampling moments gives

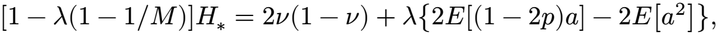

with *H*_*_ = *M*/(*M* − 1) · *E*[2*p*(1 − *p*)] (`PassengerEquilibrium.lean`, `passenger_equilibrium`). Opposite phases can cancel in *E*[*a*]. Diversity can still change because it depends on *E*[(1 − 2*p*)*a*] and *E*[*a*^2^] as well. For a tract covering interval *I*, with subscripts indexing the two haplotypes, *z* indicating a central A allele and *G* counting GC bases in *I, a*(*x*) = *δ* · *E*[1_centre ∈*I*_(*z*_2_ − *z*_1_) sgn(*G*_2_ − *G*_1_) | *x*], and the fair part, the unbiased choice between the two haplotypes, cancels by exchangeability (`tract_shift`).

Define the additional rate

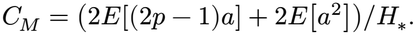

The equilibrium identity rearranges to

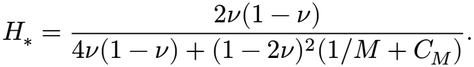

This rearrangement is proved in `PassengerCM.lean` (`passengerCM_fixed_point`). The systematic term 2*E*[(2*p* − 1)*a*]/*H*_*_ and the quadratic term 2*E*[*a*^2^]/*H*_*_ are defined separately as `systematicCM` and `quadraticCM`.

The two-locus example uses strong bias (*s* = 0.25, with marker mutation rates *α* = 0.125 and *β* = 0.0625 and centre mutation *ν* = 0.01). For comparison, the human estimate *uδ* = 1.40 × 10^−6^ gives *s* = 2*uδ*, about 89,000 times smaller than 0.25. The neutral and biased-flank controls give a mean time to common ancestry *T* = *M* at the centre. With full coupling at *M* = 256, *T* /*M* = 0.798, so time falls by 20.2% relative to the controls while *H*_*_ falls by 1.79% at *ν* = 0.01. At *M* = 512, *T* /*M* = 0.794. Thus *T* still grows nearly in proportion to *M*.

Using the human tract-length mixture rather than full coupling, so that *k* = *K*(*d*) is the probability that a tract covering the passenger also reaches the flanking marker *d* bases away, gives *T* /*M* from 0.818 at 1 bp to 0.996 at 100 bp (*M* = 256, *r* = 0). The model keeps the passenger GC-conserving throughout.

We also simulated the eight-haplotype rule at the original synthetic rates from *M* = 4 to 64, with 300 replicates and replicate-level standard errors. Exact values at *M* = 4 are 0.07079 for both controls and 0.06849 under linked transmission. Relative to neutrality, centre diversity under linked transmission falls by 6.2%, 9.9%, 9.4% and 7.0% at *M* = 8, 16, 32 and 64. At *M* = 64, extrapolating *H*_*_/(2*ν*) to *ν* = 0 gives *T* = 64.21 under neutrality (expected 64) and *T* /*M* = 0.81 under linked transmission.

We varied the spacing between the passenger and its two flanking W/S markers in a separate simulation. We drew 60 distance pairs with replacement, in proportion to their frequencies in the two-sided core histogram. The distances came from the assemblies. The rates were synthetic (*M* = 32, *u* = 0.25, *δ* = 0.25, *α* = 0.125, *β* = 0.0625, *ν* = 0.01), with no additional recombination step. Each distance pair used 20 replicates per arm. We used one random seed per draw and shared it across arms. Mean centre heterozygosity was 0.28423 under neutrality, 0.28463 with biased flanks and equal transmission at the centre, and 0.28151 with joint copying. Linked transmission reduced centre heterozygosity by 1.10% relative to the biased-flank control (paired difference −0.00312, Monte Carlo SE 0.00058) and by 0.96% relative to neutrality (−0.00272, SE 0.00064). These SEs describe variation among simulated draws.

In a second experiment we fixed both distances at 20 bp and scaled rates to a target *N*_*e*_ = 10^6^ with *u* = 7.87 × 10^−6^, *δ* = 0.178 and *µ* = *r* = 10^−8^ before scaling. The additional recombination step mixed the gamete distribution with the product of its three marginal distributions. At *M* = 64 and *M* = 128, respectively, mean centre heterozygosity was 0.03663 and 0.03633 under neutrality, 0.03853 and 0.03783 with biased flanks and equal centre transmission, and 0.03566 and 0.03778 with linked transmission. The two copy counts represent the same target population size. Neither the *M* = 64 nor the *M* = 128 comparison clearly resolved the effect of carrying the passenger. See the scripts `tract_empirical_mc.py`, `tract_matched.py` and `tract_final.py` under `analysis/passenger/`.

#### Two-locus coalescence-time bound

Let *M* be the number of gene copies, *s* the marker drive, *k* the fraction of drive transmitted to a GC-conserving passenger (*b* = *sk*), and *ε* = min(*α, β*, 1 − *α*, 1 − *β*), where *α* and *β* are the marker mutation probabilities *S* → *W* and *W* → *S*. In the two-locus model of `analysis/passenger/passenger_reference.py`, write *Q* for the transient pair transition matrix and *ρ* for the stationary weights of a random pair. The expected coalescence time is

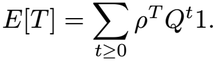

If every transient state has one-step coalescence probability *c*_*i*_ = 1 − ∑_*j*_ *Q*_*ij*_ in [*ε*^2^/*M*, (1 + *b*)/(*εM*)], the survival probability *S*_*t*_ = *ρ*^*T*^ *Q*^*t*^1 obeys *S*_*t*+1_ ≤ (1 − *ε*^2^/*M*)*S*_*t*_ and, when (1 + *b*)/(*εM*) ≤ 1, also *S*_*t*+1_ ≥ (1 − (1 + *b*)/(*εM*))*S*_*t*_. Summing the geometric series gives

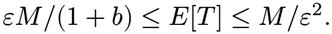

When (1 + *b*)/(*εM*) > 1 the lower bound is trivial because *E*[*T* ] ≥ 1. `TwoLocusCoalescence.lean` formalises this absorption argument.

For a pair block in `passenger_reference.py`, let *i* be the parental S count, *q* = *i*/*M*, and let *a*_0_, *a*_1_ be the conditional parental-S probabilities for the two sampled lineages. The block is

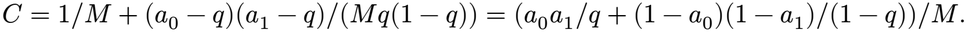

From |*a*_0_ − *a*_1_| ≤ 1 − 2*ε* and 0 ≤ *a*_0_, *a*_1_ ≤ 1,

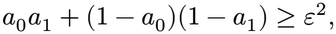

which gives the lower step bound because 1/*q* ≥ 1 and 1/(1 − *q*) ≥ 1. From (*a*_0_ − *q*)^2^ ≤ *q*(1 − *q*)(1 − *ε*)/*ε* and the same for *a*_1_, using *xy* ≤ (*x*^2^ + *y*^2^)/2 gives

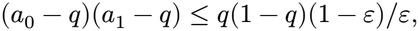

which gives *C* ≤ 1/(*εM*) ≤ (1 + *b*)/(*εM*). In this pair representation the bound on 1/*M* + *C*_*M*_ is

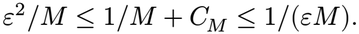

`PassengerCM.lean` proves this from the pair-block bounds and the stationarity identity (`passengerCM_two_locus_bounds`), given the pair-process decomposition described above. The additional rate is therefore *O*(1/*M*) at fixed positive mutation margin.

`ParentalBounds.lean` proves the structural inequalities symbolically for every real parameter tuple in the stated domain (`two_locus_structural_bounds`, `parentalS_pairCoal_bounds`). `PassengerCM.lean` derives the pair-coalescence bound on 1/*M* + *C*_*M*_ from them and the pair-block decomposition (`passengerCM_two_locus_bounds`). `verify_bounds.py` remains a numerical regression check against `passenger_reference.py` on deterministic and random parameter sets. The reduction from the full haplotype chain to the reversed pair process and the averaging of blocks over stationary marker counts are paper arguments, not formalised end to end in Lean.

##### Four nucleotides

If mutation is symmetric among A, C, G and T and tract choice depends only on GC content, the GC/AT class process is the two-state mutation process. With total per-base mutation probability *θ* divided equally among the three alternative bases, the class transition probability is 2*θ*/3 in each direction. Mutations within a GC class do not enter the GC-only tract rule, so the same pair process and bound apply with *ε* = min(2*θ*/3, 1 − 2*θ*/3). `verify_bounds.py` checks the class lumping on the symmetric four-state matrices.

#### Conditional co-transmission in human noncrossovers

We used the public Icelandic pedigree tables of Pálsson et al. (2025). Of 28,660 observed noncrossovers, 28,498 lacked an ambiguous-owner flag. We required informative SNPs with consistent grandparental phase. We defined the GC-richer background using the typed markers in each comparison.

In 459 events with two converted SNPs, one W/S and one A/T or C/G, the allele on the S-bearing haplotype at the GC-conserving marker was transmitted in 286 events (62.3%, approximate 95% interval clustered by proband 57.8–66.8%). At A/T markers, A was transmitted in 51 of 79 events when on the S-bearing haplotype and 25 of 66 when on the W-bearing haplotype. At C/G markers the corresponding counts for C were 103 of 158 and 65 of 156. Because we required both markers to be converted from the same source, copying the S-linked passenger and copying S are the same outcome in this set.

For 33 events with exactly three informative SNPs, we required both outer W/S markers to be converted and both S alleles to lie on one haplotype. We included the central A/T or C/G site whether or not it was copied. The centre followed the flanks in 19 of 27 events with an S-richer donor and in 5 of 6 with a W-richer donor, so in one of those 6 events the centre came from the S-bearing haplotype. The S-linked allele therefore reached the offspring in 19 + (6 − 5) = 20 events (60.6%, Wilson 95% interval 43.7–75.3%).

Of the 33 events, 27 had an S-richer donor and 24 copied the centre. Those totals alone imply at least 18 transmissions of the S-linked allele. Pairing donor status and centre copying at random gives an expectation of (27 × 24 + 6 × 9)/33 ≈ 21.3, where 9 is the number of events that did not copy the centre. The median span between outer markers, inclusive, was 3,269 bp. Only eight spanned at most 1 kb.

As a separate check, we required both converted outer markers to be GC-conserving and the interior SNPs to give a nonzero net GC contrast, including interior markers whether converted or retained. The source of the outer alleles was richer at the interior markers in 17 of 38 events (median span 7,882 bp). Neither the centre-copying comparison nor this interior-marker contrast resolves a preference for the GC content of the tract as a whole.

We used `analysis/passenger/passenger_check.py` with the pinned data release.

#### Why might a transmission bias persist?

Meiotic recombination contributes to chromosome segregation and fertility, so why should repair favour G or C? One hypothesis is that homology promotes conversion, which in turn maintains homology. Repeated invasion and template switching occur in both crossover and noncrossover repair (Ahuja et al. 2021). Whether this feedback would maintain a particular conversion rate or a preference for GC remains unclear. Phylogenetic models of stabilising selection on GC-biased gene conversion (gBGC; Clessin et al. 2025) leave the molecular origin of the bias unspecified.

`RecombinationHomology.lean` checks the algebra of the proposed feedback.

#### Relating transmission odds to energy

One way to assign weights to the repair outcomes in the main text is to assume equilibrium. Under that additional assumption, an outcome *H* in context *C* can be given the Boltzmann weight

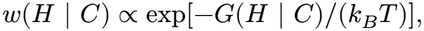

so that two equally accessible outcomes satisfy ln[*P* (*H*_1_)/*P* (*H*_2_)] = −(*G*_1_ − *G*_2_)/(*k*_*B*_*T* ), where *G* is a free energy and *T* is temperature. A driven, nonequilibrium repair history can give different odds. We did not fit molecular energies or kinetic parameters. Equal-length, gap-free sequences differing only by A/T or C/G have equal GC counts. Predicting a direction then requires another difference, such as sequence order or repair kinetics.

### Appendix C Additional results

#### Which comparisons depend on the sample?

Among the screened taxa with *N*_*c*_ > 10^7^, omitting one bat, *Pipistrellus pipistrellus*, gives slopes of +0.135 for GC-changing diversity (*p* = 0.204) and +0.140 for GC-conserving diversity (*p* = 0.157). Both estimates are positive, but neither is clearly distinguishable from zero in this subset (`results/vgp500/v1/pgls/ws_core_high_census_sensitivity.tsv`).

Figure S17 shows how the choice of species and census range affects the fitted percentiles. Figure S18 varies the single-site parameters. Figure S19 compares tract lengths and alignment compartments. The main Methods section “Probability that a tract spans neighbouring differences” and Appendix D, “Current-PAF compartment masks” describe the spacing reference, distance bins, contig boundaries and pooling of alignment directions.

#### Multi-variant conversion observations

Schweiger et al. (2026) counted 1,815 converted SNPs in 1,692 noncrossovers from 15 sperm samples from 13 donors. The motif and multi-SNP subsets draw on these same SNPs. The comparison with pre-meiotic events uses the study’s blood and low-recombination sperm data (“GC bias in NCO tracts” and Extended Data Fig. 4).

**Table S2:** GC bias among converted SNPs. In the multi-SNP row a tract contributes more than one observation. The percentage therefore describes converted markers, whereas the probability of copying a whole tract would require counting events. Schweiger et al. (2026), doi:10.1038/s41586-026-10901-0.

| **subset** | **GC bias** | **sampling unit and interval** |
|---|---|---|
| all sperm NCOs | 60.7% | 1,815 converted SNPs in 1,692 events; 95% CI 58.4–63.0% |
| NCO reads overlapping a DSB–PRDM9 motif | 65.7% | 841 converted-SNP observations; 95% CI 62.4–68.9% |
| multi-SNP tracts | 62.3% | 218 converted-SNP observations; 95% CI 55.7–68.6% |
| blood NCOs | 44.4% | converted-SNP observations; 95% CI 40.9–47.9% |

#### When does one tract reach both neighbours?

Suppose the nearest W/S differences lie *a* bases to the left and *b* to the right of a GC-conserving site. A tract spanning both must cover the distance *a* + *b*. Conditional on covering the focal site, its probability of covering both neighbours is *q*_both_ = *K*(*a* + *b*), where *K*(*d*) is the probability that a tract covering the focal site also reaches a site at distance *d*. A tract may reach two W/S differences on the same side, so this criterion misses some tracts carrying several W/S differences.

Across 514 core entries, the median *q*_both_ under the human two-component model is 0.213 (quartiles 0.179 and 0.262), compared with 0.088 under random spacing. Each entry exceeds its own random reference. In the 191 screened entries with census estimates, the medians for observed and random spacing are 0.202 and 0.089. The median within-entry ratio *q*_both_/*q*_any_, where *q*_any_ is the probability of reaching at least one neighbour, is 0.434. These exploratory model estimates date from 13 December 2026.

**Table S3:** Probability of reaching both neighbours under four tract-length models for 514 core entries. Bin low uses the upper integer endpoint of each distance bin, giving a lower bound; bin high uses the lower integer endpoint, giving an upper bound. Their separation measures the effect of grouping distances. `analysis/phase/both_flanks.py`; `results/vgp500/v1/swdef_audit/phase/both_flanks_summary.tsv`.

| **tract model** | **any W/S** | **both sides** | **random both** | **bin low** | **bin high** |
|---|---|---|---|---|---|
| human two-component | 0.490 | 0.213 | 0.088 | 0.190 | 0.241 |
| short only | 0.392 | 0.110 | 0.002 | 0.091 | 0.134 |
| mean-matched | 0.425 | 0.130 | 0.003 | 0.109 | 0.157 |
| 2% long | 0.642 | 0.375 | 0.219 | 0.345 | 0.409 |

#### Which alleles lie together in a tract?

For 15 entries with maternal and paternal haplotype labels, we retained sampled tracts contained in a single alignment record. Long tracts cross boundaries more often. The median retained fraction is 0.69 (range 0.39–0.82), so the retained sample contains fewer long tracts than the mixture used to estimate 0.490 in Figure 4. We compare observed and shuffled arrangements on the same retained intervals.

Fourteen of the 15 entries have two alignment directions and one has a single direction. Across the 14, median absolute differences between directions are 0.0064 for reaching at least one W/S neighbour, 0.0021 for reaching both and 0.0012 for the pair-sign product defined below. The maxima are 0.0555, 0.0229 and 0.0188. Both directions measure the same individual, so the differences between them reflect the alignment direction, not a difference between individuals.

Across entries, the median fraction of retained windows with at least one W/S difference is 31.0%, and the median fraction with at least two is 14.7%. The two sequences differ in GC count in 27.3% of retained windows, 72.1% of windows with multiple W/S differences and 70.1% of windows from the long component.

For the fair-swap reference, each W/S difference has an equal and independent chance of carrying S on either chromosome. Positions, genotypes and window boundaries stay fixed. The fraction of windows with unequal GC counts correlates with W/S density just as strongly after this randomisation as before (Spearman *ρ* = 0.946 in both).

For two W/S differences in one window, the sign product is +1 if both S alleles lie on the same chromosome and −1 otherwise. The mean pair-sign product is positive in all 15 entries in two runs using two and eight replicate draws, respectively. The median is 0.024 in both runs (ranges 0.008– 0.169 and 0.008–0.172). In both runs every entry has more multi-W/S windows with all S alleles on one chromosome than its fair-swap reference predicts (first-run medians 0.308 observed and 0.289 fair-swap). The two runs resample the same genomes.

**Figure S20:**
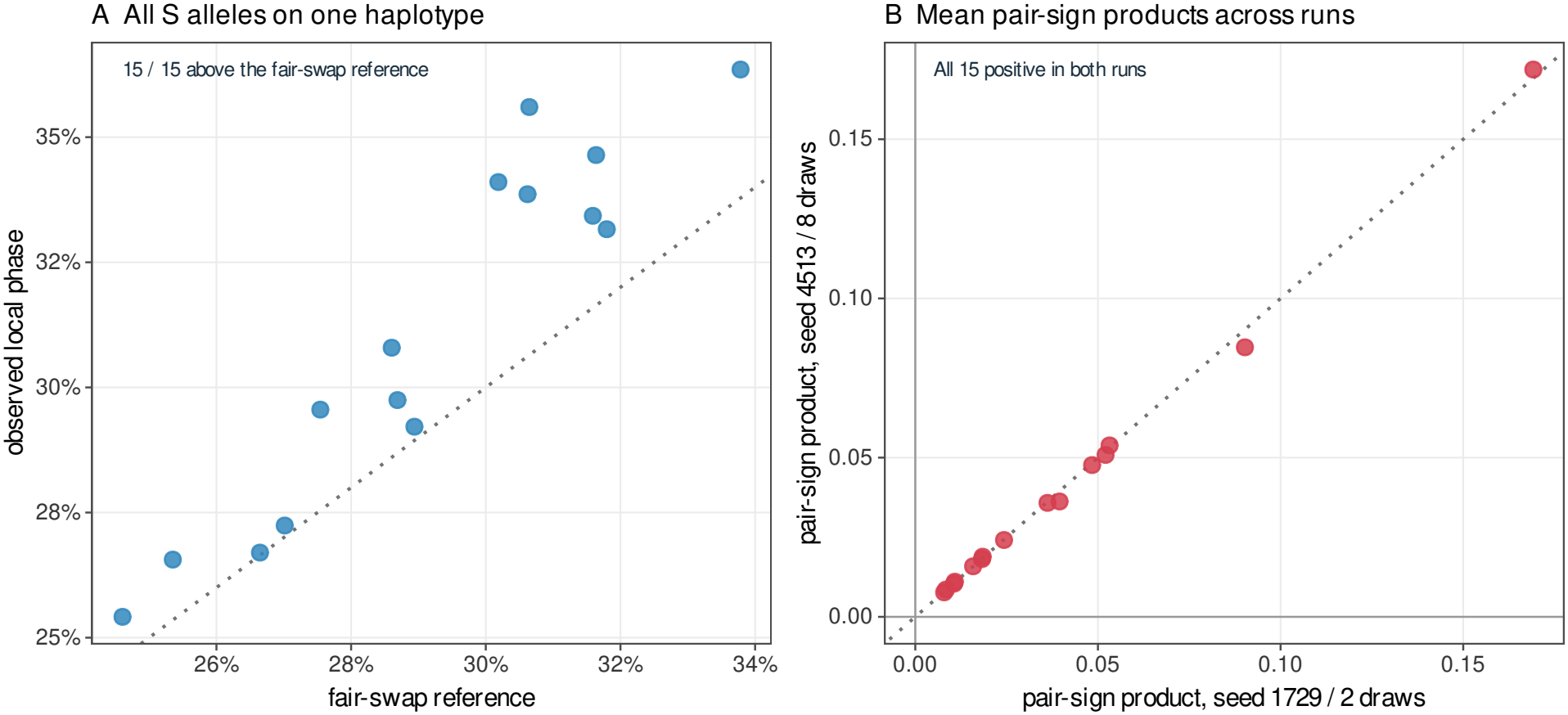
Local phase in 15 maternal/paternal entries, 13 December 2026. *A:* Among windows with multiple W/S differences, how often do all S alleles lie on one chromosome? Points compare observed fractions with the fair-swap prediction. *B:* Mean pair-sign products for two runs with different seeds and replicate counts are positive in every entry. `analysis/phase/README.md` and `results/vgp500/v1/phase_pilot/parents.entries.tsv`.

**Table S4:**
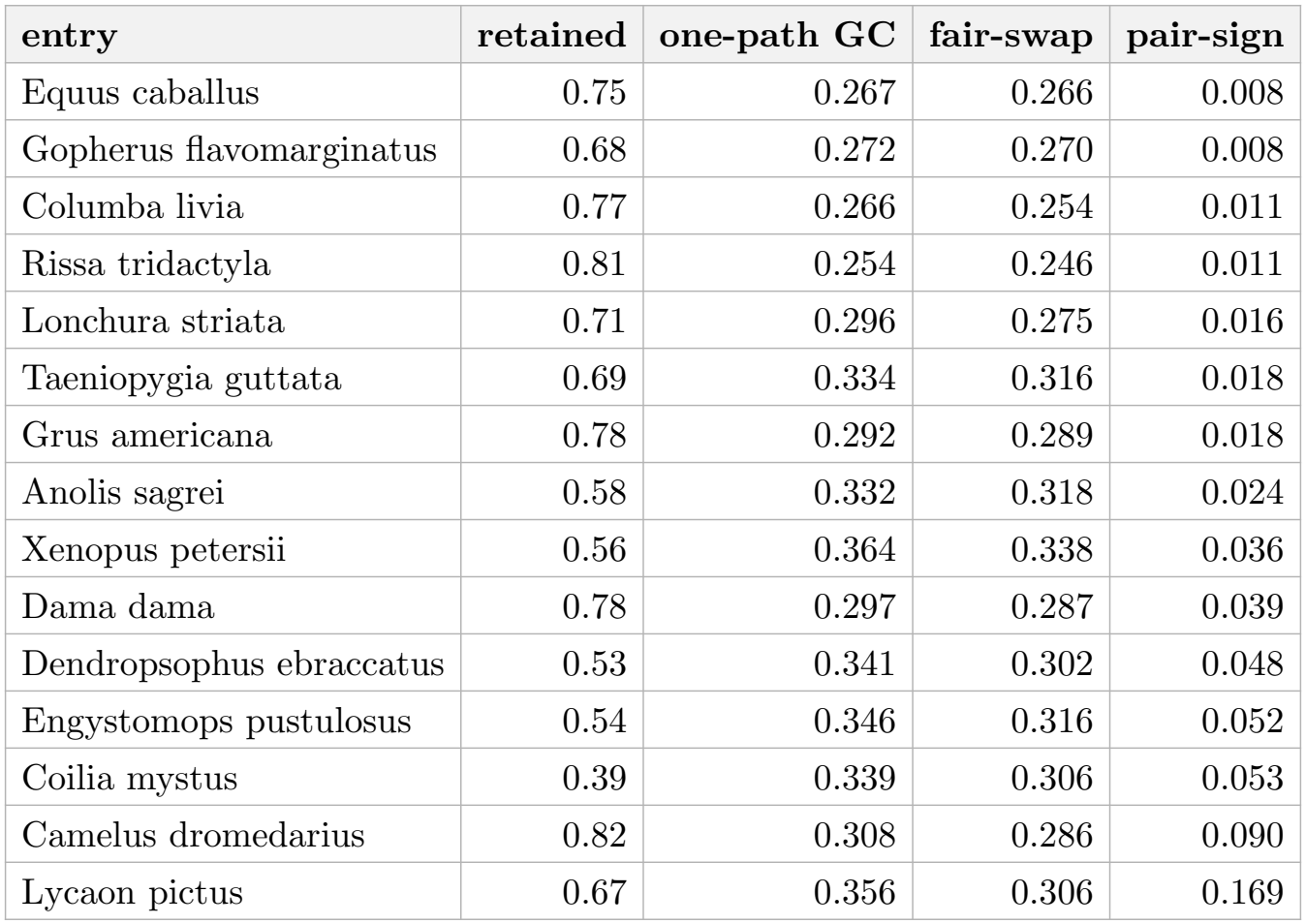
Exploratory local-phase entries, ordered by pair-sign product. One-path GC is the fraction of multi-W/S windows with all GC changes favouring one chromosome; fair-swap is its exact reference. Two directions are present for every entry except *Camelus dromedarius*. Complete raw direction files remain on lab storage; compact pooled outputs and commands are in `analysis/phase/README.md`.

| **entry** | **retained** | **one-path GC** | **fair-swap** | **pair-sign** |
|---|---|---|---|---|
| Equus caballus | 0.75 | 0.267 | 0.266 | 0.008 |
| Gopherus flavomarginatus | 0.68 | 0.272 | 0.270 | 0.008 |
| Columba livia | 0.77 | 0.266 | 0.254 | 0.011 |
| Rissa tridactyla | 0.81 | 0.254 | 0.246 | 0.011 |
| Lonchura striata | 0.71 | 0.296 | 0.275 | 0.016 |
| Taeniopygia guttata | 0.69 | 0.334 | 0.316 | 0.018 |
| Grus americana | 0.78 | 0.292 | 0.289 | 0.018 |
| Anolis sagrei | 0.58 | 0.332 | 0.318 | 0.024 |
| Xenopus petersii | 0.56 | 0.364 | 0.338 | 0.036 |
| Dama dama | 0.78 | 0.297 | 0.287 | 0.039 |
| Dendropsophus ebraccatus | 0.53 | 0.341 | 0.302 | 0.048 |
| Engystomops pustulosus | 0.54 | 0.346 | 0.316 | 0.052 |
| Coilia mystus | 0.39 | 0.339 | 0.306 | 0.053 |
| Camelus dromedarius | 0.82 | 0.308 | 0.286 | 0.090 |
| Lycaon pictus | 0.67 | 0.356 | 0.306 | 0.169 |

#### Directional exposure of individual alleles

At a W/S difference we ask whether the chromosome carrying W has more G or C bases across the tract. At an A/T or C/G difference either homologue can be the reference, so we use the absolute response. The sign response *B* is a difference between probabilities and lies between −1 and 1. The linear response is an expected difference in GC count, in bases. We also average the saturating measure *D*/(1 + |*D*|) over eligible tracts to limit the weight of large differences.

**Figure S21:**
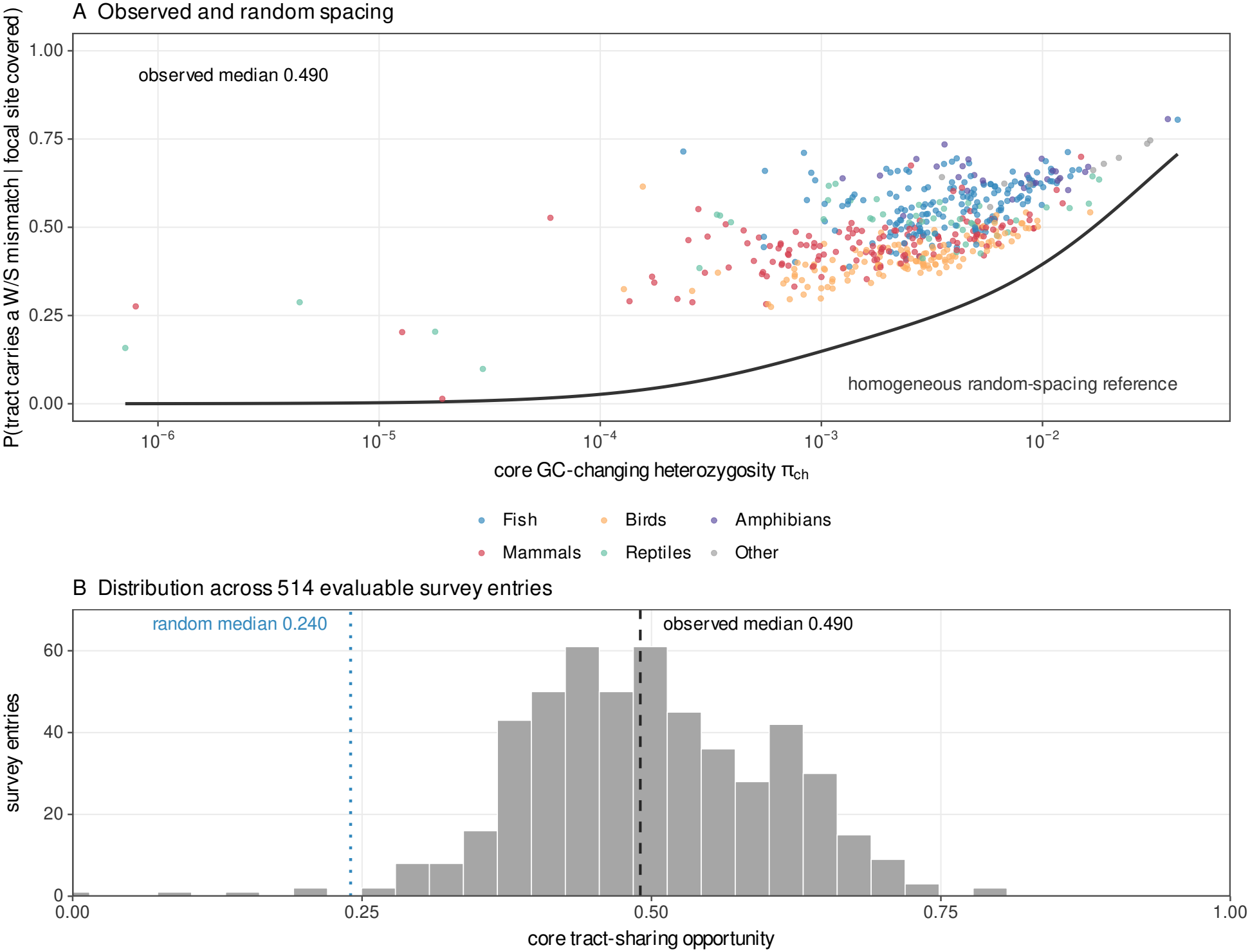
Given a tract covering a GC-conserving difference, what is the probability of reaching at least one W/S difference under the human mixture? *A:* Black shows the prediction under random spacing. *B:* The histogram uses observed spacing, with dashed and dotted lines at the observed and reference medians. Figure S19 compares tract models. Colours follow Figure 4, whose panel B requires a neighbour on both sides. `analysis/fig18_tract_opportunity.R`.

An earlier permutation changed the focal W/S sign along with neighbouring signs. This changed the comparison at the focal site. We fixed its sign and corrected two other errors involving the boundary after a match-only alignment record and normalisation of the W/S histogram. We added tests of the conditional permutation, record boundaries, convergence at fixed sites and alignment direction, then reran the analysis from the original PAFs and masks. Results through commit `82f8a21` predate these corrections (`docs/phase2-review-82f8a21`).

**Table S5:**
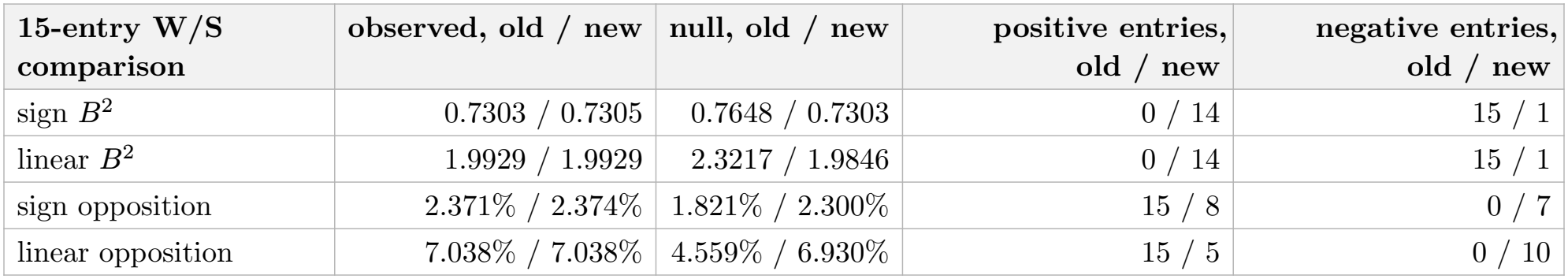
Effect of the conditional-null correction on the 15 maternal/paternal entries, human tract mixture. Old and new observed medians are similar. The corrected null is larger for both opposition rows and slightly smaller for the two mean-square exposure rows. The old apparent depletion of W/S mean-square exposure and apparent enrichment of opposition were artefacts of overwriting the focal sign. Positive/negative counts are entry-level observed-minus-null contrasts before and after correction (`correction_comparison.tsv`).

**Table S6:** Exposure summaries over 125 haplotype-labelled entries, human tract mixture. Sign |*B*| is the mean per-entry absolute signed response. The sign mean square uses independent-draw cross-products. The linear mean square uses deterministic run-local sums. `analysis/phase2/key_metrics.py`; `results/vgp500/v1/phase2_pilot/hap125/phase2_response_summary.tsv`.

| **class/response** | **mean \|*B*\|** | **observed *B*<sup>2</sup>** | **local-null *B*<sup>2</sup>** | **linear *B*<sup>2</sup>** | **local-null linear *B*<sup>2</sup>** |
|---|---|---|---|---|---|
| A/T | 0.220 | 0.100 | 0.100 | 0.847 | 0.828 |
| C/G | 0.227 | 0.102 | 0.102 | 0.842 | 0.829 |
| GC-conserving, combined | 0.222 | 0.100 | 0.100 | 0.846 | 0.834 |
| W/S, W-oriented | 0.837 | 0.748 | 0.747 | 2.069 | 2.014 |

A positive W-oriented response means that the surrounding sequence could favour W under a rule favouring GC-richer tracts. Across 125 entries the median fraction of sites with a positive sign response is 2.30% before shuffling and 2.27% afterwards.

**Table S7:** Fraction of W/S sites with a positive W-oriented response. The sign calculation uses sites with enough fully observed tracts and the linear calculation uses all callable sites. Across entries the ranges are 0.25–7.13% and 2.22–14.40%, respectively. The observed fraction exceeds the shuffled fraction in 51/125 and 44/125 entries, respectively. `phase2_entries.tsv`.

| **response** | **observed median** | **local-null median** |
|---|---|---|
| sign, *B<sub>i</sub>* > 0 | 2.30% | 2.27% |
| linear, *B<sub>i</sub>* > 0 | 7.41% | 7.34% |

The local permutation preserves the number of S alleles on each chromosome within 20 consecutive W/S variants in a 5-Mb block. We restore the focal label by exchange, even when the two exchanged signs are equal. The earlier fair-swap reference randomises each site independently, so regional GC differences can disappear. The correction to the conditional permutation leaves the fair-swap results unchanged.

In the 15-entry subset the W/S mean squared sign response is 0.7305. Local permutations in groups of 5, 20 and 100 W/S sites give 0.7300, 0.7303 and 0.7300. The corresponding fractions opposing the single-site preference are 2.374% observed and 2.320%, 2.300% and 2.320% after permutation. For GC-conserving differences the linear statistic is 0.732 versus 0.731, 0.727 and 0.730.

The linear calculation stops at the boundary of each uninterrupted alignment. To examine that dependence we retained only sites at least 5 or 20 kb from either end in 15 maternal/paternal entries (eight draws per component). Median callable W/S counts fall from 5.34 million to 34,692 and 1,257. Median linear *B*^2^ falls from 0.798 to 0.109 and 0.112 for A/T, from 0.747 to 0.115 and 0.081 for C/G, and from 1.993 to 1.136 and 1.089 for W/S. Increasing the margin selects a small subset of long alignments. The sign and saturating measures use only fully contained tracts, with coverage reported separately (`edge_sensitivity.tsv`).

We resampled 5 Mb blocks 200 times within each assembly pair and alignment direction. Two directions measure the same pair. We call an entry direction-concordant when every available interval excludes zero with the same sign (`phase2_bootstrap.tsv` and `phase2_bootstrap_summary.tsv`).

**Table S8:** Observed minus locally shuffled responses by alignment direction. In the + / - / 0 column, 0 counts intervals containing zero. Concordance requires the same nonzero sign in every available direction. A larger mean square can arise without more positive W-oriented responses. Intervals reflect variation among genomic blocks within an assembly pair.

| **class/response** | **metric** | **entry-direction intervals, + / - / 0** | **direction-concordant entries, + / -** |
|---|---|---|---|
| GC-conserving | \|*B*\| | 35 / 28 / 185 | 10 / 12 |
| GC-conserving | *B*<sup>2</sup> | 38 / 34 / 176 | 12 / 13 |
| GC-conserving | saturated *B*<sup>2</sup> | 57 / 32 / 159 | 18 / 14 |
| GC-conserving | linear *B*<sup>2</sup> | 196 / 1 / 51 | 94 / 0 |
| W/S | \|*B*\| | 164 / 15 / 69 | 77 / 6 |
| W/S | *B*<sup>2</sup> | 174 / 13 / 61 | 83 / 6 |
| W/S | saturated *B*<sup>2</sup> | 180 / 11 / 57 | 85 / 5 |
| W/S | linear *B*<sup>2</sup> | 237 / 1 / 10 | 118 / 0 |
| W/S | sign opposition | 73 / 109 / 66 | 33 / 50 |
| W/S | linear opposition | 63 / 137 / 48 | 26 / 67 |

Do more draws change the result at the same sites? For the 15 maternal/paternal entries we compared the first 16 draws with all 64 using the same eligible sites and tract spans. Under the human tract mixture, all 15 entries retain the direction of the observed-minus-null difference in both W/S mean squared sign response and the fraction opposing the single-site preference. For the latter, the median absolute change is 0.000026 (0.0026 percentage points). The C/G sign-*B*^2^ difference changes sign in two entries. Individual estimates near zero remain sensitive to sampling. At fixed sites the linear response is deterministic and so requires no draws (`phase2_convergence_summary.tsv`).

We summarise each assembly class separately. One pseudohaplotype pair and five of 100 other pairs lack callable phase blocks. The other class includes nine additional assembly pairs for species already represented, giving 91 distinct species entries in that class. Three species occur in two classes, so adding the class counts would count them twice (`class_sensitivity.tsv`).

**Table S9:** Medians by assembly class. Paired values give observed and locally shuffled estimates. We combine A/T and C/G within each species before taking the median of mean |*B*|. Mean |*B*| depends on the number of draws. W/S sign *B*^2^ uses independent draws at sites with enough fully observed tracts. Linear *B*^2^ uses all callable sites. Opposition denotes a positive W-oriented response. “Pseudohap.” abbreviates pseudohaplotype. Component retention, direction inventories and class-specific estimates are in `results/vgp500/v1/phase2_pilot/class_sensitivity.tsv` and the three class directories.

| **assembly class** | **pairs / entries** | **GC mean \|*B*\|** | **W/S sign *B*<sup>2</sup>** | **W/S linear *B*<sup>2</sup>** | **sign opposition** | **linear opposition** |
|---|---|---|---|---|---|---|
| haplotype-labelled | 125 / 125 | 0.222 | 0.748 / 0.747 | 2.069 / 2.014 | 2.30 / 2.27% | 7.41 / 7.34% |
| pseudohap. | 302 / 301 | 0.224 | 0.757 / 0.755 | 2.128 / 2.075 | 2.19 / 2.28% | 7.10 / 7.19% |
| other | 100 / 91 | 0.206 | 0.767 / 0.766 | 2.064 / 2.006 | 1.94 / 1.94% | 6.89 / 6.93% |

**Table S10:** Direction-concordant block-bootstrap opposition contrasts by assembly class. Entries are counted only when every available direction excludes zero in the same direction; positive is observed-minus-null enrichment and negative is depletion. The pseudohaplotype intervals cover 301 pairs; the other-class intervals cover 95 of 100 pairs, with five pairs lacking callable phase blocks (`phase2_bootstrap_summary.tsv` in the class directories).

| **assembly class** | **sign opposition, + / -** | **linear opposition, + / -** |
|---|---|---|
| haplotype-labelled | 33 / 50 | 26 / 67 |
| pseudohap. | 65 / 129 | 43 / 177 |
| other | 18 / 30 | 14 / 49 |

The toad and lanternfish have pseudohaplotype assemblies. In both species, the squared responses exceed the shuffled values, but the fraction of sites predicted to favour W is slightly lower.

In *Spea bombifrons*, observed and shuffled values are 0.676 and 0.672 for sign *B*^2^, and 2.355 and 2.278 for linear *B*^2^. Opposition fractions are 4.05% versus 4.23% and 8.84% versus 9.09%. In *Electrona antarctica* the corresponding values are 0.733 and 0.731, 3.835 and 3.698, 3.17% and 3.27%, and 7.92% and 8.10%. Only 19.8% and 11.9% of W/S sites, respectively, have enough fully observed tracts for the sign calculation.

#### Haplotypic reinforcement of the focal GC allele

A few tracts may favour W even when the average GC count around S exceeds the shuffled expectation. We measure the first pattern by the frequency of reversals and the second by reinforcement. For the linear response, *K*(0) = 1 makes the focal W contribution exactly −1. Removing it and orienting toward the S-bearing homologue gives 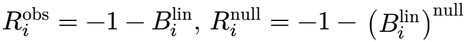. and 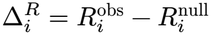 A positive value is excess reinforcement relative to the conditional local null. The same calculation uses the complete-site linear response. We first average 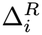 over eligible W/S observations in an entry, then summarise those entry means across each assembly class.

**Table S11:** Under the human tract mixture, positive values mean that the chromosome carrying S has a larger excess of neighbouring G or C bases than expected after shuffling. Units are weighted GC bases per focal site. The interval spans the middle half of entry means. Complete sites have at least two accepted draws for each component with positive weight. `reinforcement_summary.tsv`.

| **Assembly class** | **Sites** | **Positive / n** | **Median** | **IQR** |
|---|---|---|---|---|
| Haplotype-labelled | All | 112 / 125 | 0.00884 | 0.00305–0.01739 |
| Haplotype-labelled | Complete | 113 / 125 | 0.00459 | 0.00225–0.00903 |
| Pseudohaplotype | All | 279 / 301 | 0.01175 | 0.00509–0.01835 |
| Pseudohaplotype | Complete | 261 / 301 | 0.00551 | 0.00278–0.01034 |
| Other | All | 82 / 91 | 0.00972 | 0.00362–0.01632 |
| Other | Complete | 80 / 91 | 0.00459 | 0.00252–0.00823 |

The excess is positive under all four tract-length models in 107/125 haplotype-labelled entries (13/15 maternal/paternal and 94/110 haplotype 1/2), 270/301 pseudohaplotypes and 81/91 other-class entries. The complete-site version is positive under all four models in 100/125, 245/301 and 73/91 entries. Increasing the local permutation block from 20 to 100 W/S variants leaves 14/15 positive in the 15-entry sensitivity (median 0.01053), while reducing to 5 leaves 11/15 positive (median 0.00412). Requiring a 5-kb or 20-kb margin from the alignment boundary leaves 14/15 and 11/15 positive, with medians 0.00372 and 0.00941. These restrictions also change the set of eligible sites.

Across haplotype-labelled, pseudohaplotype and other entries, reinforcement increased with core W/S heterozygosity (Spearman *ρ* = 0.315, 0.226, 0.361) and decreased with the fraction of sampled-tract-complete sites (*ρ* = −0.560, −0.589, −0.618). Restricting the comparison to complete sites reduced the magnitude of the excess. Within assembly classes, the median excess was positive in each recorded taxonomic group with at least two entries. The taxonomic-group tables omit unannotated entries. Shared ancestry, clustered mutation, regional GC structure and assembly errors could all contribute.

To quantify genomic-block uncertainty, we resampled 5-Mb blocks 1,000 times within each pair and direction, weighting by callable W/S counts. We assigned a sign only when the 95% bootstrap percentile intervals excluded zero with that sign in every available direction. Repeated species labels reduce 95 other-class pairs to 91 entry estimates.

Among the 123 haplotype-labelled pairs with both directions, 110 had positive excess on all callable sites (median 0.00901 weighted GC bases per focal site). Intervals were positive in both directions for 99 pairs, negative in both for five and unresolved for 19.

**Table S12:** Genomic-block uncertainty for haplotypic reinforcement under the human tract mixture. Directions list positive, negative and zero-containing intervals, in that order. The final columns count pairs across all available alignment directions. “All sites” uses every callable W/S position; “complete” uses matched complete sites. Intervals quantify within-pair block heterogeneity. They do not estimate variation among populations or uncertainty in transmission (`reinforcement_bootstrap_summary.tsv`).

| **Assembly class** | **Sites** | **Directions** | **Pairs** | **Pos.** | **Neg.** | **Unresolved** |
|---|---|---|---|---|---|---|
| Haplotype-labelled | All | 204 / 13 / 31 | 125 | 101 | 5 | 19 |
| Haplotype-labelled | Complete | 197 / 12 / 39 | 125 | 97 | 5 | 23 |
| Pseudohaplotype | All | 531 / 30 / 40 | 301 | 255 | 11 | 35 |
| Pseudohaplotype | Complete | 482 / 49 / 70 | 301 | 234 | 22 | 45 |
| Other | All | 163 / 14 / 12 | 95 | 79 | 7 | 9 |
| Other | Complete | 153 / 11 / 25 | 95 | 75 | 4 | 16 |

**Figure S22:**
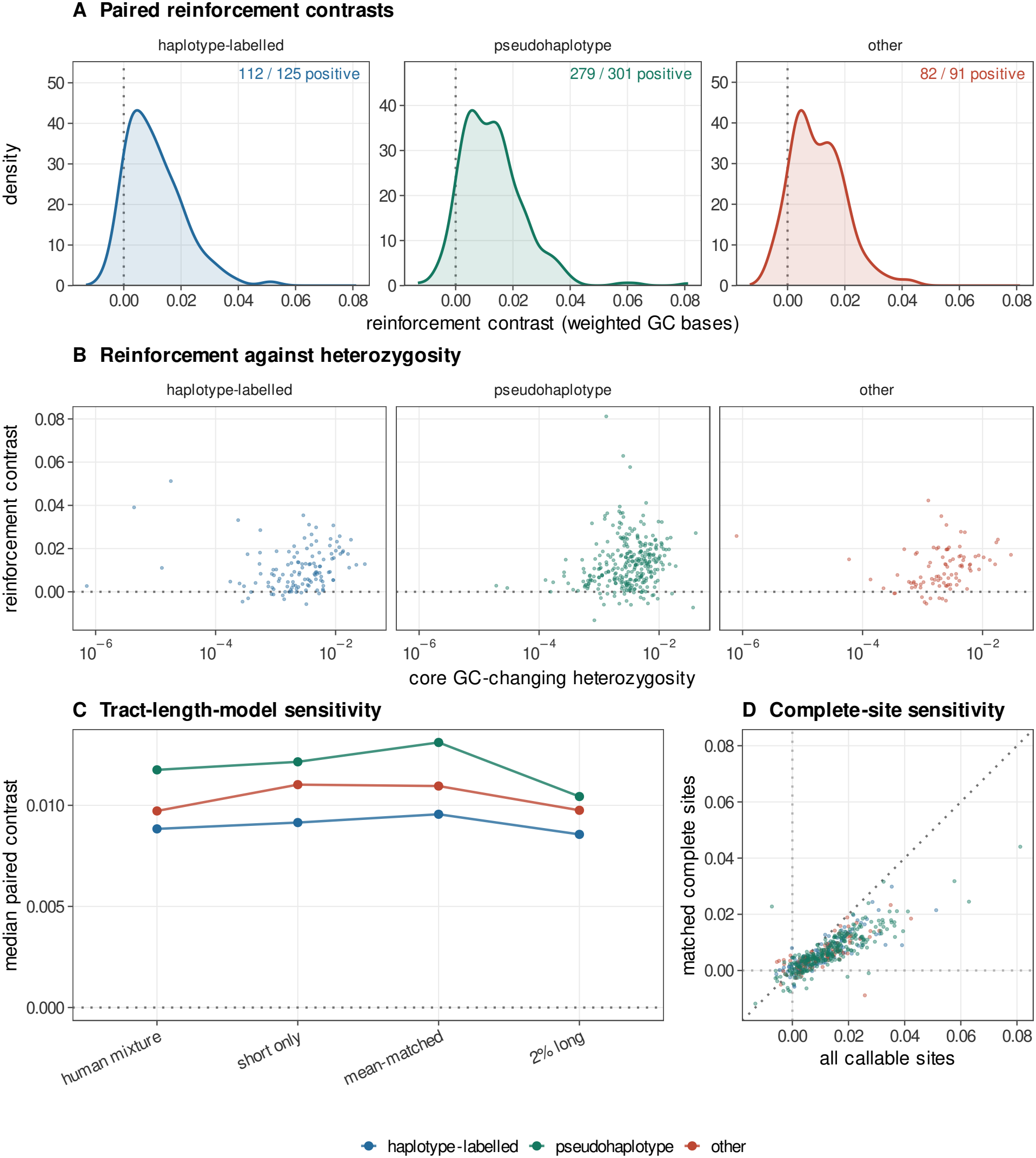
Haplotypic reinforcement by assembly class. *A:* density of paired reinforcement contrasts; labels give positive counts. *B:* contrast against core GC-changing heterozygosity. *C:* median contrast under four tract-length models. *D:* Each point compares all callable sites and sites with enough complete tracts in the same entry. The dotted line marks agreement. Colours match A–C. Positive values indicate that S lies beside more G or C alleles than expected after local shuffling. The calculation uses sequence and phase, without observing inheritance.

#### A test against compiled cross-species data

Do published population estimates distinguish a continuing rise in diversity from a curve that levels off? We fitted both relationships in Buffalo’s (2021) compilation of 172 metazoan taxa (Figure S15).

Buffalo estimated census sizes from body mass and range and compiled diversity estimates from Leffler et al. 2012, Corbett-Detig et al. 2015 and Romiguier et al. 2014.

The log–log power law has slope 0.110 and *R*^2^ = 0.264. A saturating power law with low-census slope 0.16 and fitted asymptote near 0.026 gives *R*^2^ = 0.272. Their AIC values are nearly identical. Relative to the power law, a quadratic adds little (Δ AIC = +1.0), and forcing a unit low-census slope in a simple saturating model fits poorly (Δ AIC = +179).

Among 39 taxa with genetic maps, map length and log diversity have a partial correlation of −0.22 after adjustment for log census size. Total diversity combines the W/S differences subject to direct bias with A/T and C/G differences that could respond through linkage. The separate responses of the two kinds of difference cannot be recovered from the total. See `analysis/extend_buffalo.py` and Buffalo’s compilation.

#### Body mass and heterozygosity

The mass comparison includes 434 entries with positive survey SNV estimates (Figure S2) and 430 with positive core estimates (Figure S23). After the screen and matching to tree tips, 329 vertebrates remain (Table S20). Because mass only indirectly reflects census size, a weak relationship with mass need not mean that diversity has stopped increasing with abundance.

The vertebrate log–log slope of core heterozygosity on mass was −0.1375 (*n* = 329). Omitting *E. coqui*, whose mass carries an inferred correction, gave −0.1374 (*n* = 328). Omitting range-valued mass entries gave −0.1397 (*n* = 317) (`analysis/pgls_census_core.R`).

**Figure S23:**
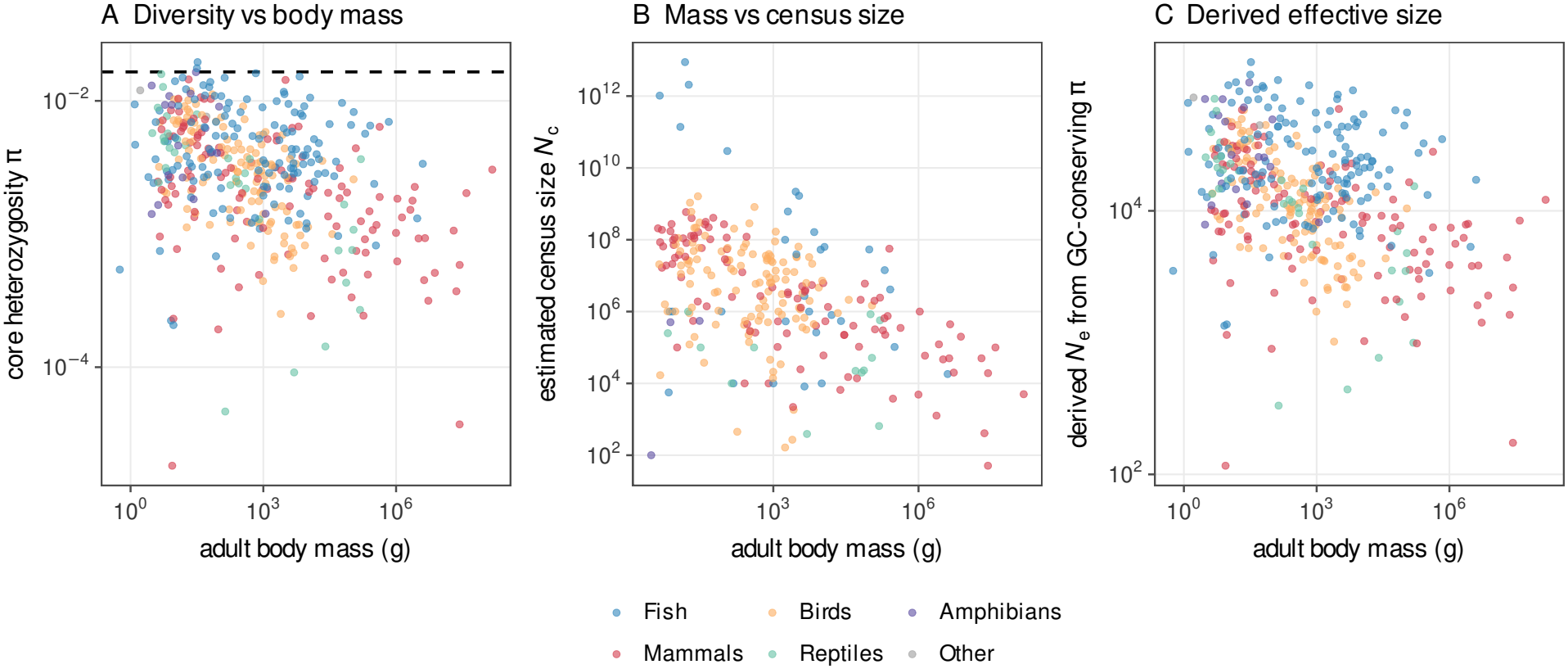
Body mass and estimated diversity. *A:* core heterozygosity with the historical core reference (dashed). *B:* estimated census size. *C:* effective size inferred from GC-conserving diversity. Each panel uses entries with both measurements.

#### Distance from the historical reference

The reference *L* = 0.0165 is the maximum in the screened census sample plus a margin. Zero exceedances in that sample follow by construction. Two of the 354 screened vertebrates with core estimates exceed *L, Coilia mystus* and *Nannobrachium achirus*. Both lack census estimates. Of 515 survey entries, 463 enter the primary survey, 279 have census estimates and 275 have both census estimates and the original core measurements. Of those 275, 192 pass the alignment screen and have species-specific composition controls. Within this set the largest GC-changing contribution is about 0.0127 and the largest GC-conserving contribution about 0.0038. The highest **total** core heterozygosity is about 0.0164, just below the historical reference *L* = 0.0165. Each component has its own maximum, so their sum need not occur in any one individual.

Among the 192 screened census entries, maximum core GC-changing diversity is 0.0112 in fishes, 0.0122 in mammals and 0.0095 in birds. Equating these maxima to the W/S bound at *µ* = 10^−8^ would give *u*δ values of 8.95 × 10^−7^, 8.23 × 10^−7^ and 1.05 × 10^−6^, respectively.

For the ten species with the highest GC-changing diversity in the 192-entry set, the ratio of GC-changing to GC-conserving diversity (the class ratio) is 1.14–1.33 times the ratio predicted from each species’ base composition (median 1.21). This composition-based prediction approximately excludes CpGs. In a separate comparison we subtracted CpG mismatches from GC-changing counts in whole alignments. The resulting class ratios are 10–26% lower than the core ratios. In *Peromyscus* the ratio changes from 5.20 to 3.90. Both the sequence included and the treatment of CpGs differ (`analysis/cap_ratio_null.R`).

For the 192 screened census entries, the distance from the historical reference is *D* = − log_10_(*π*/*L*), where *π* is total core heterozygosity (Figure S24). Median *D* is 0.72, so median heterozygosity is 19% of the reference value. Distance declines with estimated census size (Spearman ρ = −0.430). The lanternfish, *Electrona*, lies about 0.05 log units below *L*. The distance measures proximity to the sample reference regardless of the processes that generated the differences.

**Figure S24:**
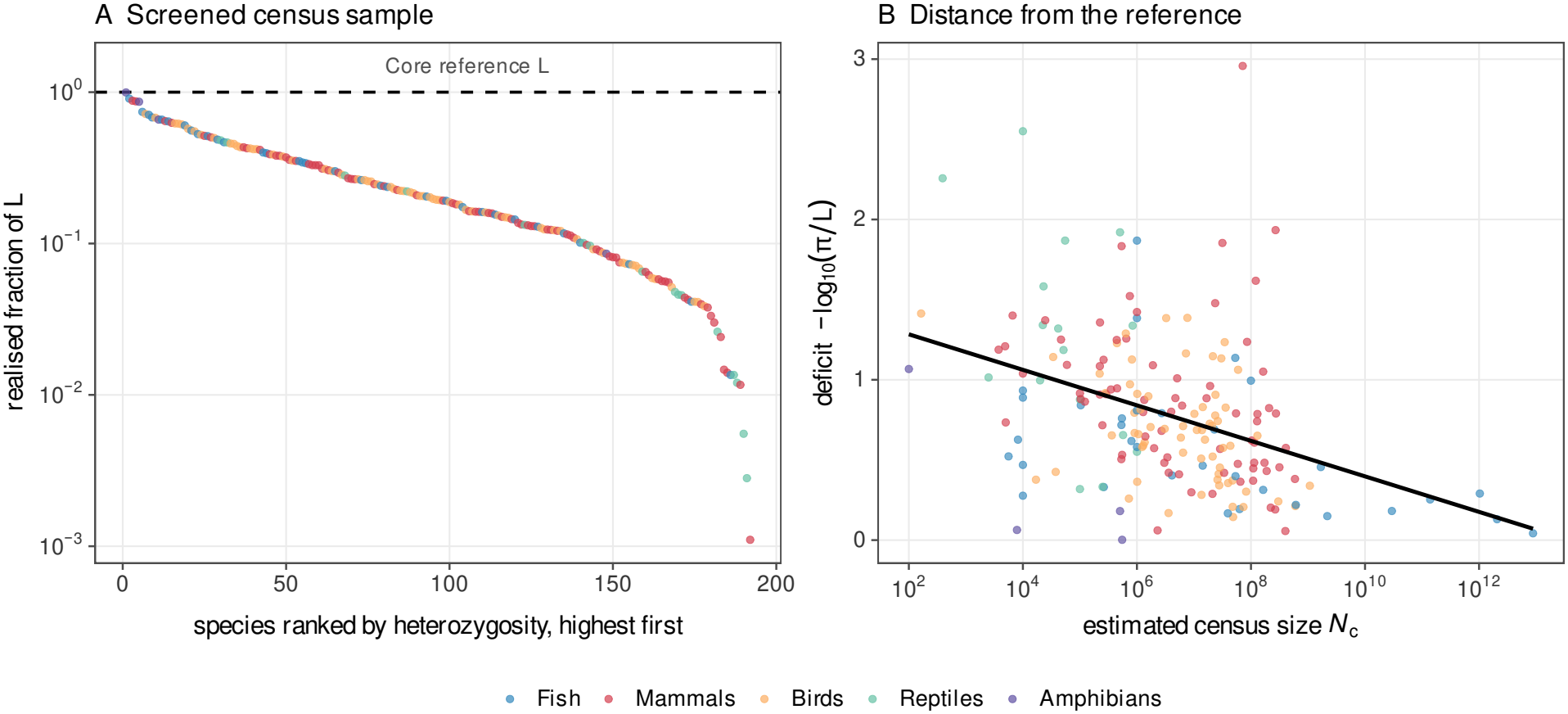
How close are the 192 screened taxa with census estimates to the historical core reference? *A:* Taxa ranked by observed heterozygosity, highest first. Each value is divided by *L*, the screened maximum plus a margin. *B:* Distance − log_10_(*π*/*L*) against census size. The black line is a least-squares fit on log census size.

##### Sequence compartments

We partition the one-to-one alignment into 1-Mb windows. We use the core for the main comparison. The more divergent fringe may contain old polymorphisms. Transversion-rich windows with high divergence (`junk` in the data) can include retained haplotigs or alignments between paralogues. Windows of different origins can have similar divergence.

The chimpanzee core estimate is 0.0013, compared with a published estimate of 0.00176, whereas a second mode in the distribution is near 0.15. The mouse core estimate is approximately 0.008. Across entries, both the fringe fraction and the high-divergence fraction decline with census size (phylogenetic slopes of −0.017 and −0.006 per decade, *p* = 1.2 × 10^−5^ and 0.003). The high-divergence compartment accounts for a median 11% of aligned sequence in flagged entries and 4% in unflagged entries.

**Figure S25:**
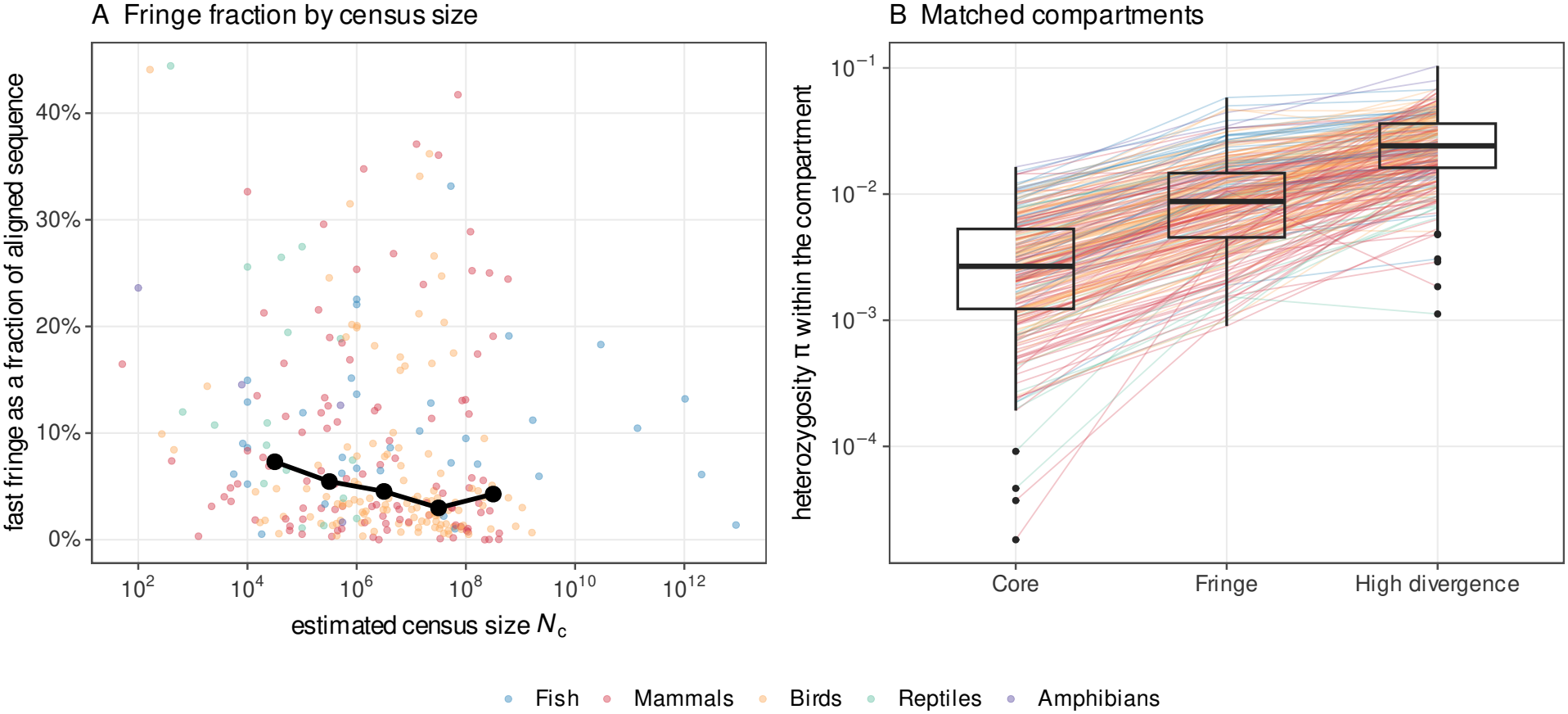
Heterogeneity across alignment compartments. *A:* fringe fraction against census size. Black points show medians for decades with at least 20 entries. *B:* within-entry heterozygosity in each compartment with a positive estimate. Lines connect observations within entries. Boxes summarise distributions on the log scale.

#### Diversity-derived effective size and estimated census size

Census estimates span about 11.24 orders of magnitude, from 5 × 10^1^ to 9 × 10^12^. Effective sizes inferred as *N*_*e*_ = *π*_*co*_/(4*µ*_*co*_) span about 2.91 orders of magnitude (Figure S26). Multiplying every GC-conserving diversity estimate by the same constant leaves its rank correlation with census size (Spearman ρ = 0.456) and ordinary log–log slope (+0.135) unchanged. Only the census estimates supply independent information about abundance.

**Figure S26:**
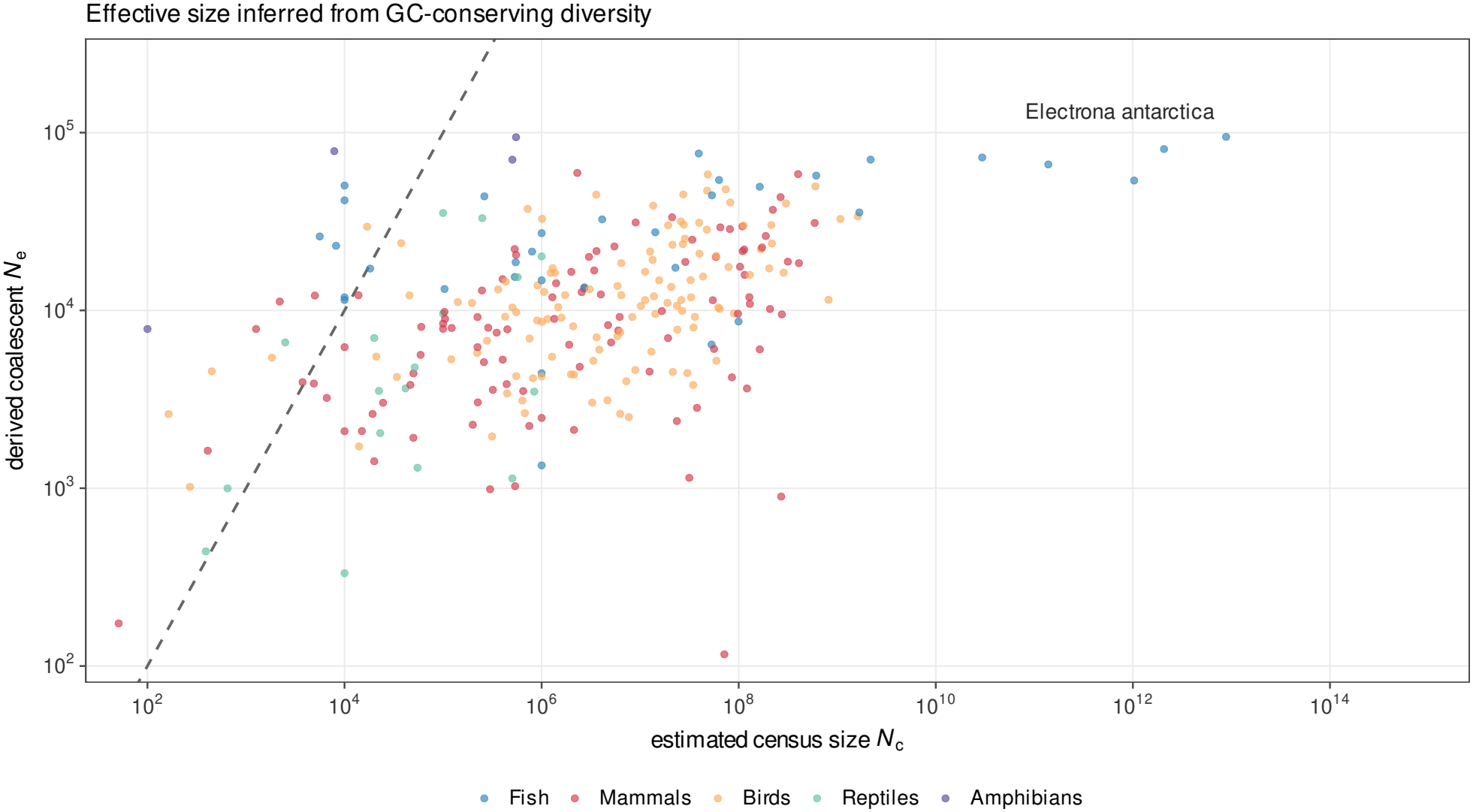
Effective size inferred from GC-conserving diversity, *N*_*e*_ = *π*_*co*_/(4*µ*_*co*_), against estimated census size. The dashed line marks equality. The common rate *µ*_*co*_ = 10^−8^ sets the vertical scale.

#### Pairwise GC asymmetry and relative effective size

When two species differ at a site, comparison with one extant relative cannot tell us which lineage changed. We therefore ask whether the member of a pair with the larger inferred effective size tends to carry more G or C at the sites where the two species differ. We exclude CpGs. The expected direction follows from the increasing strength of biased conversion relative to drift as *N*_*e*_ grows.

We could estimate effective size for 510 species from A/T and C/G (GC-conserving) differences, *π*_gc_ = (*n*_AT_ + *n*_CG_)/*n*_aligned_, with *N*_*e*_ = *π*_gc_/(4*µ*_gc_). The common transversion rate *µ*_gc_ = 10^−8^ cancels in log differences. A single-site GC preference cannot favour either allele in these pairs. Linkage to W/S differences could affect their diversity, so these estimates may themselves reflect biased transmission.

Using one row per pair on the VGP Phase 1 tree, we relate the excess of G or C in the query relative to its partner to the difference in their estimated log effective sizes.

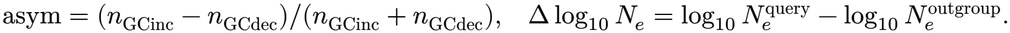

The pooled phylogenetic slope is +0.0543 per decade of difference in *N*_*e*_ (*p* = 3.65 × 10^−9^, 325 contrasts from 326 pairs). Retaining both orientations (two rows for each reciprocal pair), with errors clustered by pair, gives +0.036 (*p* = 0.0018). Mean Δ log_10_ *N*_*e*_ is 0.000 for reciprocal rows and +0.046 for non-reciprocal (single-orientation) rows.

Only fishes have slopes distinguishable from zero in both analyses (+0.0745, *p* = 0.002 and +0.050, *p* = 0.044). In birds only the phylogenetic slope is distinguishable from zero (+0.0498, *p* = 0.001), and in mammals only the clustered slope is (+0.036, *p* = 0.022). These exploratory comparisons also depend on alignment choice. The divergence counts predate the alignment correction used for the core analysis.

**Figure S27:**
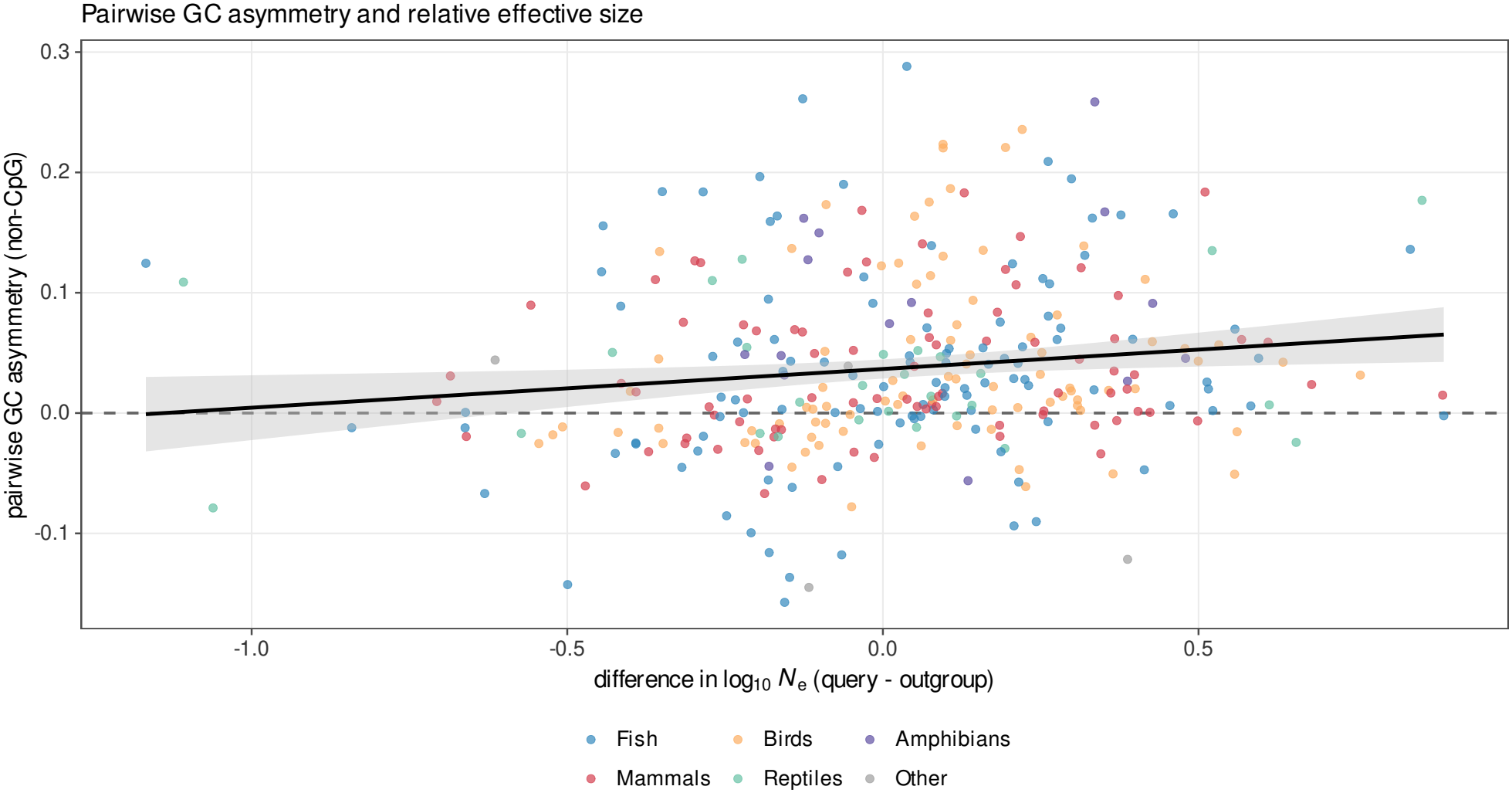
Pairwise GC asymmetry against the difference in log_10_ *N*_*e*_ between the paired species for 326 eligible pairs. The dashed line marks zero. The solid line and shaded 95% band describe ordinary regression on the plotted points. The phylogenetic slope reported in the text uses 325 independent contrasts.

A contamination calculation (`analysis/contamination_check.R`) estimates a median polymorphism contribution of 4% of observed asymmetry (maximum 6.7%) under its assumptions. Directly masking polymorphic sites would provide a stronger check.

#### Within-genome recombination gradients

Do regions with more recombination carry more variation within the same chromosome? We matched recombination maps to assemblies for three species. We used population LDhelmet maps for zebra finch (*Taeniopygia guttata*, Singhal et al. 2015), a dense linkage map for three-spined stickleback (*Gasterosteus aculeatus*, Kivikoski et al. 2022) and pedigree maps for chicken (*Gallus gallus*, Elferink et al. 2010). We used whole-genome alignments to match map and assembly coordinates. The stickleback map already used the assembly of Peichel et al. 2017.

A 3 Mb window contains about 1–3 Mb of one-to-one alignment. Smaller windows contain fewer informative sites, while larger windows leave few observations per chromosome in small genomes. After excluding CpG-rich windows we compared recombination with GC-changing and GC-conserving diversity, *π*_ch_ and *π*_co_, and their ratio on the corrected SweepGA alignments. We first pooled windows, then centred values within chromosomes and finally adjusted the centred values for GC content (`analysis_recomb/swdef/ and analysis/f6b_within_genome_triad.R`).

In the zebra finch, within-chromosome correlations with recombination after GC adjustment were +0.3022 for GC-changing and +0.3029 for GC-conserving diversity (*p* = 2.3 × 10^−7^ and 1.3 × 10^−7^). Both classes also showed positive pooled correlations in chicken (+0.34 and +0.28), which weakened within chromosomes (+0.12 and +0.05). In stickleback, within-chromosome evidence was weak (+0.21, *p* = 0.06 for GC-changing diversity). These patterns are compatible with relief of linked selection.

In the finch, the pooled correlation between recombination and the class ratio changes from −0.20 to +0.002 after adjustment for GC content (*p* = 0.97 for the adjusted value). Within chromosomes, the adjusted correlations are −0.229 with 3 Mb windows (*p* = 4.3 × 10^−4^) and −0.360 with 6 Mb windows (*p* = 1.3 × 10^−4^). At 6 Mb the association is weak in stickleback (−0.123, *p* = 0.48) and chicken (+0.043, *p* = 0.66). These correlations do not identify which alleles were transmitted.

#### Reference observations in yeast and insects

Figure S16 compares diversity measures across lineages. In 21 triploid yeast isolates from a 235-haplotype panel, pairwise alignments within individuals gave heterozygosity from 2 × 10^−4^ to 3.2 × 10^−3^ (median 1.4 × 10^−3^). A single *Anopheles coluzzii* primary/alternate pair gave 0.0128, compared with a published population estimate of 0.017. Published dipteran estimates range from 0.001 to 0.033. Differences in sampling, ploidy and genomic compartment limit these comparisons. Assigning a lineage to a conversion regime would also require comparable estimates of coverage, conditional bias and mutation per generation.

#### What else could explain the association with census size?

We measure heterozygosity within an individual and compare it across taxa. Several processes could make both components of heterozygosity rise slowly with abundance.

- **Weak genetic draft**. Even sparse selective sweeps can make heterozygosity rise more slowly than population size (Achaz & Schertzer 2023).
- **Reproductive skew and population structure**. When a few individuals leave most of the offspring, *N*_*e*_ may be much smaller than *N*_*c*_. Subdivision can also affect the time to common ancestry for both classes of variant.
- **Census uncertainty**. We varied the toad estimate and repeated the fit without the toad and lanternfish (Table S15). This leaves uncertainty in the other census estimates unmodelled.
- **Alignment and sampling**. The divergence counts use earlier alignments. Figure S8 shows the association of retained coverage with whole-alignment heterozygosity. If divergent sequence is preferentially lost, we may underestimate diversity in the most variable genomes. Inbreeding and population structure can also change the relationship between one individual’s heterozygosity and population diversity.
- **Alignment quality**. We chose density and spectrum cut-offs for each species in 1 Mb windows. The results are similar with 100 kb windows. Both collapsed haplotigs and old polymorphisms maintained by balancing selection can give unusual spectra. Local k-mer coverage could help distinguish these explanations.
- **CpG sites**. Polymorphism counts include CpG transitions, whereas divergence asymmetry excludes CpGs and the composition nulls use CpG-excluded approximations. This affects comparisons of the fitted GC-changing upper scale (the asymptote) with the calculated bound.
- **Effective coverage**. With *µ* = 10^−8^ the upper GC-changing reference implies *uδ* ≈ 7.9 × 10^−7^, about 1.78-fold below the central *uδ* of 1.40 × 10^−6^. The corresponding heterozygosity scale of 0.0127 falls inside the wider sensitivity range [0.004, 0.018]. The central coverage and bias estimates put the predicted W/S transition near *N*_*e*_ = 1.8 × 10^5^. Some species with high GC-changing diversity have much lower estimates of effective size based on GC-conserving diversity. Undetected conversions would increase *u* and lower the predicted bound, widening the gap between the central value and the maximum.
- **Mutation spectrum**. The ratio of GC-changing to GC-conserving differences in mammals rises with census size (+0.014 per decade). A direct GC bias predicts the opposite direction. One possible explanation is that the spectrum of new mutations changes with effective size as repair evolves under the drift-barrier hypothesis. The survey measures standing variation.
- **Pairwise divergence**. Across 326 species pairs, GC asymmetry rises with the difference in estimated log effective size (325 phylogenetic contrasts, slope +0.054, *p* = 3.65 × 10^−9^). Clustering errors by pair gives +0.036 (*p* = 0.0018). Only fishes have slopes distinguishable from zero under both analyses. Each observation compares two species and cannot assign a change to either lineage alone.

Of 618,192 single-base de novo substitutions in the Icelandic release, 520,763 (84.24%) changed GC class. Excluding the CpG-to-TpG category gave 407,157 of 504,586 (80.69%). These human mutation fractions illustrate the sensitivity to sequence context. The expected fraction of standing diversity also depends on population history and on which sites are compared.

#### How do human conversion rates compare with the survey?

Halldorsson et al. (2016) report 7.0 SNP noncrossover conversions per megabase per generation from 3,176 converted SNP markers (marker observations, not tracts), equivalent to 7.0 × 10^−6^ per base per generation. Narasimhan et al. (2017) estimate 8.75 × 10^−6^ from autozygous segments in the exomes of 3,222 individuals. The two studies identify events differently and use different denominators.

The G or C allele is transmitted in 67.6–68% of converted SNP markers (Williams et al. 2015, 95% CI 58–78%, and Halldorsson et al. 2016); a tract can contribute more than one converted marker. Subtracting one half gives the marker-level excess *δ* = 0.176–0.18; their product is the per-marker excess used below. A tract-event coverage and event-level bias would require event counts and marker weights. The midpoints of the coverage and bias ranges give *uδ* ≈ 7.875 × 10^−6^ × 0.178 ≈ 1.40 × 10^−6^. At the reference mutation rate *µ*_*S*→*W*_ = 10^−8^, the resulting bound on expected W/S heterozygosity is

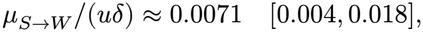

The bracket gives a sensitivity range. It combines *u* = 7.0–8.75 × 10^−6^ and *δ* = 0.08–0.28 from the 58– 78% transmission confidence interval at the same reference mutation rate. Using only the point estimates gives 0.00635–0.00812. With a GC-to-AT mutation rate of approximately 0.6 times 1.2– 1.45 × 10^−8^ per site per generation, the central coverage and bias estimates instead give a bound of 0.51–0.62%. The pre-declared scenario range [0.0007, 0.27] is a separate sensitivity test.

The measured GC-changing component and the predicted W/S bound can be compared directly. To relate that bound to **total** diversity we would need to know the GC-changing share of diversity. At the median share for species with census estimates (*f*_*ch*_ = 0.835), the central value would correspond to total diversity of 0.0071/0.835 ≈ 0.0085. The wider range would become [0.0048, 0.0216], which includes the historical reference *L* = 0.0165. This rescaling assumes a fixed share for illustration.

The primary survey (463 entries) has median single-nucleotide heterozygosity 0.00494 (`pi_snv` in `analysis_dataset_primary_swdef.tsv`). For the aligned core, median heterozygosity is 0.00449 among the 109 taxa with *N*_*c*_ ≥ 10^7^ and 0.00527 among the 82 of those that pass screening (`pi_total` in `figure_data_species.tsv`). All three medians fall below the rescaled central value, but none describes how much variation the most diverse species harbour.

The largest screened GC-changing component (0.0127) falls within the wider W/S range. Equating that maximum to the bound would give 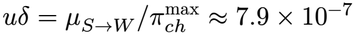 . The central human *uδ* estimate is about 1.78 times as large. Unobserved conversions would increase the true coverage *u* and lower the predicted bound still further.

How much of this discrepancy could arise from estimating diversity in one individual? In the 19-species comparison with published population estimates, the median survey-to-published ratio is 1.37. For the 16 wild comparisons, the median is 1.33, with 10 of 16 ratios between 0.7 and 1.5. Dividing the maximum by 1.33 would give 0.0127/1.33 ≈ 0.0096, about 1.35 times the central value. We lack published population estimates for the species with the highest diversity, so we do not apply this adjustment.

Other uncertainties include the mutation rate, variation in *u* and *δ* among species (Clessin et al. 2025) and processes affecting both components. The 10–26% change in class ratios described above compares core estimates with a whole-alignment approximation that subtracts CpG mismatches. Estimates of conversion coverage could come from comparing local heterozygosity with detected tract rates in UK Biobank or from multi-individual inference using identity by descent (Browning & Browning 2025).

The central parameters give 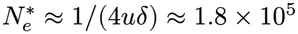. Using 0.0127 in place of the predicted bound gives 0.0127/(4*µ*) ≈ 3.2 × 10^5^. *Mantella* illustrates the uncertainty. Its effective size inferred from GC-conserving diversity is about 8 × 10^4^, four times smaller than the latter estimate, yet it has high GC-changing diversity. This GC-conserving proxy may underestimate its effective size, or a process affecting both components may contribute to the pattern.

(Lean formalisations: `ObservableFraction.lean, Bounds.lean.`)

#### Diversity at GC-changing and GC-conserving sites

For each taxon we divide A/T and C/G differences by all aligned core sites to measure GC-conserving diversity. The remaining single-base differences divided by the same denominator give GC-changing diversity. We fitted separate log–log regressions for each percentile of each component and their sum across 256 taxa with *N*_*c*_ ≥ 10^4^ (Table S21).

At *N*_*c*_ ≥ 10^7^ (109 entries) the 99th-percentile slopes are 0.095 (total), 0.115 (GC-changing) and 0.036 (GC-conserving). In the full *N*_*c*_ ≥ 10^4^ sample, the GC-conserving 99th-percentile slope was 0.0176 after screening (181 entries). For 255 matched entries it was 0.0178 on the primary core definition and 0.0165 on the alternate one. The leave-one-out range for the 256 primary entries was 0.0090–0.0306.

These regressions omit phylogenetic covariance and are sensitive to the census range and to single entries. See `analysis/edge_sensitivity.py` and its `component_slopes.tsv` and `component_conserving_loo.tsv` outputs.

A bound on GC-changing diversity would imply a bound on total heterozygosity if the GC-changing share *f* = *π*_*ch*_/*π*_total_ always exceeded some *f*_0_ > 0. In the 18 taxa with total core heterozygosity of at least 1%, the median share is 0.799 (range 0.728–0.858). Dividing the fitted GC-changing asymptote of 1.2176% by 0.799 gives 1.524%, close to the total fit of 1.4973%. Both fits use the same genomes and a sample median cannot establish a lower bound on the share.

*Spea* and *Electrona*, selected for high total diversity, also have the two largest GC-conserving components among the 275 census taxa (0.3768% and 0.3788% on the primary alignment, 0.3834% and 0.3610% on the alternate alignment).

#### Upper-quantile fit details

The single-site interpolation 4*N*_*e*_*µ*/(1 + 4*N*_*e*_*uδ*) approaches *µ*/(*uδ*) for large effective populations. The fit to total core heterozygosity in Figure 1 uses the same shape with estimated census size on the horizontal axis. It includes GC-conserving differences, to which the single-site bound does not apply. We set *µ* = 10^−8^ throughout.

For total core heterozygosity (Figure 1) each entry receives weight proportional to log_10_ *N*_*c*_. The effective sample size under these weights is 257 of 275. The fitted total-core asymptote is *A* = 0.01497 (1.497%), about 9% below the historical reference *L* = 0.0165. At the median percentile the same functional form gives *A* = 0.0037 (Table S1).

Fitting the same curve to the GC-changing component gives an asymptote of 0.0122, equivalent to *uδ* = 8.2 × 10^−7^ (Methods, Figure S18 and Figure 3). Dividing 0.0122 by the median GC-changing share of 0.835 gives 0.0146, close to the separately fitted total of 0.01497. Both numbers use the same genomes and the share varies. Agreement cannot establish a limit on total heterozygosity.

The GC-changing fit and observed maximum are about 1.7–1.8 times the central single-site calculation (0.0071). Both lie within the wider sensitivity interval of 0.004–0.018. The largest screened observation, the one-sided fit at high census sizes and the quantile fit give *uδ* values of 7.9, 8.2 and 8.2 times 10^−7^, respectively. All three use overlapping observations.

#### Census-axis substitution details

For this check we set *N*_*e*_ = *N*_*c*_ and ask whether a single W/S (GC-changing) curve can lie above every observation. Even the neutral line 4*N*_*c*_*µ* falls below the GC-changing component in 33 species (20 screened). Any positive *uδ* lowers the curve further. Current abundance can be a poor guide to the time to common ancestry, particularly after changes in abundance or in structured populations. Highly variable reproductive success can also make effective size much smaller than census size in very abundant species.

For the 109 taxa with *N*_*c*_ ≥ 10^7^ and the 82 screened taxa in this group, *Peromyscus maniculatus* sets the largest compatible value *uδ* = 8.23 × 10^−7^. The fitted asymptote of 0.01215 is 1.71 times the central value of 0.0071. The GC-changing share differs even between *Electrona* (0.747) and *Peromyscus* (0.839). Therefore dividing the fitted value by one common fraction cannot bound each species’ total heterozygosity. The historical reference *L* = 0.0165 is the screened maximum plus a margin.

When both *µ* and *uδ* are free, the fitted values are hundreds of times the molecular estimates. Similar fits can arise from very different assumptions about the rates (Methods and Figure S12–Figure S13).

#### How do individual and population estimates compare?

The survey includes 527 assembly pairs with 515 labels (503 named vertebrates, 11 named non-vertebrates and one unclassified entry). For 523 pairs the exact one-to-one filter gave estimates in both directions. The median relative difference was 2.92% (Figure S7) and median target coverage was 69.7%. By contrast, the core census analysis used the separate SweepGA alignment set.

Screening removed one comparison unsuitable for estimating heterozygosity and set aside 52 named labels because of possible segmental duplication, uncertain specimen identity in divergent pairs or disagreement between alignment directions. Of 463 primary rows, 462 have names and one is unclassified. Five named entries are non-vertebrates (four ascidiaceans and one asteroid). Six other non-vertebrates are in the set-aside sample. The original taxon assignments are retained. Divergent haplotigs can pass this screen, so we also compare sequence compartments.

For 19 species with published population estimates the median ratio of survey to published diversity is 1.37. In the 16 wild comparisons the median is 1.33 and 10 ratios are between 0.7 and 1.5. The three captive or domestic comparisons give 2.30 in zebra finch, 1.97 in zebrafish and 1.11 in chicken. A wild-caught individual may be compared with a laboratory or bottlenecked population. Given this roughly twofold uncertainty we report the observed values without adjustment.

#### Mixed-estimator and core estimates of diversity

The earlier mixed survey estimator gives a phylogenetically adjusted log–log slope of +0.097 for diversity against census size (*p* = 3.2 × 10^−16^, *n* = 275); it uses core values for flagged entries, whole-alignment values for other entries with compartments, and retained earlier estimates for four. The corresponding core analysis on the 192 screened taxa gives +0.130 (Table S20). The two analyses use different sample sizes, estimators and site sets. In the earlier analysis the slopes are +0.094 in birds, +0.108 in mammals and +0.085 in ray-finned fishes (*n* = 31). In that analysis, diversity declines with body mass in the pooled sample (−0.046, *p* = 4 × 10^−9^) and in fishes (−0.066).

Using dated class trees (Upham et al. 2019, McTavish et al. 2025, Rabosky et al. 2018) and screened survey values gives positive census slopes in birds (+0.095, *p* = 2 × 10^−10^), mammals (+0.060, *p* = 0.029) and fishes (+0.082, *p* = 1.1 × 10^−4^, *n* = 30). All of these slopes are below one, the value expected if effective size were proportional to census size and the low-diversity approximation held with a common mutation rate.

In the core analysis, 23 of 275 taxa (8.4%, or 10.4% by weight) exceed the central W/S value of 0.0071. The largest GC-changing component, 0.012659 in *Spea bombifrons*, is about 1.78 times this value. Only *Spea* exceeds the 0.012155 asymptote obtained by requiring the curve to cover all observations at *N*_*c*_ ≥ 10^7^. Both values fall within the wider sensitivity interval of 0.004–0.018 (Figure S18).

#### Differences among vertebrate groups

The ratio of GC-changing to GC-conserving diversity rises with census size in mammals (+0.014 per decade, *p* = 0.035), falls in fishes (−0.007, *p* = 0.039) and shows no clear trend in birds (*p* = 0.31). A direct GC preference predicts a decrease with census size. Changes in the mutation spectrum as repair evolves could contribute to the mammalian pattern. The estimated slopes of GC asymmetry in substitutions are positive in all three groups.

Across 89 species spanning eleven orders of magnitude in census size, genome-wide GC content ranges from 0.386 to 0.457. The pooled phylogenetic slope of GC content against census size is +0.0008 (*p* = 0.075) and the mammalian slope is +0.0009 (*p* = 0.033). We detect no association in birds. These estimates offer little evidence that shifts in overall GC content account for the differences among groups.

#### Alignment-set sensitivity of the upper-quantile fits

We held the set of 274 species with census estimates and both alignments (legacy and current PAFs) fixed. For each alignment set, we classified windows and refitted the curve to the resulting core estimates. The current PAFs also supply the masks for the tract analysis (`analysis/alignment_sensitivity.R`).

**Table S13:** Alignment-set sensitivity of the upper-quantile fits on the 274 shared census-bearing species. The total asymptote moves by 1.1% relative and the W/S asymptote by 3.2%; the maximum observed total value (in both sets, *Spea bombifrons*) moves above the historical reference *L* = 0.0165. The W/S fit on all 275 legacy species, without the common-species restriction, is 0.012176 (`ceiling_quantile_fit.tsv`). `analysis/alignment_sensitivity.R; results/vgp500/v1/swdef_audit/alignment_sensitivity.tsv`.

| **quantity** | **legacy alignments** | **current PAFs** |
|---|---|---|
| species | 274 | 274 |
| total-*π* asymptote | 0.014966 | 0.014804 |
| W/S asymptote | 0.012155 | 0.012541 |
| highest total *π* | 0.016427 | 0.016895 |
| highest W/S *π* | 0.012659 | 0.013061 |

#### Sensitivity of the estimated slopes

Each of the percentile columns below reports how one percentile of total core heterozygosity changes with census size. We fitted separate log–log regressions with equal weights, free slopes and no phylogenetic correction. We use *N*_*c*_ ≥ 10^4^ except in the last row (*N*_*c*_ ≥ 10^7^). Omitting either *Spea bombifrons* or *Tachyglossus aculeatus* changes the 99th-percentile slope from 0.0033 to 0.0429. The high-census sample contains too few species to estimate that percentile precisely.

**Table S14:** Equal-weight conditional-quantile slopes of log10 core *π* on log10 census size. The 99th-percentile leave-one-out range is 0.0018–0.0429. `analysis/edge_sensitivity.py`; `results/vgp500/v1/swdef_audit/edge_sensitivity/quantile_slopes.tsv`.

| **sample** | **n** | **median** | **q90** | **q95** | **q97.5** | **q99** |
|---|---|---|---|---|---|---|
| all | 256 | 0.117 | 0.054 | 0.039 | 0.031 | 0.003 |
| screened | 181 | 0.122 | 0.044 | 0.029 | 0.019 | 0.003 |
| matched, legacy | 255 | 0.115 | 0.054 | 0.039 | 0.031 | 0.003 |
| matched, current | 255 | 0.111 | 0.058 | 0.042 | 0.026 | 0.009 |
| *N<sub>c</sub>* ≥ 10<sup>7</sup> | 109 | 0.104 | 0.042 | 0.035 | 0.023 | 0.095 |

Two assemblies labelled *Canis lupus* share a census estimate but have different full labels and tree tips. We keep named subspecies separate and omit only one full label at a time.

For *Spea* (the toad) we use the midpoint (550,000) of NatureServe’s 100,000–1,000,000 category. The NatureServe account allows totals above one million. For *Electrona* (the lanternfish) we use a Southern Ocean model estimate of 8.83 trillion (95% CI 6.46–12.32 trillion, Yang et al. 2026, Table 2). We varied the toad estimate and repeated the analysis without either species.

**Table S15:** Varying the toad census estimate or omitting the toad and lanternfish. *A* is the fitted asymptote of total core heterozygosity and q99 is the freely fitted log–log slope at *N*_*c*_ ≥ 10^4^. One million is a scenario, not a population cap. `analysis/edge_sensitivity.py` and `edge_sensitivity/flagship_census_sensitivity.tsv`.

| **scenario** | **Spea *N<sub>c</sub>*** | ***n* for *A*** | ***n* for q99** | **asymptote *A*** | **q99 slope** |
|---|---|---|---|---|---|
| category low | 100,000 | 275 | 256 | 0.01497 | 0.0033 |
| reported midpoint | 550,000 | 275 | 256 | 0.01497 | 0.0033 |
| category high | 1,000,000 | 275 | 256 | 0.01497 | 0.0429 |
| toad and fish omitted | — | 273 | 254 | 0.01450 | 0.0429 |

Omitting one taxon at a time gives fitted asymptotes from 0.014496 to 0.014966. Removing *Electrona* alone or both of these taxa gives 0.014496. Removing *Spea* alone leaves the asymptote unchanged. The freely fitted 99th-percentile slope ranges from 0.0018 to 0.0429 and reaches 0.0429 when the toad estimate is one million. These ranges reflect the omissions tested. They exclude uncertainty in the lanternfish model and in the other census estimates.

A binned check groups entries into half-decade bins of census size, keeps bins with at least four entries, and fits log10 *π* on log10 census size across the bins. On the survey SNV estimates there are 14 eligible bins (270 entries). Of these entries, 81 use core values, 185 use whole-alignment values and four retain original estimates. The slopes are 0.0655 for the 90th percentile and 0.0391 for the maximum. On screened core values strictly above 10^4^ there are ten eligible bins (167 entries), giving 0.0871 and 0.0094, respectively. Both the sample and the diversity measure change between comparisons.

The proxy *N*_*e,co*_ = *π*_*co*_/(4µ_*co*_) increases fivefold when µ_*co*_ drops from 10^−8^ to 2 × 10^−9^. At the first rate no screened species reaches either predicted transition in W/S heterozygosity (1.78 × 10^5^ at the human *uδ*, 3.05 × 10^5^ at the W/S fit). At the second rate, 30 and nine entries reach the respective thresholds and the maximum *N*_*e,co*_ is 473,459. The rescaling leaves log–log slopes unchanged. Neither rate is independently calibrated here.

**Table S16:**
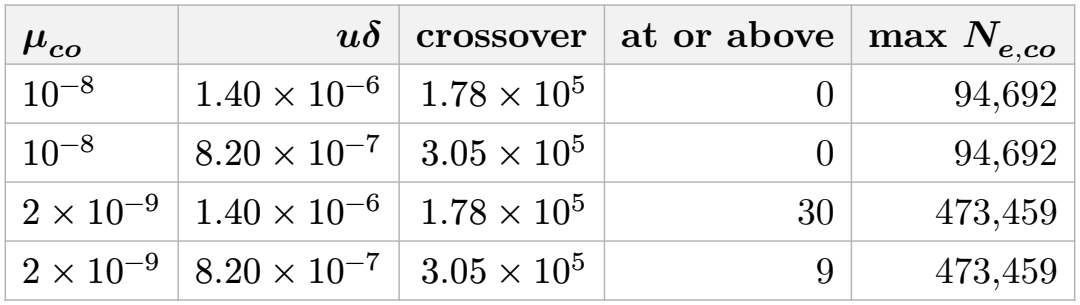
How many entries reach the predicted transition in W/S heterozygosity? We recompute the largest inferred effective size, *π*_*co*_/(4µ_*co*_), at each assumed mutation rate. `analysis/edge_sensitivity.py`; `results/vgp500/v1/swdef_audit/edge_sensitivity/crossover_sensitivity.tsv`.

### Appendix D Extended methods

#### Alignment source and direction accounting

The producer inventory (`docs/upstream-alignment-record/pairs.tsv`) lists 528 pairs for 516 main assemblies. Of these assemblies, 506 had one alternate, eight had two and two had three. The upstream selection required a shared binomial, an alternate pseudohaplotype or haplotype marker and no conflicting ToLIDs. The alignments used FastGA revision `5671357`. The `cg:Z:` tag records the CIGAR. The original and repeat SweepGA outputs contain `ch:Z:` and `st:Z:` tags, so we distinguish the runs by their processing records.

To check whether pair assignment affects the estimates, we restricted the fits to taxa with one assembly pair and matching ToLIDs in both assembly names. Of 275 census entries, 251 remain, including *Spea* and *Electrona*. The fitted asymptote remains 0.01497. Median and 99th-percentile log–log slopes of core heterozygosity on census size are 0.117 and 0.003 for *N*_*c*_ ≥ 10^4^ (*n* = 233) and 0.104 and 0.095 for *N*_*c*_ ≥ 10^7^ (*n* = 100). In the restricted haplotype-labelled sample, 105 of 117 entries show positive reinforcement (all callable sites under the human mixture, median 0.00878 weighted GC bases per focal site, `analysis/check_pairing_sensitivity.py`).

**Table S17:**
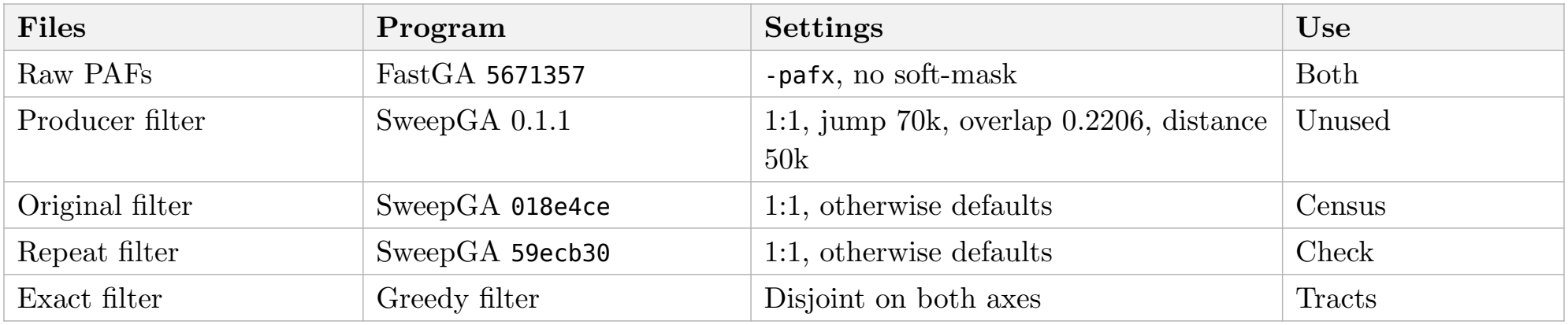
The census and tract analyses start from the same raw alignments. The producer used a separate SweepGA 0.1.1 build with explicit scaffolding thresholds. Its exact commit was not recorded. In the census analysis the original filtering run and its repeat with SweepGA 0.2.0 (`59ecb30`) produced identical record counts and content hashes for all 1,053 directions after sorting and normalising chain identifiers (`sweepga_v020_reproduction.tsv`). The exact filter (`enforce_exact_paf_multiplicity`) ranks records by alignment identity times the natural logarithm of one plus block length. See `docs/alignment-provenance.md` for run details.

| **Files** | **Program** | **Settings** | **Use** |
|---|---|---|---|
| Raw PAFs | FastGA 5671357 | -pafx, no soft-mask | Both |
| Producer filter | SweepGA 0.1.1 | 1:1, jump 70k, overlap 0.2206, distance 50k | Unused |
| Original filter | SweepGA 018e4ce | 1:1, otherwise defaults | Census |
| Repeat filter | SweepGA 59ecb30 | 1:1, otherwise defaults | Check |
| Exact filter | Greedy filter | Disjoint on both axes | Tracts |

**Table S18:** The tract and census rows describe parallel analyses of the same 1,053 input directions.

| **Stage** | **Pairs** | **Directions** | **Note** |
|---|---|---|---|
| Producer inventory | 528 | 1,056 | Both directions for every pair |
| Study input | 527 | 1,053 | One pair and one direction absent |
| Tract analysis | 527 | 1,050 | Three unreadable files |
| Census windows | 523 | 1,045 | Four pairs lack windows |

The producer’s `all_raw` collection lists both directions for *Pristiophorus japonicus* and both for *Pan paniscus*. Our `raw` inventory lacks both directions for the former and one for the latter.

Synchronisation or job failures could account for the omissions. We cannot reconcile an earlier count of 1,058 synchronised files with the study manifest.

For the tract analysis, a checksum error in one *Camelus dromedarius* file and truncated gzip streams for *Saccopteryx leptura* and *Patagioenas fasciata* prevented reading one direction each. Separately, the legacy census lacked both window files for each of four birds (Table S19). The logs give no reason for these omissions.

#### Sample accounting

Counts here refer to the labels used at analysis time. The producer inventory subsequently identified the sole `?` label in `pi_per_pair_qc.tsv` as *Callospermophilus lateralis* (`GCA_048772815.1` and `GCA_048772825.1`). We retain the original group assignments in statistical summaries. The primary analysis includes 463 rows (457 named vertebrates, five named non-vertebrates and the unclassified entry). We set aside the remaining 52 labels (46 vertebrates and six non-vertebrates). The original compartment table covers 511 labels (499 named vertebrates, 11 named non-vertebrates and one initially unclassified entry). The primary figure table includes 458 named species (453 vertebrates and five non-vertebrates). We use full labels, keeping named subspecies and the two wolf assemblies separate.

**Table S19:** Counts of assembly pairs, species labels and core measurements. The original compartment table lacks four species with census estimates, *Anas acuta, Larus fuscus, Larus michahellis* and *Phalacrocorax carbo*. The analysis with new alignment masks recovers all four. We retain the original taxon assignments and the original table for the main comparison.

| **quantity** | **count** |
|---|---|
| assembly pairs | 527 |
| pair-derived labels | 515 |
| named vertebrate labels | 503 |
| named non-vertebrate labels | 11 |
| originally unclassified labels | 1 |
| primary-table rows | 463 |
| named labels outside the primary table | 52 |
| primary named vertebrate rows | 457 |
| primary named non-vertebrate rows | 5 |
| primary rows with a census estimate | 279 |
| legacy compartment estimates | 511 |
| primary rows with legacy compartments | 458 |
| census-bearing core observations | 275 |
| screened census-bearing core observations | 192 |

#### Fits to Buffalo’s compilation

We used Buffalo’s (2021) dataset of 172 metazoan taxa. Census sizes come from body mass and range, and diversity from Leffler et al. (2012), Corbett-Detig et al. (2015) and Romiguier et al. (2014). We compared a log–log power law, a saturating two-segment model and a Michaelis–Menten curve by AIC. We retained the original class-fixed slopes and bootstrap intervals. For the map-length comparison we first removed the association with census size (analysis/extend_buffalo.py).

#### Power-law *N*_*e*_–*N*_*c*_ scaling fit

To allow effective size to vary nonlinearly with abundance, we substitute 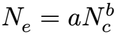 into the curve for W/S heterozygosity.

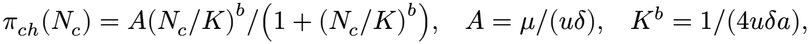

with *µ* = 10^−8^. For each *K* and *b* we found the smallest *A* that keeps the curve at or above every observation. We then minimised the mean gap on the log scale. The free fit gives *b* = 2.276, *A* = 0.01269 (*uδ* = 7.9 × 10^−7^), *K* = 1.08 × 10^3^ and *a* = 0.0393. This implies effective sizes of 1.8 × 10^12^ at one million individuals and 8.0 × 10^25^ at *N*_*c*_ = 10^12^.

Fixing *b* = 1 requires *N*_*e*_ = 2{, }479*N*_*c*_. Using the fixed sensitivity value *b* = 0.087 from the regression of diversity-derived *N*_*e*_ on *N*_*c*_ drives *K* to its lower boundary. The curve then becomes nearly flat and the data cannot determine the normalisation. A few observations at small census sizes impose the tightest constraints. The script and parameter table are analysis/central_gbgc_scaling_fit.py, central_gbgc_scaling_fit.tsv.

#### Measuring pairwise GC asymmetry

We estimate effective size from the number of A/T and C/G differences per aligned site, *N*_*e*_ = *π*_gc_/(4µ_gc_). Here *π*_gc_ denotes GC-conserving diversity, written *π*_*co*_ in the main text. The assumed rate µ_gc_ = 10^−8^ cancels from the log-scale slopes. We also tried fitting PSMC to this class of differences in 5 Mb windows. Over half the fits failed to converge and estimates within one species spanned four orders of magnitude. The sparse data appear insufficient to resolve variation among windows, so we use the simpler estimate.

We measure the excess of G or C in each query relative to one extant relative, excluding CpGs. The comparison cannot assign changes to a terminal branch. We therefore use one row per pair in a phylogenetic regression on the VGP Phase 1 tree. The predictor is 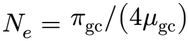. A second fit retains both orientations of each pair and clusters errors by pair. The mean Δ log_10_ *N*_*e*_ is 0.000 for reciprocal rows and +0.046 for non-reciprocal rows.

For exploratory group fits of the same relationship, we pool ray-finned, cartilaginous and jawless fishes, group Reptilia, Squamata and Testudines together and retain mammals, birds and amphibians separately. The inputs are results/vgp500/v1/ne_gccons_swdef.tsv, [results/vgp500/v1/divergence_v2.tsv](https://github.com/livingcodeslab/lewontin-paradox/blob/main/results/vgp500/v1/ne_gccons_swdef.tsv) analysis scripts: analysis/pairwise_asym_pgls.R, analysis/fig04_remaining.R.

#### Yeast and dipteran comparisons

For each of 21 triploid yeast isolates, we extracted the phased sequences and aligned all three pairs. We applied the same procedure to an *Anopheles coluzzii* primary and alternate assembly pair from ENA/NCBI. We compiled published dipteran diversity, mutation rates, conversion rates and transmission bias with citations for individual values. The tables are in results/vgp500/v1.

#### Current-PAF compartment masks

The census analysis used windows from `pairs_swdef` (`two_compartment_1mb.tsv`). Those windows do not cover every contig in the exact one-to-one alignments used for tract spacing. We therefore recomputed 1 Mb windows for the latter (`analysis/run_tract_windows.sh`) and classified them with the same rule (`analysis/core_mask.py`). Both the focal site and its neighbours must pass the resulting mask.

On the original windows the classifier reproduces all 14 compartment metrics for 511 species to within 1.3 × 10^−13^ relative error (`results/vgp500/v1/swdef_audit/core_mask_validation.txt`). Across the 510 species shared by the census and tract alignment sets, rank correlations are 0.90 for core fraction, 0.91 for the fraction labelled `junk` and 0.96 for core heterozygosity. Median absolute differences are 0.023, 0.009 and 0.00031, respectively (`core_mask_current_vs_legacy.tsv`).

The two directions can cover different sequence, so we calculate each mask separately. The median absolute difference between directions in the probability of reaching a W/S neighbour is 0.005 for all sites and 0.013 for the core. The largest core difference is 0.69. We pool directions by core-site counts and repeat the current-versus-legacy comparison for all sites and the screened census subset. One of 515 entries has no classifiable core windows under these masks, leaving 514 for the core tract analysis.

#### Mixed-estimator and whole-alignment regression sensitivity

Across the 275 census taxa, the legacy mixed survey estimator gives a phylogenetic log–log slope of total heterozygosity on census size of +0.09735; the 192 screened core taxa give +0.130. The legacy fit uses `results/vgp500/v1/dataset/analysis_dataset_swdef_legacy.tsv` and `analysis/run_pgls_vgptree_swdef.R`.

In the screened sample the whole-alignment slopes are +0.158 for GC-changing and +0.136 for GC-conserving diversity. At high census sizes (*N*_*c*_ > 10^7^) they are +0.154 and +0.102. We averaged the two alignment directions for each species from `results/vgp500/v1/variant_classes_swdef/all_swdef.tsv` (`analysis/ws_stratified_ceiling.R`, results in `results/vgp500/v1/pgls/ws_stratified_whole_genome.txt`). The main-text component fits use aligned core sites in 192 screened taxa and give slopes of +0.131 and +0.125, respectively (`results/vgp500/v1/pgls/ws_stratified_core_results.tsv`).

#### Formalisation

The Lean 4 library has 31 modules and a root file. It depends on Mathlib and is available at `lean/src/LewontinParadox`.

##### Expected heterozygosity

The probabilistic input for the neutral reference is the Kingman mean *E*[*T*_MRCA_] = 2*N*_*e*_. In `StationaryMean.lean` the stated conditional mean update on a finite state space and stationarity of the mean imply *E*[2*f*(1 − *f*)] ≤ µ_*S→W*_ /(*uδ*), with *f* the W frequency. A single generation may exceed this bound. `AsymmetricMutation.heterozygosity_le_ceiling` gives the W/S bound with the GC-to-AT mutation rate in the numerator. The relation *s*_eff_ = 2*u ⋅ δ* between genic coefficient and transmission excess is checked in `genicCoeff_eq_double_drive`.

##### Model inputs

In `MutationSelectionDrift.lean`, `wsDiversityStrong`, `equilibriumAT` and `s_eff` are definitions. The transition between the neutral reference and the bound follows algebraically from them. This calculation leaves the finite-population drift trajectory unspecified. Related modules check the algebra of unbiased conversion, the dependence of scaled bias on *N*_*e*_, composition equilibrium, saturation, repeat and single-copy diversity, mixtures of sequence classes and feedback between recombination and homology.

##### Mismatch resolution

In `PhaseReversal.lean` the two mismatch phases have the same stipulated resolution probability under independent mismatch repair. For *k*_*W*_ and *k*_*S*_ mismatches in those phases the expected gain is

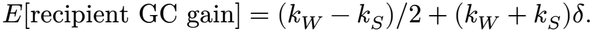

Equal counts cancel the first term. An opposite-phase pair then gives 2*δ*, and *k* such pairs give 2*k ⋅ δ*.

##### Tract choice

`TractKernel.lean` derives the tract reach probability `K(d) = E[(L` − `d)_+]/E[L]` for tract length *L* and distance *d*. Under a specified rule favouring the GC-richer sequence, `TractChoice.lean` gives the conditional predictions in Figure 2C and compares them with independent mismatch resolution. Demonstrating that meiotic repair follows this rule would require evidence of preferential transmission. The calculation does not derive a D-loop lifetime from sequence.

##### Linked alleles

In the two-locus model the expected shift in passenger frequency is proportional to signed linkage disequilibrium (`TwoLocus.lean`, `TractTransmission.lean`, `WrightFisherMoments.lean` and `RandomPhase.lean`). Randomising phase at fixed allele counts adds an extra one-generation loss of expected heterozygosity proportional to the inverse number of gene copies. Recombination multiplies the disequilibrium by `1` − `r` per generation (`LinkedDynamics.lean`). `LineageConcentration.lean` bounds co-ancestry `Q_t` by a geometric series with ratio `R = (1` − 1/M)B^2^ for `M` gene copies and bounded gamete-mass ratio `B`. Whether repeated conversion can limit total heterozygosity in natural populations depends on the persistence of these associations and their effect on genealogies.

##### Reproducibility

`lean-toolchain` and `lake-manifest.json` fix the Lean release and Mathlib commit. `TwoLocusCoalescence.lean` proves the two-locus coalescence-time bound from the one-step bounds; `ParentalBounds.lean` proves the structural inequalities for the pair blocks, and `PassengerCM.lean` proves the resulting bound on 1/*M* + *C*_*M*_ . `analysis/passenger/verify_bounds.py` remains a numerical regression check. The reduction from the full haplotype chain to the reversed pair process is set out above rather than formalised end to end. Continuous integration runs the build on each push and rejects `sorry`, `admit` and `axiom` declarations. To reproduce the check locally, run `cd lean && ./ci.sh`

#### Tract-length sensitivity of linear exposure

**Figure S28:**
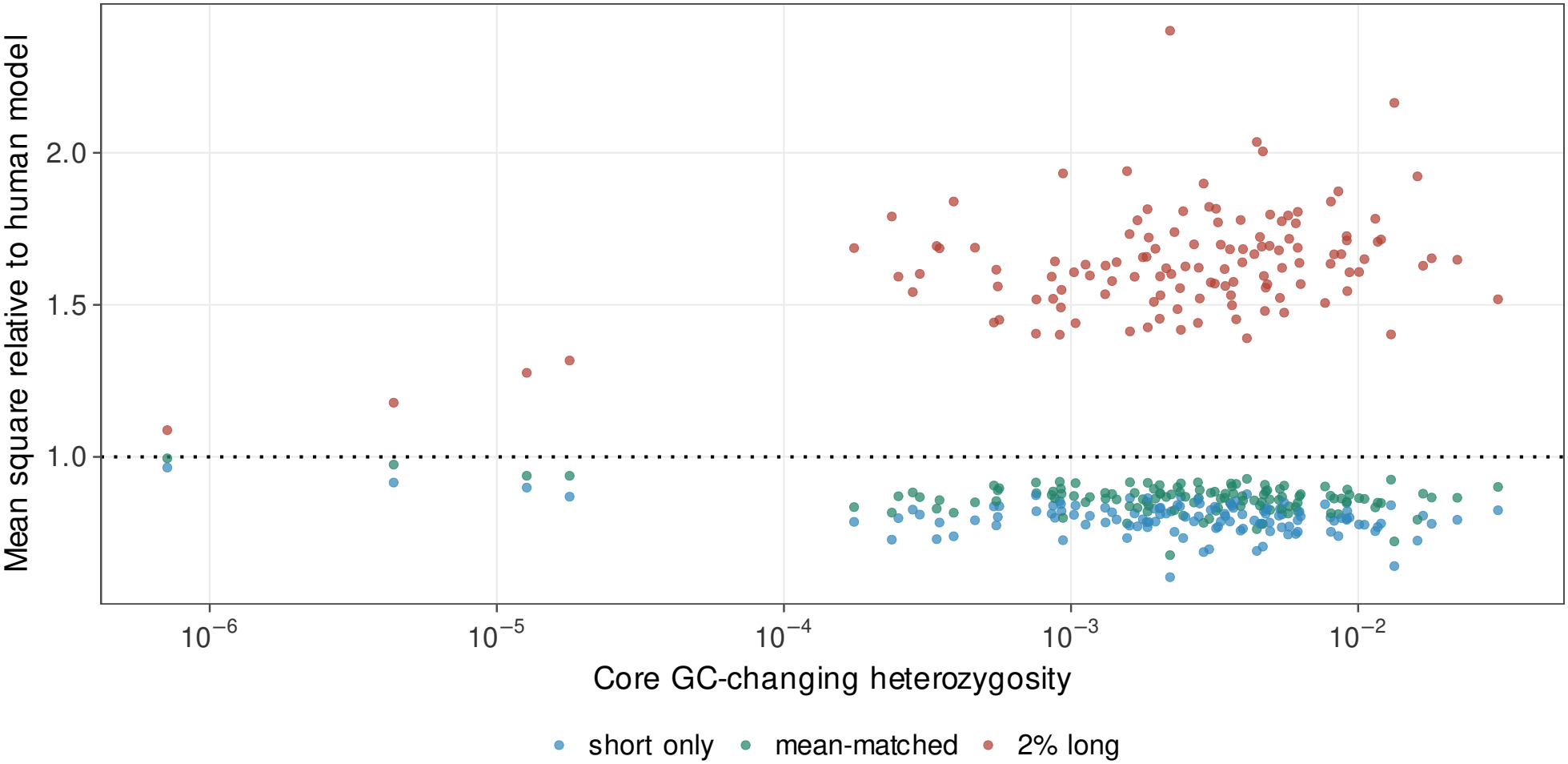
Sensitivity of the mean squared linear response to tract length. For each haplotype-labelled entry we sum squared responses over all callable variants, divide by their count, then normalise by that entry’s human-mixture estimate. The dotted line marks agreement with the human-mixture estimate. This statistic combines nucleotide classes and differs from the W/S reinforcement contrast in Figure 5D. `analysis/fig05_exposure.R`.

### Appendix E Regression tables

**Table S20:** Regressions through the origin on the VGP Phase 1 tree for screened taxa. We regressed independent contrasts in log core heterozygosity on contrasts in log census size or log body mass. Rows labelled ray-finned fishes exclude elasmobranchs, chimaeras and jawless fishes. `analysis/pgls_census_core.R`.

| **group** | **n** | **log–log slope** | **p** |
|---|---|---|---|
| screened vertebrates (log *N<sub>c</sub>*) | 192 | +0.130 | 2.5 × 10<sup>−5</sup> |
| screened vertebrates (log mass) | 329 | −0.138 | 3.3 × 10<sup>−4</sup> |
| birds (log *N<sub>c</sub>*) | 65 | +0.172 | 4.2 × 10<sup>−7</sup> |
| birds (log mass) | 68 | −0.437 | 1.2 × 10<sup>−10</sup> |
| mammals (log *N<sub>c</sub>*) | 74 | +0.177 | 0.0097 |
| mammals (log mass) | 86 | −0.198 | 0.067 |
| ray-finned fishes (log *N<sub>c</sub>*) | 31 | +0.0829 | 0.0033 |
| ray-finned fishes (log mass) | 121 | −0.0393 | 0.18 |

**Table S21:** For each measure of diversity, the columns give slopes at different percentiles of that measure among taxa of comparable census size. We fitted each log–log slope and intercept separately using the 256 taxa with *N*_*c*_ ≥ 10^4^. See “Diversity at GC-changing and GC-conserving sites” for sensitivity analyses.

| **component** | **50th** | **90th** | **95th** | **99th** |
|---|---|---|---|---|
| total | 0.117 | 0.054 | 0.039 | 0.003 |
| GC-changing | 0.114 | 0.066 | 0.046 | 0.003 |
| GC-conserving | 0.150 | 0.090 | 0.057 | 0.018 |

### Appendix F—AI systems used

These counts cover the local Lewontin pi session directory and the two Lewontin session directories copied from erik@puppost, spanning 2026-07-03 to 2026-12-17. They include production, review, editorial and exploratory sessions and their subagents; the `puppost` directories also contain earlier sessions from the `lewontin_paradox` repository. The snapshot at `2026-12-17T04:22:56Z` reads explicit provider `usage` metadata from canonical session files; transcript mirrors are deduplicated by `responseId`. A main-session user prompt is an operator message in a coordinating session, while a subagent task prompt is an assignment sent by a coordinating agent to a child session. Tool calls are counted from assistant `toolCall` records. Web-interface use that did not run through pi is outside this tally and is described in the AI-use declaration.

**Table S22:** Trace totals for the local and `puppost` Lewontin pi sessions at the 2026-12-17 snapshot. Reasoning is reported as logged and is not added to total tokens. `analysis/tally_agent_tokens.py`.

| **measure** | **count** |
|---|---|
| main-session user prompts | 648 |
| subagent task prompts | 230 |
| total user-role messages | 878 |
| assistant responses with positive usage | 13,553 |
| tool calls | 15,330 |
| total tokens | 4,236,069,693 |
| input tokens | 44,804,180 |
| output tokens | 14,519,018 |
| cache-read tokens | 4,139,948,927 |
| cache-write tokens | 36,797,568 |
| reasoning tokens (logged separately) | 8,340,759 |

Tool calls were dominated by `bash` (9,229), `read` (1,687), `grep` (812), `web_search` (684), `fetch_content` (623), `edit` (594), `get_search_content` (494), `write` (346), `agent_comms` (229), and `process` (216); all other tools accounted for 416 calls. Recorded provider cost was $70.34, though most providers did not report cost in session metadata.

**Table S23:** Token usage by exact provider and model identifier at the 2026-12-17 snapshot. Sessions may switch models, so session counts are not additive across rows. Shares are of 4,236,069,693 total tokens. `analysis/tally_agent_tokens.py`.

| **provider** | **model** | **calls** | **sessions** | **tool calls** | **total tokens** | **share** |
|---|---|---|---|---|---|---|
| lunaroute | deepseek-4.1-flash-1214 | 3,311 | 29 | 3,518 | 1,474,637,289 | 34.81% |
| lunaroute | ergo | 2,895 | 17 | 3,129 | 1,278,895,537 | 30.19% |
| lunaroute | deepseek-4.1-flash | 3,600 | 74 | 4,477 | 802,924,053 | 18.95% |
| lunaroute | glm-5.3 | 2,429 | 25 | 2,417 | 530,290,907 | 12.52% |
| openrouter | z-ai/glm-5.2 | 249 | 1 | 244 | 73,131,563 | 1.73% |
| openai-codex | gpt-6.3-astra | 336 | 13 | 582 | 32,402,314 | 0.76% |
| openai-codex | gpt-6.2-sol | 173 | 9 | 339 | 11,773,353 | 0.28% |
| lunaroute | glm-5.2-nvfp4 | 111 | 1 | 103 | 7,559,254 | 0.18% |
| lunaroute | glm-5.3-flash | 83 | 2 | 86 | 5,180,982 | 0.12% |
| lunaroute | muse-spark-open | 20 | 3 | 20 | 4,003,736 | 0.09% |
| openai-codex | gpt-6.2-astra | 82 | 2 | 145 | 3,896,444 | 0.09% |
| openrouter | qwen/qwen3.6-35b-a3b | 60 | 1 | 72 | 3,721,073 | 0.09% |
| lunaroute | inkling-2-small | 119 | 32 | 102 | 3,062,546 | 0.07% |
| openrouter | nvidia/nemotron-3-ultra-550b-a55b:free | 35 | 1 | 44 | 2,795,808 | 0.07% |
| lunaroute | glm-5.3-vision | 30 | 6 | 33 | 907,362 | 0.02% |
| openai-codex | gpt-5.6-sol | 18 | 2 | 18 | 664,872 | 0.02% |
| lunaroute | deepseek-4.1-flash-1214-background | 2 | 1 | 1 | 222,600 | 0.01% |

## References

Achaz G, Schertzer E. 2023. Weak genetic draft and Lewontin’s paradox. bioRxiv. 2023.07.19.549703

Ahuja JS et al. 2021. Repeated strand invasion and extensive branch migration are hallmarks of meiotic recombination. Mol Cell. 81:4258

Borgogno MV et al. 2016. Tolerance of DNA mismatches in Dmc1 recombinase-mediated DNA strand exchange. J Biol Chem. 291:4928–4938

Browning SR, Browning BL. 2025. Estimating gene conversion rates from population data using multi-individual identity by descent. Am J Hum Genet. [published online ahead of print]

Buffalo V. 2021. Quantifying the relationship between genetic diversity and population size suggests natural selection cannot explain Lewontin’s Paradox. eLife. 10:e67509

Callaghan CT, Nakagawa S, Cornwell WK. 2021. Global abundance estimates for 9,700 bird species. PNAS. 118:e2023170118

Charlesworth B, Jensen JD. 2022. How can we resolve Lewontin’s Paradox. Genome Biol Evol. 14:evac096

Clessin A, Joseph J, Lartillot N. 2025. Evolution of GC-biased gene conversion by natural selection. Genetics. 230:iyaf111

Corbett-Detig R et al. 2015. Natural selection constrains neutral diversity across a wide range of species. PLOS Biol. 13:e1002112

Elferink MG, van As P, Veenendaal T, Crooijmans RP, Groenen MAM. 2010. Regional differences in recombination hotspots between two chicken populations. BMC Genet. 11:11

Gergelits V, Parvanov E, Simecek P, Forejt J. 2021. Chromosome-wide characterization of meiotic noncrossovers (gene conversions) in mouse hybrids. Genetics. 217:iyaa013

Greenspoon L, Krieger E, Sender R et al. 2023. The global biomass of wild mammals. PNAS. 120:e2204892120

Gupta RC et al. 1998. Polarity of DNA strand exchange promoted by recombination proteins of the RecA family. PNAS. 95:9843–9848

Gupta RC, Folta-Stogniew E, Radding CM. 1999. Human Rad51 protein can form homologous joints in the absence of net strand exchange. J Biol Chem. 274:1248–1256

Gupta RC, Golub E, Bi B, Radding CM. 2001. The synaptic activity of HsDmc1, a human recombination protein specific to meiosis. PNAS. 98:8433–8439

Halldorsson BV et al. 2016. The rate of meiotic gene conversion varies by sex and age. Nat Genet. 48:1377–1384

Karymov MA, Bogdanov A, Lyubchenko YL. 2008. Single molecule fluorescence analysis of branch migration of Holliday junctions: effect of DNA sequence. Biophys J. 95:1239–1247

Kivikoski M, Rastas P, Löytynoja A, Merilä J. 2022. Predicting recombination frequency from map distance. Heredity. 130:114–121

Lee JY et al. 2015. Base triplet stepping by the Rad51/RecA family of recombinases during strand exchange. Science. 349:977–981

Lee JY et al. 2017. Sequence imperfections and base triplet recognition by the Rad51/RecA family of recombinases. J Biol Chem. 292:11125–11135

Leffler EM et al. 2012. Revisiting an old riddle: what determines intraspecific variation. PLOS Biology. 10:e1001388

Lesecque Y, Mouchiroud D, Duret L. 2013. GC-biased gene conversion in yeast is specifically associated with crossovers: molecular mechanisms and evolutionary significance. Mol Biol Evol. 30:1409–1419

Lewontin RC. 1974. The Genetic Basis of Evolutionary Change. Columbia Univ. Press.

Li R et al. 2019. A high-resolution map of non-crossover events reveals impacts of genetic diversity on mammalian meiotic recombination. Nat Commun. 10:3900

Luo S-C et al. 2021. Identification of fidelity-governing factors in human recombinases DMC1 and RAD51 from cryo-EM structures. Nat Commun. 12:115

Masaki N, Browning SR. 2025. Modeling the length distribution of gene conversion tracts in humans from the UK Biobank sequence data. PLOS Genetics. 21:e1011951

McTavish EJ et al. 2025. A complete and dynamic tree of birds. PNAS. 122:e2409658122

Narasimhan VM et al. 2017. Estimating the human mutation rate from autozygous segments reveals population differences in human mutational processes. Nat Commun. 8:303

NatureServe. NatureServe Explorer: Spea bombifrons, ELEMENT_GLOBAL.2.100558. [accessed 2026 Dec 13]. https://explorer.natureserve.org/

Pálsson G et al. 2025. Complete human recombination maps. Nature. 639:700–707. 10.1038/s41586-024-08450-5

Peichel CL, Sullivan ST, Liachko I, White MA. 2017. Improvement of the threespine stickleback genome using a Hi-C-based proximity-guided assembly. J Hered. 108:693–700

Porsborg PS et al. 2025. Long-read sequencing of primate testis and human sperm allows identification of recombination events in individuals. Nat Commun. 16:10337

Qi Z et al. 2015. DNA sequence alignment by microhomology sampling during homologous recombination. Cell. 160:856–869

Rabosky DL et al. 2018. An inverse clade-age–richness effect suffices to slow the diversification of ray-finned fishes. Nat Ecol Evol. 2:1312

Rhie A et al. 2021. Towards complete and error-free genome assemblies of all vertebrate species. Nature. 592:737–746

Ricard D, Minto C, Jensen OP, Baum JK. 2023. RAM Legacy Stock Assessment Database v4.63. Zenodo. 10357891

Romiguier J et al. 2014. Comparative population genomics in animals uncovers the determinants of genetic diversity. Nature. 515:261–263

Schweiger R et al. 2026. Long-read sequencing reveals pre-meiotic gene conversion in sperm. Nature. 657:981–987

Seol Y, Harami GM, Kovács M, Neuman KC. 2019. Homology sensing via non-linear amplification of sequence-dependent pausing by RecQ helicase. eLife. 8:e45909

Singhal S, Leffler EM et al. 2015. Stable recombination hotspots in birds. Science. 350:928–932

Upham NS, Esselstyn JA, Jetz W. 2019. Inferring the mammal tree: species-level sets of phylogenies for questions in ecology, evolution, and conservation. PLOS Biology. 17:e3000494

VGP. 2025. vgp-trees: trees related to VGP (ROADIES v1.1.16b). https://github.com/VGP/vgp-trees

Williams AL et al. 2015. Non-crossover gene conversions show strong GC bias and unexpected clustering in humans. eLife. 4:e04637

Wiuf C, Hein J. 2000. The coalescent with gene conversion. Genetics. 155:451–462

Xu J et al. 2021. Mechanisms of distinctive mismatch tolerance between Rad51 and Dmc1 in homologous recombination. Nucleic Acids Res. 49:13135–13149

Yang ZJ et al. 2026. Dynamics of daily vertical migration in mesopelagic fish communities across the Southern Ocean. Proc R Soc B. 293:20252264

